# Protein Complex Jigsaw: exact counting and evidence-based weighting of protein complex assembly pathways

**DOI:** 10.64898/2026.12.14.773791

**Authors:** Pietro Liò

## Abstract

**Motivation:** Protein complexes can assemble by alternative pathways, and the evidence about the order conflicts.

**Results:** Protein Complex Jigsaw (PCJ) separates what the evidence allows from what a weighting makes likely. From a table of interfaces, dependencies and competitions, one command counts the allowed pathways exactly, without listing them, and gives each intermediate’s probability under the chosen weights. It identifies constraints that block a proposed intermediate, the interfaces every allowed pathway requires, and the smallest number of pathways that together explain the observed intermediates. We prove that interface scores read at each step leave all assembly trees equally likely without a loop. Exact answers test two new

**GFlowNets:** PCJ-GFN, which mirrors the recursion, and PCJ-WLGFN, which reads fixed Weisfeiler–Lehman features with no learned encoder. Both approximate the exact split probabilities of a 16-chain complex (mean total variation below 0.04). The tests cover real and synthetic complexes against exact answers, and a designed complex is read like an observed one, placing PCJ in a design pipeline. PCJ traces each conclusion to its evidence, recomputes it when a piece is removed, and reports how far it rests on predicted interfaces. It tests descriptors beyond size as hypotheses about assembly order.

**Availability and implementation:** Software, models, examples and tests are at https://github.com/219plgit/protein-complex-jigsaw/tree/v6.0 (MIT licence).

**Supplementary information:** Supplementary data are available online.

## 1. Introduction

Most protein complexes do not form in a single step. Their subunits bind in a preferred order and pass through intermediate subcomplexes, and this order is under evolutionary selection (Levy et al., 2008; Marsh et al., 2013; Brown and McMurray, 2025). Subunits left unpartnered in the wrong order can aggregate or be degraded. We call each complete sequence of binding events an *assembly pathway*. A complex can usually be reached by several.

No single experiment shows an assembly pathway. Crystal and cryo-EM structures and predicted models such as AlphaFold 3 show which subunits touch (Krissinel and Henrick, 2007; Abramson et al., 2024). Cross-linking mass spectrometry, pull-down and two-hybrid assays report pairwise interactions. Native mass spectrometry and cryo-EM capture the compositions of intermediates (Politis et al., 2015; Hesselbarth and Schmidt, 2023; Mark et al., 2026). Mutations, co-translational assembly and timing indicate which subunit must come first. These sources differ in kind and reliability and are often not independent. Predicted interfaces are of uneven reliability. In the latest CAPRI assessment AlphaFold improved on expert predictors for many targets, yet it failed on antibody and nanobody interfaces, and recognising the correct model among many remained the limiting step (Lensink et al., 2026). The sources can also disagree. A structure can be re-interpreted, and a subcomplex seen when a complex is broken apart in solution need not be an assembly intermediate.

Two different questions follow. Which assembly pathways does the evidence allow? Among those pathways, how likely is each? Computational methods predict or search an assembly order (Peterson et al., 2018; Shor and Schneidman-Duhovny, 2024; Bryant et al., 2022; Aderinwale et al., 2022; Gao et al., 2024), score alternative assembly trees (Yeh et al., 2024), predict docking configurations (Yan et al., 2020), integrate data into structures (Ward et al., 2013) or simulate assembly kinetics (Saiz and Vilar, 2006). Combinatorial work counts assembly trees and capsid paths (Bóna et al., 2011; Vince and Bóna, 2012; Bóna and Sitharam, 2008; Moisant et al., 2010). What PCJ adds is the distinction between evidence that excludes a pathway and a score that only makes it less likely (Supplementary Section S13, Table S19).

Protein Complex Jigsaw (PCJ) answers the two questions separately and in order, as a jigsaw is solved: first decide which pieces can join, then consider in which order they are likely to be joined (Fig. 1; terms in Supplementary Section S1). It proceeds in five steps, numbered as in Fig. 1. A sixth shows the model as a visual aid.

**Figure 1.**
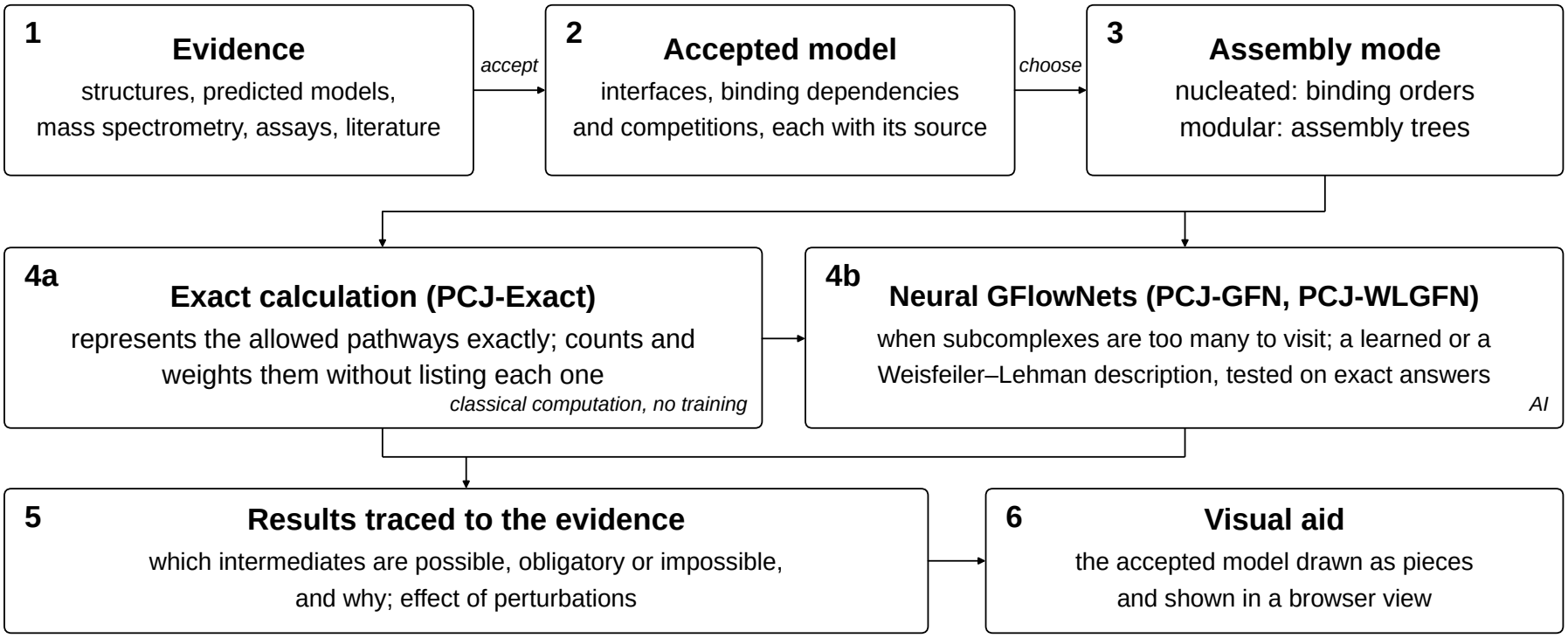
Overview of Protein Complex Jigsaw. (1) Evidence is (2) accepted, item by item, into a model of interfaces, binding dependencies and competitions, each with its source. (3) The user chooses an assembly mode, in which a pathway is a binding order (nucleated) or an assembly tree (modular). (4a) The exact calculation, PCJ-Exact, computes the number of allowed pathways, their probabilities and the probability of passing through each intermediate, by dynamic programming over partial complexes, without listing each pathway. (4b) The neural GFlowNets mirror the exact recursion, for larger, densely connected complexes: PCJ-GFN with a small graph network, PCJ-WLGFN with a fixed Weisfeiler–Lehman description. Both are tested on exact answers and use interfaces only. (5) Results are traced to the evidence. (6) The same model is drawn as pieces in a browser view. Figure 2 follows steps 2, 3, 4a, 5 and 6 on one example. Alt text: Flow diagram of six numbered boxes: evidence, accepted model, assembly mode, exact calculation and neural GFlowNets, results traced to evidence, visual aid.

### Steps 1 and 2: accept the evidence

Each piece of evidence is kept with its type and source. An explicit decision, which we call *acceptance*, turns it into one of three interactions between subunits or other binding partners, such as a drug. An *interface*: two subunits can bind each other, as Prt1 and Tif34 do in the yeast translation initiation factor eIF3. A *binding dependency* : one subunit must be bound before another can bind. A *competition*, or mutually exclusive binding, as rapamycin-bound FKBP12 and a substrate on mTOR. Subcomplexes observed in experiments are not entered as interactions. They are kept aside as questions put to the model.

Three steps then follow in turn. *Step 3: choose how the complex grows*. This is the *assembly mode*. In *nucleated* assembly one subunit or precursor is present throughout, such as a scaffold or the 13S precursor of the proteasome core particle. It recruits the others one at a time, so a pathway is a *binding order*. In *modular* assembly subcomplexes can form separately and then join, as when two dimers dock into a tetramer, so a pathway is an *assembly tree. Step 4: work out the allowed pathways*. PCJ determines exactly which pathways the accepted interactions allow under the chosen mode, and how many, without listing each one. *Step 5: weight and explain*. Probabilities are then distributed over the allowed pathways, without adding or removing any. The *support* of a subcomplex is the probability that a pathway passes through it. If no allowed pathway passes through a subcomplex, PCJ identifies the constraint that excludes it. A weighting rule can also assign zero probability to an otherwise allowed intermediate. PCJ reports which piece of evidence each conclusion rests on, what changes when one piece is removed or corrected, and how far a conclusion depends on interfaces that are only predicted. The analyses validate the method on known biology and make four points. The assembly mode alone can decide whether an observed intermediate is possible. Correcting one piece of evidence changes the set of allowed pathways. Scores change how likely pathways are but never which are allowed, and for some complexes cannot rank them at all; we prove exactly when (Supplementary Section S14, Propositions S1–S7). Several observed intermediates may require more than one pathway. A sensitivity analysis separates experimental from computational evidence and shows how far a conclusion holds when either is uncertain. Twenty-one measures of an interface are tested and ranked (Supplementary Tables S11 and S12). The exact answers also allow a systematic comparison of graph-network GFlowNets, among them one that mirrors the exact recursion (PCJ-GFN). The samplers read the interface network alone; dependencies and competitions enter the exact calculation.

Computationally, PCJ is a generative flow network (GFlowNet) solved exactly (Bengio et al., 2021, 2023). A GFlowNet builds a composite object step by step with probability proportional to a weight. Here the object is an assembly pathway, each step is a binding event, and the available steps are fixed by the accepted evidence, not learned. Exact solutions are the reference against which learned GFlowNets are checked (Deleu et al., 2022; Atanackovic and Bengio, 2025; Silva et al., 2025). With equal weights the calculation is classical uniform generation by recursion (Nijenhuis and Wilf, 1978; Duchon et al., 2004). PhyloGFN learns a flow over trees built by joining subtrees (Zhou et al., 2024). PCJ orders the inference: the exact calculation checks every learned sampler, and the samplers reach beyond where it stops.

## 2. Methods

### 2.1. The accepted model

The input to PCJ is an accepted model *M* = (*V, C, P, X, η*): the subunits *V* , the interfaces *C*, the binding dependencies *P* , the competing pairs *X* and the source *η* of each interaction. An interface implies no order. A binding dependency *p ≺ q* states that *p* must be present before *q* is incorporated. Competing subunits cannot occupy their shared site at the same time. The complex with one competitor bound and the complex with the other are analysed separately. Observed subcomplexes are not part of the model. PCJ asks whether the model can produce them. It does not require the model to do so.

Evidence enters *M* only by an explicit decision, recorded with its source. To inform that decision, PCJ summarises each claim across sources: whether they agree, for example on which subunit must bind first, and how many independent lines of evidence support it. Observations that depend on each other, such as several analyses of one dataset, count as one (Hill, 1973; Jost, 2006). These summaries never change *C, P* or *X* by themselves. Interfaces are extracted from structures at a heavy-atom distance of at most 5 Å with at least three interface residues per chain pair. At this threshold the extractor recovers 16/16 curated interfaces with one false positive, and agrees with PDBePISA (Krissinel and Henrick, 2007) on 73/73 chain pairs (Supplementary Section S3).

### 2.2. Two ways a complex can grow

An assembly mode turns the accepted model into a map of everything that can happen: its points are partly assembled complexes and its arrows are allowed binding steps, starting from the unassembled subunits. Each route through the map to the complete complex is an allowed pathway. Formally it is a directed graph *G*(*M, R*) with start state *s*_0_; Ω is the set of allowed pathways.

#### Nucleated assembly

A declared nucleating subunit is present from the start. Each step adds one subunit that has an interface with the current complex and whose binding dependencies are already present. Different orders of adding the same subunits are different pathways: A–B–C and A–C–B are both counted.

#### Modular assembly

A state is a set of separate subcomplexes and a step joins two of them. Two subcomplexes can join when at least one interface links them, they contain no pair of competing subunits, and every subunit of the merged subcomplex finds there the subunits it depends on. A pathway is an assembly tree, which records which subcomplexes joined; joining events on separate branches are not ordered in time. The software finds each tree exactly once, by working back from the complete complex and splitting it (Supplementary Section S8.5 treats the alternative in which the order of independent events is counted).

Nucleated assembly is the special case of modular assembly in which every step adds one subunit to the subcomplex that contains the nucleus (Supplementary Proposition S1). A subcomplex that lacks the nucleus can therefore never form under nucleated assembly, whatever the evidence. In eIF3 nucleated on Prt1, Tif34–Tif35 cannot form on its own. Under modular assembly, Tif34–Tif35 and Tif32–Nip1 can form separately. Prt1 joins Tif32–Nip1, and the two then merge through the Prt1–Tif34 interface (Supplementary Figures S1A,B).

### 2.3. Counting and weighting the allowed pathways

PCJ assigns probabilities by working backwards from the complete complex, a calculation known as flow. Each step from state *s* to state *u* may carry a weight *w*(*s → u*) *>* 0 that depends only on these two states, not on how *s* was reached. The weight of a pathway is the product of the weights of its steps. With *F* = 1 at the complete complex, define

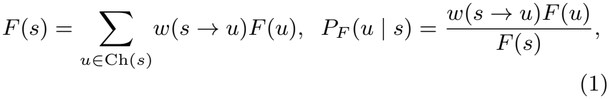

where Ch(*s*) are the states reachable from *s* in one step. In words, *F* (*s*) is the total weight of all the ways of completing a partly assembled complex, and the probability of a step is its share of that total. Unless a score is declared, every weight is 1, so all allowed pathways are equally likely and *F* (*s*_0_) is simply their number. Because the weights depend only on the current state, the recursion is dynamic programming over partial complexes, not over pathways. Counts, probabilities and supports are exact without listing complete pathways. In modular assembly the two parts joined at a step are built independently. The total weight *Z*(*S*) of the trees that build a subcomplex *S* is therefore *Z*(*S*) = ∑_*{A,B}*_ *w*(*A, B*)*Z*(*A*)*Z*(*B*), summed over the allowed splits of *S* into two parts that can join, with *Z* = 1 for a single subunit. The last join is *{A, B}* with probability *w*(*A, B*)*Z*(*A*)*Z*(*B*)*/Z*(*S*). Choosing the next allowed step uniformly at random would not give every pathway the same probability (Supplementary Proposition S2).

For a queried subcomplex *B*, the support is FS(*B*) = ∑_*x∋B*_ *P* (*x*), written FS_*U*_ for equal weights. *B* is impossible under *M* when no allowed pathway passes through it. Under equal weights this is a support of 0, while 1 means that every pathway passes through it and values between that it is optional. A strict scoring rule can also give zero probability to an intermediate that remains allowed (Section 3.4). Support is a property of the model, not a frequency measured in cells: 5/14 means that 5 of the 14 allowed pathways contain *B*, not that about 36% of complexes assemble through it.

### 2.4. When a score can rank pathways

Structural and abundance data are often turned into scores. A score can rank pathways only if it gives them different totals, and two common kinds do not (Supplementary Propositions S4–S6). With a fixed score on each interface, and a tree scored by their sum, every tree receives the same total. Each interface is formed exactly once in every complete tree, at the step where its two subunits first belong to the same subcomplex. A score attached to each subunit, such as its abundance, is likewise the same for every pathway, because every pathway uses every subunit once. To rank pathways a score must depend on the partial state or on the joining event, not only on the contacts of the finished complex.

Suppose the interface network has no loop, that is, no closed ring of interfaces connects three or more subunits. Every joining step then forms exactly one interface. Even a score computed from the interfaces closed at each step gives every tree the same total. For the interface-based join weighting considered here, loops are therefore necessary but not sufficient for ranking pathways (Supplementary Proposition S5 and Figures S1C,D; compare Lemma 1 of Vince and Bóna 2012).

To measure how far a weighting concentrates probability, we use the *effective number of pathways N*_eff_ = 2^*H*^. Here *H* is the Shannon entropy of the pathway probabilities in bits (Hill, 1973; Jost, 2006), so *N*_eff_ is the number of equally likely pathways with the same entropy. It equals |Ω| when all pathways are equally likely and falls as probability concentrates, although no pathway is removed.

### 2.5. Evidence from disassembly

Some experiments take a complex apart rather than build it. The idea is simple: the subunit that leaves most readily is taken to be the one that joined last. In native mass spectrometry, raising the ionic strength, adding organic solvent or colliding the complex with gas releases subunits and leaves stable subcomplexes. Which subunit comes off first is evidence about the pathway, read backwards. Interface sizes carry similar information, since weakly bound subunits tend to leave first. PCJ expresses such evidence as a *disassembly rule*: *P*_*B*_(*S → S \ {p}*) is the probability that subunit *p* is the next to leave the partial complex *S* (a backward policy in GFlowNet terms). The assembly probabilities follow by giving each binding order a weight equal to the product of the probabilities of its steps read backwards (Supplementary Section S8.1).

Reading disassembly as assembly run backwards assumes microscopic reversibility, which can fail for chaperone-assisted, co-translational or energy-driven assembly, so it is itself an accepted modelling decision. We write *P*_*B*_ *∝ e*^*−γb*^, where the score *b* carries the evidence and *γ* is the trust placed in it, from *γ* = 0 (ignored) to large *γ* (a strict rule). The *usefulness U* (*B*) of the evidence for a subcomplex *B* is the slope of the support of *B* at *γ* = 0. *U* = 0 means that the evidence is silent on *B*; otherwise its sign gives the direction in which trusting the evidence moves the answer (Supplementary Section S8.4).

### 2.6. Alternative models and perturbations

An interaction is often uncertain: an interface may appear in only some AlphaFold models, or be switched by phosphorylation. PCJ does not average such alternatives into one model. Each defines its own model and pathways, and combining them is a separate, explicit step (Supplementary Section S5).

A *perturbation* is a declared molecular change: a subunit deleted, knocked down or not expressed, an interface lost or gained by mutation, or an added binding dependency or competition. For each, PCJ reports whether the complete complex can still form, the largest complexes that can, which other subunits can no longer be incorporated, and the first binding step that fails. Losing a pathway is not the same as *misassembly*, the formation of non-functional or aggregation-prone species. PCJ includes such species only when a separate, documented rule is accepted.

The same reading applies to a complex that is being designed rather than one that is observed. A set of intended interfaces is an accepted model like any other. PCJ can therefore be placed after the structure-prediction step of a design pipeline, where a change to the design is read as a perturbation.

### 2.7. Several intermediates: one pathway or more

Structural and mass-spectrometry studies often resolve several intermediates of one complex. Can a single pathway pass through all of them, and if not, how many pathways are needed? For observed subcomplexes *Q* = *{B*_1_, … , *B*_*m*_*}*, each lying on at least one allowed pathway, let Ω_*i*_ be the allowed pathways that pass through *B*_*i*_. The fraction of pathways that pass through all of them is *S*_*∩*_(*Q*) = | ⋂_*i*_ Ω_*i*_|*/*|Ω|, and *κ*(*Q*) is the *minimum number of pathways* needed to pass through each at least once, so that *κ* = 1 exactly when *S*_*∩*_ *>* 0. We compute *κ* exactly, by finding the smallest set of pathways that together visit every observed intermediate.

### 2.8. Software and checks for the exact calculation

The software computes each partial complex once and reuses it, so cost grows with the number of partial complexes, not of pathways. It is practical up to about 20 subunits for networks as dense as 7ARC, and further for sparser ones (Supplementary Section S11). A browser interface exposes the same quantities. One command, pcjigsaw-analyse (Liò, 2026), applies the calculation to any table of interfaces. It reports bottlenecks, an assembly score and a sensitivity analysis. It also proposes the copies of a subunit, reads binding rules on any copy, gives the order that interface size alone predicts and compares two complexes by WL distance (Supplementary Section S12, Figs S5, S7).

### 2.9. Neural GFlowNets for larger complexes

When the subcomplexes that can form are too many for the exact calculation (Section 2.8), a learned approximation to its recursion extends the method. PCJ-GFN is a GFlowNet built to mirror the exact recursion, and is checked against it where both are feasible. A graph network (about 17,700 parameters) reads one subcomplex at a time, seeing only its own interfaces, and returns one number: an estimate of the total weight of the ways of assembling it. The last joining step that formed a subcomplex is then scored as in the exact calculation: the weight of the join times the estimates for the two parts that were joined. Nothing else is learned: the choice of steps follows from the estimates. The second version is PCJ-WLGFN, a Weisfeiler–Lehman (WL)-based GFlowNet. Its policy is built on a fixed description of each subcomplex, obtained by WL refinement (Weisfeiler and Leman, 1968; Morris et al., 2019). Each subunit starts from its interfaces and their scores, and repeatedly takes up what its neighbours carry. Only a small network on this description is trained. The same refinement labels sampled pathways and intermediates, so that symmetric copies count as one. It can be trained on the complex of interest, without exact answers, by requiring that the estimate for each subcomplex equal the sum over the ways of forming it. It can also be trained on small synthetic networks where exact answers are known and then applied to a complex it has not seen (distillation). It uses interfaces only, not binding dependencies or competitions (Supplementary Section S10).

For still larger complexes, a second GFlowNet starts from the single chains: at each step a graph network joins two parts that share an interface, so there are never more choices than interfaces. Its backward policy is fixed (by default it undoes the last join of a part chosen uniformly), and it is trained by trajectory balance (Malkin et al., 2022), without exact answers. Its samples give an estimate of log *Z* and an effective sample size, two checks that need no exact answer (Supplementary Section S10.13).

## 3. Results

Four complexes from different cellular processes are analysed exactly: yeast eIF3 (translation initiation), the neuronal SNARE fusion machinery around VAMP2 (synaptic vesicle fusion), the late steps of the yeast 20S proteasome core particle (protein degradation) and mTORC1 (growth signalling). Each has four to about ten subunits or binding partners, so every allowed pathway can be listed and every conclusion checked by hand (Supplementary Section S6, Table S6). Figure 2 works through one example, drawn as jigsaw pieces.

**Figure 2.**
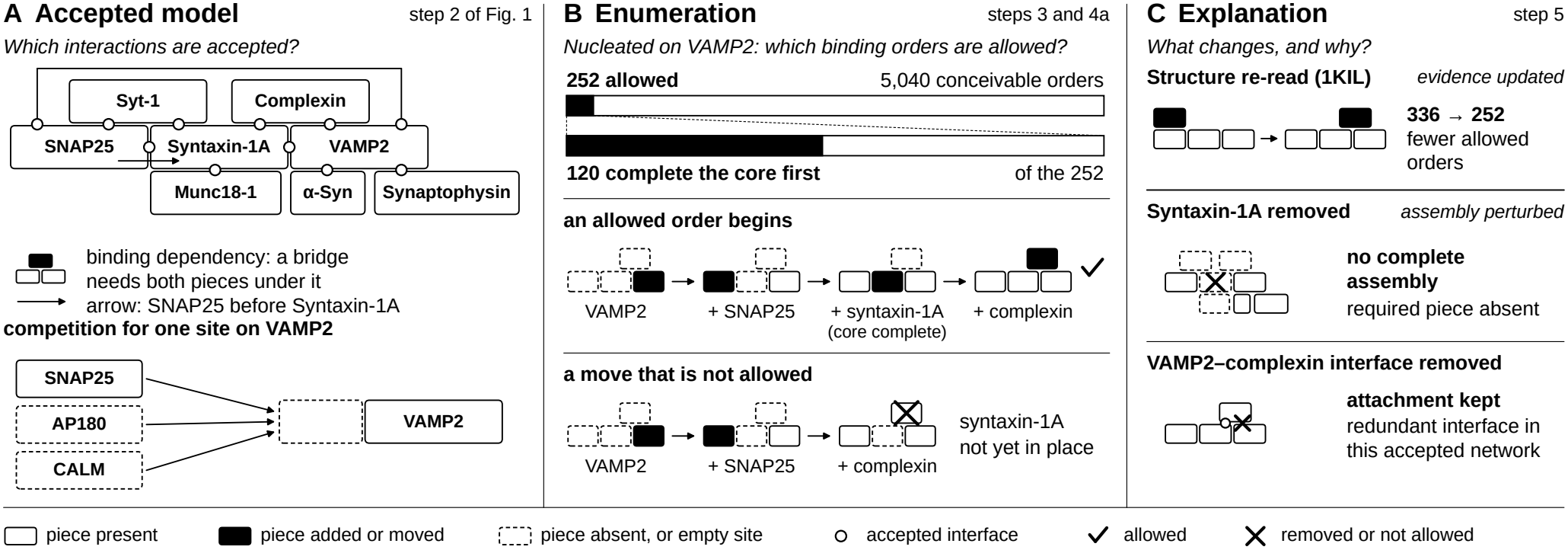
The exact calculation on one example, drawn as jigsaw pieces: the SNARE machinery around VAMP2. (A) The accepted model as printed pieces, with its interfaces (SNAP25–VAMP2, between pieces that are not adjacent, is the line above), the binding dependencies (the bridge pieces synaptotagmin-1 (Syt-1) and complexin; arrow, SNAP25 before syntaxin-1A), and one competition. (B) Enumeration under nucleated assembly, with VAMP2 as the nucleus: 252 of the 5,040 conceivable binding orders are allowed, and 120 of these complete the core before any other piece is added. (C) Explanation. Revising the evidence (PDB 1KIL) changes the allowed orders; removing syntaxin-1A leaves no complete assembly; removing the VAMP2–complexin interface changes nothing, because syntaxin-1A still attaches complexin (Section 3.2). Alt text: Three panels drawn with jigsaw-like pieces for the proteins around VAMP2: the accepted model, the allowed binding orders, and the effects of revising evidence or removing a piece.

### 3.1. Assembly mode and intermediates

Whether an observed subcomplex is an assembly intermediate can depend on the assembly mode alone. We encoded the five-subunit core of yeast eIF3 from its reported interaction topology (Politis et al., 2015) and asked whether the model could produce three subcomplexes observed by native mass spectrometry. These were not entered as constraints, but the topology was inferred from the same experiments, so this tests the model’s consistency. With Prt1 as the nucleus, 6 of the 24 conceivable binding orders are allowed. They pass through two of the three observed subcomplexes, Prt1–Tif34 and Prt1–Tif34–Tif35 (alternative encodings in Supplementary Section S2). The third, the Tif34–Tif35 dimer, lacks Prt1 and can never form (support zero; Supplementary Proposition S1). Under modular assembly, with the same evidence, it lies on 5 of the 14 assembly trees (support 0.36). The dimer is recovered by changing the assembly mode, not the evidence or the weights (Supplementary Figure S1A,B). Both counts come from one command, `pcjigsaw-analyse`, applied to the table of interfaces (Supplementary Section S12.1, which gives the command line).

Neuronal SNAREs behave in the same way. The basic model of the fusion machinery around VAMP2 (Supplementary Table S1) was built from PDB 1KIL, 5W5C and 3C98 (Chen et al., 2002; Zhou et al., 2017; Burkhardt et al., 2008) and the literature, without the native mass spectrometry species of Hesselbarth and Schmidt (2023). The question is whether the SNAP25–syntaxin-1A acceptor complex, which lacks VAMP2, can form first. With VAMP2 as the nucleus, none of the 756 allowed binding orders contains it. Under modular assembly, 284 of the 1,242 assembly trees do (22.9%). The stricter model used below, which also requires SNAP25 before syntaxin-1A (the *seating model*), gives the same answer: the acceptor lies on none of its binding orders and on 284 of its 536 assembly trees (Supplementary Figure S1E,F).

### 3.2. Revising the evidence

Re-extracting the interfaces of PDB 1KIL at the declared threshold took the binding orders allowed with VAMP2 as the nucleus from 336 to 252 (Fig. 2): complexin was found to bind VAMP2 and syntaxin-1A rather than SNAP25, and VAMP2 to bind syntaxin-1A directly, where an earlier encoding curated from the literature had neither. No weighting is introduced: the revision changes the set of allowed orders, and with it their probabilities under equal weights.

Competition for a binding site acts in the same way. A binding dependency says which partner must come first. A competition says that two partners can never be bound together, whatever the order. In a local model of mTORC1, the FKBP12–rapamycin complex and a recruitment peptide of the substrate S6K1 need the same region of the FRB domain (Choi et al., 1996; Yang et al., 2017). PCJ analyses the complex with one or the other bound, never with both. In both cases, changing the accepted model changes what is possible before any probability is assigned.

What happens when a subunit or an interface is removed, as in a deletion or a mutant? Here the evidence stands and the assembly itself is perturbed. The consequences are traced in the same way (Fig. 2C; Supplementary Table S7 and Fig. S6B). In the VAMP2 seating model, removing syntaxin-1A makes the eight-subunit complex impossible and also blocks Munc18-1, complexin and synaptotagmin-1. The first step to fail is the addition of syntaxin-1A to VAMP2–SNAP25. Removing the VAMP2–complexin interface changes nothing, because the syntaxin-1A–complexin interface offers another attachment. Removing the VAMP2–*α*-synuclein interface leaves *α*-synuclein out of the complex. PCJ does not conclude from this that *α*-synuclein aggregates. That outcome appears only if the user also accepts a rule from the literature: *α*-synuclein not bound to VAMP2 can aggregate (Burré et al., 2010; Wang et al., 2024) (Supplementary Section S5). 7ARC is a 16-chain part of complex I (Section 3.7). Two of its 46 interfaces are indispensable. For the other 44, the loss of assembly trees on removal is unrelated to interface size (Spearman *ρ* = *−*0.03): position in the network matters, not size (Supplementary Section S5).

### 3.3. Scores, abundance and sensitivity

Can structural or abundance data tell us which pathway is more likely? Sometimes, and never by removing a pathway.

Ten AlphaFold 3 predictions of the eIF3 core all recover the Tif34–Tif35 interface and contain more interfaces than the literature encoding. The interfaces present in all ten give 27 assembly trees (those present in at least eight behave alike; Supplementary Table S5). When each interface has a fixed score, the scores sum to the same value in each of the 27 trees. All remain equally likely however strongly the score is applied, as Supplementary Proposition S4 requires.

A score attached to the joining step can separate trees that summed interface scores cannot. We used *w* = exp(*λs*_*m*_), where *s*_*m*_ combines how often the interfaces formed at merge *m* recur across the ten predictions and their size (declared, not fitted) and *λ* sets how strongly the score is applied. On the literature network, which has no loop, all 14 trees remain equally likely at every *λ* (Supplementary Proposition S5). The AlphaFold network contains loops (Supplementary Figure S1C,D), and there probability concentrates. As *λ* rises from 1 to 4, the effective number of trees *N*_eff_ falls from 24.5 to 15.6 of 27 (Supplementary Table S5). The support of Tif34–Tif35 stays between 0.40 and 0.44 and does not change steadily with *λ*.

A sensitivity analysis separates the two sources of evidence. With interface size as score, the four interfaces also found by experiment and the three predicted only by AlphaFold 3 were given separate uncertainties. Tif34–Tif35 (support 0.43) remains better supported than the alternative Prt1–Tif34 dimer (0.30) for any error in the computational scores and for up to 60% error in the experimental ones (Supplementary Section S12, Fig. S7). The conclusion thus rests on the interfaces that experiment also supports.

Abundance behaves as Supplementary Proposition S6 predicts: under the sequential availability model, relative abundance affects pathway probabilities only through which of the subunits eligible to bind next does so. We then took GTEx brain-tissue transcript abundance (GTEx Consortium, 2020) as a proxy for how available each subunit is. All 252 VAMP2 binding orders remain allowed, while *N*_eff_ falls to about 60 (58 *±* 18 across brain tissues in GTEx v10; Supplementary Section S4).

We built interface networks from nine deposited structures, four trimers and five tetramers. The exact supports were compared with assembly intermediates from the literature, which were not entered as constraints. All nine reference sets were allowed (Supplementary Section S7). Haemoglobin has two copies of each chain. The tool then counts pathways up to symmetry (9 of 15) and gives the support of a class of equivalent subcomplexes: an *α*_1_*β*_1_ dimer forms on 40% of the weighted pathways, against 13–14% for *αα* or *ββ*.

For ten further complexes of 6–12 chains with intermediates reported from experiment (Peterson et al., 2018; Marsh et al., 2013), we fixed a test in advance. It is the percentile of each reported intermediate among the allowed subcomplexes of its size, with interface scores and with uniform tree weights. Uniform weights already placed the reported intermediates above the middle in nine complexes (mean percentile 0.69; 0.5 by chance), so the interface network carries most of the signal. Scores did better in six complexes and worse in two (0.74; sign test *p* = 0.29). They changed no rank in the two networks with fewest loops, nor in the three pilot networks without a loop (Supplementary Section S7.1, Proposition S5). Interfaces that close early were larger in 15 of 19 complexes (*p* = 0.002), as known (Levy et al., 2008).

We compared the most probable tree of PCJ with the size rule (Levy et al., 2008; Marsh et al., 2013) and with Path-LZerD, which predicts one order by docking the subunits (Peterson et al., 2018), on 21 complexes of three to seven chains with known order. With early joins counting more, PCJ recovers 33 of the 52 reported subcomplexes, the buried-surface rule 37 and a random tree 15. With an ensemble of five descriptors, whose weights are estimated for each complex from the others, PCJ recovers 38 and the two size rules 37.5 and 37.0. Four of the five give the same 38; choosing the subset within each fold gives 36. The simpler size rule is therefore competitive. Path-LZerD recovers 35–37 of 58 on its own set (Peterson et al., 2018), which is context rather than a comparison. Of the 550 pairs that close at different steps, 6% differ by less than 10%. Size orders 86% of the pairs that differ beyond twofold. Among the 31 near ties it orders 7, while the share of Trp, Tyr and Arg among the residues in contact orders 26 (Supplementary Section S7.3). Beyond size, no single descriptor holds in every complex, but twelve together are associated with the order (*p* = 0.0006); which one is prominent differs between complexes. Interfaces that close early tend to be apolar, to hold few polar atoms 5–10 Å behind the contact, to pack rather than hydrogen-bond and to be structured rather than coil (*p* = 0.006), and chains that the others enclose arrive early (15 complexes against 2) (Supplementary Sections S7.2 and S7.3). On larger complexes neither leads: the size rule on the yeast proteasome, PCJ on complex I (Section 3.7). These methods return one order; PCJ also returns the probability of every subcomplex and pathway, the consequences of removing a subunit or an interface, the dependence on each source of evidence, and a distance between complexes: for the 20S proteasome of eleven species it rises with the sequence divergence of the subunits (Spearman 0.45 over 55 pairs, *p* = 0.002).

### 3.4. Evidence from disassembly

Experiments that break a complex apart are a common source of evidence about intermediates. Can they weight assembly pathways? We gave the eIF3 model a disassembly rule based on AlphaFold 3 interface sizes, so that a subunit held by fewer interface residues leaves more readily (Supplementary Section S8). Under interface weighting, the Tif34 branch is held by the two weakest interfaces, so it leaves first. Pathways then concentrate on adding Tif32 and Nip1 before Tif34 and Tif35 (*N*_eff_ = 3.45 at *γ* = 1; Supplementary Table S13). The support of Prt1–Tif34, an intermediate observed by solution disruption, falls from 0.50 to 0.13, and reaches 0 if the rule is applied strictly. The rule thus predicts that Prt1–Tif34 should rarely form, yet it is observed: in those experiments this complex came apart by another route than interface size suggests, and PCJ makes the difference visible. A second disassembly score, from the number of accepted interactions, moves this support in the opposite direction (Supplementary Tables S15 and S16).

Can a neural network learn the disassembly rule? On the 252 VAMP2 binding orders, a GFlowNet given a fixed rule reproduced the exact pathway probabilities, misplacing at most 1.3% of the probability (Supplementary Section S8.3). When it also had to learn the rule, it still recovered the total weight of all pathways, but three runs settled on pathway probabilities that differed from each other by 9–11%. Disassembly experiments can therefore weight assembly pathways only when the evidence fixes the rule.

### 3.5. Several observed intermediates

In the late assembly of the yeast 20S core particle, the 13S precursor is retained in every later intermediate, so it is treated as the nucleus. The subunits to be added are *β*1, *β*5 and *β*6 (Mark et al., 2026). The model accepts that each of them contacts 13S (Supplementary Section S2). The canonical order *β*5 *→ β*6 *→ β*1 allows one binding order and excludes two precursors that have been resolved, 13S+*β*1 and 13S+*β*1+*β*5. PCJ identifies the requirement that *β*6 bind before *β*1 as responsible. Without the two declared dependencies (*β*5 before *β*6, and *β*6 before *β*1), all 3! = 6 orders are allowed and every observed precursor can form.

That each precursor can form does not mean that all lie on one pathway. No allowed pathway contains all four of the independently reconstructed classes (*S*_*∩*_ = 0). They are 13S+*β*1 (PDB 9RLA), 13S+*β*1+*β*5 (9RM1), 13S+*β*5+*β*6 (9RM0) and the 15S precursor (9RLZ). Two are needed (*κ* = 2): one in which *β*1 joins first and one in which *β*5 and *β*6 do. Leaving out each class in turn shows that 9RM0 forces the second pathway (Supplementary Fig. S6A). The data describe a family of pathways, not a single best one.

### 3.6. Testing a neural sampler

A GFlowNet is a neural network trained to generate pathways with the right probabilities. GFlowNets have been applied to molecules, sequences, phylogenetic trees and ligands, but we have not found them used for assembly pathways. We tested whether the network reproduces the pathway probabilities that PCJ calculates exactly. We trained a GFlowNet by trajectory balance (Malkin et al., 2022) to build assembly trees. The exact calculation only forbade steps that cannot be completed and evaluated the result (Supplementary Section S9). On the 1,242 trees of the basic SNARE model it reproduced the exact probabilities, with equal weights and under a deliberately irregular synthetic weighting. On a synthetic 14-subunit model with 3.6 *×* 10^8^ trees, it was accurate with equal weights. Under the irregular weighting its estimate of the total weight of all pathways was six- to seven-fold below the exact value, and supports of individual subcomplexes differed by up to 0.54 (Supplementary Fig. S2).

### 3.7. GFlowNets and Weisfeiler–Lehman

Can a sampler match the exact answer where one exists? The peripheral arm of mitochondrial complex I of *Polytomella* (PDB 7ARC; 16 chains) has 46 candidate interfaces at 5 Å (Supplementary Fig. S3). Accuracy is the mean total variation from the exact split probabilities over the 30,784 subcomplexes with more than one split (0 identical, 1 no overlap); ranges cover six runs. Choosing a split at random gives 0.55. PCJ-GFN was trained on 7ARC without exact answers. It reached 0.029–0.031 in about 100 minutes, against 0.132–0.151 for a network scoring splits directly. It learns the exact total for each subcomplex (correlation above 0.999; Supplementary Sections S10.5–S10.7, Fig. S4). One fixed description does three jobs: the policy of a sampler that reads an unseen complex, a distance that compares two complexes, and the classes an experiment observes. Learned graph networks are bounded by the same refinement and have been used in GFlowNet policies; the refinement read directly as the policy we have not found used before. PCJ-WLGFN, which learns no encoder, gave 0.033–0.034 after 18 minutes and 0.026–0.028 after 39, as accurate as the learned one at under half the cost. Of three objectives at matched cost, flow matching leads (Supplementary Section S10.17). Distilled on synthetic networks alone it reached 0.039–0.050 on 7ARC, and 0.007 against 0.105 over the 25 complexes, better in 23 of them. On those 25, an interface rule without counting gives 0.20, worse than random choice. Two quantities say where an approximate answer can be trusted, both computable before any exact one: the sampler’s flow residual (0.76) and the algebraic connectivity of the interface graph, which also ranks the subunits of a designed complex (Supplementary Sections S10.15 and S10.18). On seven *α* and seven *β* subunits its labels grouped 6,093 subcomplexes into exactly the 873 classes the symmetries give. It reproduces how often a pathway visits any member of a class, a tree counted once, to within 0.021, the maximum absolute error over the 872 intermediate classes (Supplementary Sections S10.7 and S10.16).

The GFlowNet that proposes joins recovered the exact log *Z* of 7ARC to within 0.003 (Table 1). The complete complex I (PDB 7ARD; 51 chains) is too large for the exact calculation and for PCJ-GFN. There, six runs with three backward policies agreed on log *Z* to within 0.03, and a control with all trees equal gave about 10^63^ assembly trees. These estimates are approximate: there is no answer to check them against, and at 51 chains the effective sample size falls to 35–41%, so agreement between runs and with the known order is their only support. The known order of the modules, Q module with the membrane arm first and N module last, was the most frequent: 43% of triples of chains with all trees equal and 45% with the time weighting, while the buried-surface rule joined the N and Q modules first (Supplementary Section S10.13).

**Table 1.** Neural GFlowNets and the exact calculation on the peripheral arm (7ARC) and the whole (7ARD) of complex I. TV: mean total variation from the exact split probabilities, six runs; ESS: effective sample size; pairs are two runs.

|  | 7ARC (16 chains) | 7ARD (51 chains) |
|---|---|---|
| Exact calculation | log *Z* = 30.946 | beyond its range |
| PCJ-GFN (lists splits) | TV 0.029–0.031 | beyond its range |
| GFlowNet that proposes joins | log *Z* 30.946; 30.949<br>ESS 92%; 91% | log *Z* 146.51; 146.50<br>ESS 35%; 41% |
| The same, equal tree weights |  | log *Z* 144.80; 144.77<br>(about 10<sup>63</sup> trees) |

The exact answer can itself be compared with experiment. The model of 7ARC holds only the interfaces of the finished arm. Yet the core of the N module known from mammalian cells (Signes and Fernandez-Vizarra, 2018) is the best-supported of its 621 four-chain intermediates, and the Q module is the tenth of 1,604 five-chain ones (Supplementary Section S10.12).

## 4. Discussion

Structure prediction and docking build the complex. PCJ asks what the evidence says had to happen before it existed. The two are companions, not substitutes. PCJ keeps evidence separate from what is inferred from it: each piece is accepted explicitly into a model, the assembly mode turns the model into a set of allowed pathways, and probabilities are computed over them. An intermediate that cannot form is therefore traced to an accepted interaction or to the assembly mode, not to a weight.

Whether a score can separate assembly trees depends on the interface network. Without a loop, the interface-based weights considered here are shared by all trees, and applying them more strongly cannot create a preference. Separating the trees then needs information on the state or timing of assembly, such as binding dependencies or when each join happens. The condition can be checked before any weighting (Supplementary Propositions S4–S5). In nineteen further complexes weighting changed ranks only in networks with loops and added little beyond the network.

Beyond the exact calculation each layer costs more: the interface graph ranks the subunits to check, the fixed description gives a policy and a distance without training, and a trained flow checks itself (Supplementary Section S10.18).

Everything that decides which pathways are allowed is an exact, classical calculation, as are the counts and supports of Sections 3.1–3.5 and the 7ARC reference of Table 1. The estimates of Sections 3.6 and 3.7 are sampled and measured against PCJ’s exact answer, not against experiment, and for 7ARD checked by agreement across runs and effective sample size. The sampler that proposes joins reached a 51-chain complex, where internal checks take over; 5% of the 2,533 curated human complexes in the Complex Portal (Balu et al., 2025) have more than 12 chains. Variation between tissues, species and disease states multiplies the models, and one sampler can serve many (Supplementary Sections S10.11, S10.14 and S10.15). The same description of local structure, Weisfeiler–Lehman refinement of the interface graph, runs through the sampler, the grouping of symmetric pathways, the distance between complexes and the test of a descriptor as a hypothesis (Supplementary Section S7.3).

Support describes the accepted model (Section 2.3). Unequal weights need biologically justified mappings from rates, abundances, energetics or occupancies. Crowding and diffusion are outside the model, and modular assembly is a permissive baseline that temporal, co-translational or localisation evidence can restrict. Perturbation analysis assumes that the molecular consequence of a variant is established beforehand, and predicting misassembly requires independent evidence.

Given a table of interfaces and the assembly constraints, PCJ returns which intermediates can form and how much support each receives. Foldseek-Multimer finds complexes of similar architecture (Kim et al., 2025), AlphaFold 3 and Boltz predict the structure of a complex (Abramson et al., 2024; Wohlwend et al., 2024), EnsembleFold predicts its alternative conformations (Wuyun et al., 2026), and CombFold assembles large complexes from predicted pairs (Shor and Schneidman-Duhovny, 2024). PDBePISA identifies the interfaces in a structure (Krissinel and Henrick, 2007), and DockQ scores each predicted interface against a reference structure (Mirabello and Wallner, 2024). PCJ takes these as evidence and adds how far a conclusion depends on the predicted ones (Supplementary Section S13, Table S19). Assembly also scores a predicted structure: its interfaces should allow the subcomplexes observed in experiments. On 7ARC this score followed the share of correct interfaces (Spearman 0.87). PCJ could screen candidate complexes for a desired assembly behaviour before experimental testing. For each candidate it reports whether a specified intermediate is accessible, its support, and the contacts that conclusion depends on.

## Acknowledgements

The author thanks Francesco Ceccarelli, Andrea Rubbi and Pietro Roversi for their insightful suggestions.

The author prepared the initial manuscript and figures and codes. An AI-assisted tool, Claude (Anthropic), was used subsequently to revise and edit the text and figures, to write additional analysis scripts. The author is responsible for the derivations, calculations, interpretation and accuracy of all reported results.

## Data availability

Data and code are available at https://github.com/219plgit/protein-complex-jigsaw/tree/v6.0 (MIT licence).

