## supplementary material text for "Protein Complex Jigsaw: exact counting and evidence-based weighting of protein complex assembly pathways"

Pietro Liò

#### Overview

Structure prediction and docking build the complex. PCJ asks what the accepted evidence says had to happen before it existed, so it is a companion to those tools rather than a substitute for them. This Supplementary Information supports the main text and follows the six steps of its Figure 1 (evidence, accepted model, assembly mode, exact and neural calculation, results, visual aid).

The sections fall into four parts: the models, case studies and benchmarks (Sections S1–S8), the neural samplers (S9–S10), the runtime, the software and what other approaches return (S11–S13), and the propositions with their proofs (S14). The table below ties each section to a step. It is arranged in the order of the main text. First come the terms, what was encoded, and the further numbers behind each result in the order of the Results. Then come the neural GFlowNets, the software, and existing approaches and current tools for complex discovery. Last comes everything concerning the propositions: their statements in words, their formal statements and their proofs. Terminology follows the main text. An assembly pathway is built from *subunits* linked by *interfaces*. It is constrained by *binding dependencies* (one subunit must already be bound before another can bind) and by *competition*, or mutually exclusive binding (two partners cannot occupy the same site at once). It is written either as a binding order (*nucleated* assembly) or as an assembly tree (*modular* assembly). Section S1 lists the terms and symbols. The versioned software and synthetic research components are documented in Section S12. The independent structure-only pilot is reported separately in Section S7. The public v6.0 release is available at https://github.com/219plgit/protein-complex-jigsaw/releases/tag/v6.0.



| Section | Contents | Main-text sections | Step in Fig. 1 | Page |
| --- | --- | --- | --- | --- |
| S1 | Terms and symbols | 1 | all | 2 |
| S2–S3 | Encodings; structure-derived interfaces | 2.1, 3.1–3.5 | 1, 2 | 3 |
| S4 | Additional results on allowed pathways; assembly modes and loops drawn (Fig. S1) | 2.2, 2.4, 3.1–3.3 | 3, 4a | 4 |
| S5 | Perturbations; alternative and partial evidence; off-pathway states | 2.6, 3.2 | 2, 5 | 6 |
| S6 | Summary of model changes and perturbations | 3.2, 3.5 | 5 | 8 |
| S7 | Nine-complex structure-only pilot; its sensitivity to the scores; repeated subunits and symmetry | 3.3 | 1–5 | 9 |
| S8 | Disassembly evidence and disassembly rules | 2.5, 3.4 | 4a | 25 |
| S9 | Learned GFlowNet benchmark | 3.6 | 4a, 4b | 28 |
| S10 | Neural GFlowNets tested against exact answers on 7ARC; the complete complex I; backward policies and pathways that merge | 2.9, 3.7 | 4b | 29 |
| S11 | Synthetic networks and runtime | 2.8 | 4a | 47 |
| S12 | The tool: software, bottlenecks, sensitivity analysis, assembly score, browser interface and checks | 2.8, 3.2, 3.3, 3.5, 4 | 4a, 5 | 48 |
| S13 | Comparison with existing approaches; PCJ as a companion to current tools; assembly support as a score for candidate models | 1, 4 | – | 54 |
| S14 | Propositions S1–S8: in words, formal statements and proofs | 2.2–2.5 | 3, 4a | 57 |



##### How bioinformatics and AI are combined

The integration of the two is part of what is new in PCJ. The exact calculation gives consistency, because every learned sampler is checked against it. The samplers give scalability beyond it. PCJ joins the two and keeps them apart. Its core is bioinformatics: curated evidence, graph search and an exact calculation by dynamic programming, with no training and no sampling error. AI enters in three places, each of which is checked against or governed by the exact calculation. The table shows where each is documented.

| Component | Role | Sections |
| --- | --- | --- |
| *Bioinformatics* | | |
| Accepted model and its sources | what the evidence is taken to say; every item explicit and removable | S2, S3, S5 |
| Exact calculation | counts the allowed pathways and gives their probabilities; reference for everything else | S4, S6, S8, S11, S12, S14 |
| *AI* | | |
| Predicted structures (AlphaFold 3) | one source of interfaces, accepted explicitly like any other evidence; how far a conclusion depends on them is given by the sensitivity analysis | S4, S12 |
| GFlowNet formulation | the exact calculation is a generative flow network solved without training; disassembly rules are its backward policy | S8, S14 |
| Neural GFlowNets | stand in for the exact calculation; three graph networks and four training methods compared systematically against exact answers; a GFlowNet that proposes joins, checked on 7ARC and then run on the complete 51-chain complex I | S9, S10 |

The rule that connects them is the same throughout: the classical calculation supplies exact answers, and a neural network is trusted only where it reproduces them. No biological conclusion in the article depends on a neural network. The results for the complete complex I, which only a neural sampler reaches, are stated as approximate and as properties of the model (Section S10.13).

**Part I. Models, case studies and benchmarks**

### S1 Terms and symbols

*Supports main-text Section 1; all steps of Fig. 1 of the main text.*

The table lists the terms and symbols of the main text. Formal passages also use the vocabulary of generative flow networks. The last column gives the correspondence.

| Term or symbol | Meaning | In formal passages |
| --- | --- | --- |
| Interface, $C$ | Two subunits can bind each other; no order is implied. | edge of the interface network |
| Binding dependency, $p \prec q$ | $p$ must be present before $q$ can bind. | |
| Competition, $X$ | Two partners need the same site and cannot be bound together; mutually exclusive binding. | alternative occupancy states |
| Accepted model, $M$ | The interactions relied on, each with its source $\eta$. | $M = (V, C, P, X, \eta)$ |
| Assembly mode, $\mathcal{R}$ | Nucleated (a pathway is a binding order) or modular (a pathway is an assembly tree). | construction graph $G(M, \mathcal{R})$ |
| Allowed pathways, $\Omega$ | The pathways consistent with every accepted interaction. | terminals; a pathway through states is a trajectory $\tau$ |
| Weight, $R(x)$, $w(s \to u)$ | A number attached to a complete pathway or to a single step. | reward; transition potential |
| Flow, $F(s)$ | Total weight of all the ways of completing the partial complex $s$; $F(s_0)$ is the number of allowed pathways when weights are equal. | $Z = F(s_0)$, partition function |
| $P_F(u \mid s)$ | Probability of the next binding step. | forward policy |
| Disassembly rule, $P_B$ | Probability that a given subunit is the next to leave. | backward policy |
| Support, $\mathrm{FS}(B)$ | Marginal probability that a pathway passes through subcomplex $B$; $\mathrm{FS}_U$ with equal weights. | |
| $N_{\mathrm{eff}}$ | Effective number of pathways: the number of equally likely pathways with the same entropy. | $2^{H_2(P)}$ |
| $S_\cap$, $\kappa$ | Fraction of pathways through all observed intermediates; minimum number of pathways that together pass through each of them. | set cover |
| $\lambda$, $\gamma$ | How strongly an interface score, or a disassembly score, is applied. | |
| $U(B)$ | Usefulness: the change in the support of $B$ as the evidence begins to be trusted. | slope at $\gamma = 0$ |
| Loop | A closed ring of interfaces joining three or more subunits. | cycle; a network without loops is acyclic |

In the vocabulary of generative flow networks, when each partial pathway has a single parent the backward policy is $P_B \equiv 1$ and trajectory balance reduces to $Z \prod_t P_F(s_{t+1} \mid s_t) = \tilde{R}(x)$; Section S8 relaxes this.

### S2 Encodings

*Supports main-text Sections 2.1 and 3.1–3.5; steps 1 and 2 of Fig. 1 of the main text.*

This section gives the accepted model of each complex analysed in the main text: its subunits, interfaces, binding dependencies and competitions, each with its source.

The eIF3 model has five core subunits (Tif32, Prt1, Nip1, Tif34, Tif35). The model declares four interfaces from the reported topology (Prt1–Tif34, Tif34–Tif35, Prt1–Tif32, Tif32–Nip1) and one binding dependency, Tif34$\prec$Tif35, which the interfaces already imply for a Prt1 nucleus. With Prt1 as the nucleus each subunit therefore attaches through its observed partner (Tif34 and Tif32 to Prt1, Tif35 to Tif34, Nip1 to Tif32), and 6 of 24 orders are allowed. The modular assembly has 14 trees. Alternative nucleated attachment rules (Nip1 also requiring Prt1; Tif35 requiring Tif34 and Prt1; Tif32 as the nucleus) give 6, 6 and 4 orders. The two Prt1-nucleated alternatives recover Prt1–Tif34 and Prt1–Tif34–Tif35 as the declared encoding does. With Tif32 as the nucleus none of the three observed subcomplexes can be an intermediate, because none contains Tif32. Interpreting native-MS disruption products as assembly intermediates assumes reversibility, as argued by Politis et al. [1] and Marsh et al. [2].

In the proteasome model the nucleus is the 13S precursor (complete $\alpha$-ring, $\beta2$–$\beta4$, Ump1, Pba1–Pba2); subunits $\beta1, \beta5, \beta6$. Each of $\beta1$, $\beta5$ and $\beta6$ is accepted as binding the 13S precursor directly. Interfaces from PDB 9RM0 ($\beta5$, $\beta6$) and 9RLA ($\beta1$) [3]: $\beta6$–$\beta5$ (22+20 residues), $\beta6$–$\alpha5$ (12+10), $\beta6$–$\alpha6$ (4+4); $\beta1$ binds Ump1 (10+8), $\alpha1$ (8+9), $\alpha7$ (8+7) and $\beta2$ (6+8). A direct $\beta5$–13S interface is accepted from the precursor model but no residue-count measurement for that specific contact is supplied here. It is therefore not presented as independently quantified structural extraction. The order space is conditional on formation of the 13S precursor. The 13S+$\beta5$ composition, resolved only within a concentration-induced dimer, is reachable but kept out of the calculation of the minimum

| Relation | Type | Evidence |
| --- | --- | --- |
| VAMP2–SNAP25 | interface | PDB 1KIL interface |
| VAMP2–syntaxin-1A | interface | PDB 1KIL, 34 interface residues |
| VAMP2–complexin | interface | PDB 1KIL, 13 residues on VAMP2 |
| SNAP25–syntaxin-1A | interface | PDB 1KIL interface |
| SNAP25–Syt-1 | interface | PDB 5W5C, 4+5 residues (SNAP25 N-terminal motif) |
| syntaxin-1A–complexin | interface | PDB 1KIL, 10 residues on syntaxin-1A |
| syntaxin-1A–Syt-1 | interface | PDB 5W5C, 11+14 residues |
| syntaxin-1A–Munc18-1 | interface | PDB 3C98, 64+50 residues |
| VAMP2–synaptophysin | interface | curated, vesicle face |
| VAMP2–$\alpha$-synuclein | interface | curated, N-terminus aa 1–28 |
| VAMP2 $\prec$ complexin | binding dependency | declared modelling assumption |
| syntaxin-1A $\prec$ complexin | binding dependency | declared modelling assumption |
| SNAP25 $\prec$ Syt-1 | binding dependency | declared modelling assumption |
| syntaxin-1A $\prec$ Syt-1 | binding dependency | declared modelling assumption |
| syntaxin-1A $\prec$ Munc18-1 | binding dependency | Munc18-1 is a syntaxin-binding chaperone |

Table S1: Encoding of the eight-subunit VAMP2 fusion state (756 nucleated binding orders; 1,242 assembly trees). The seating model used for the 336→252 correction and the perturbation analysis additionally declares SNAP25 $\prec$ syntaxin-1A (252 nucleated binding orders; 536 assembly trees). Interfaces are never converted into binding dependencies; each binding dependency carries mechanistic evidence or an explicit modelling-assumption label. The declared competition between SNAP25, AP180 and CALM for one VAMP2 site defines separately enumerated alternative-occupancy states and does not affect these counts.

number of pathways. It cannot share a pathway with 13S+$\beta$1, so including it would require two pathways even without 9RM0.

In the mTORC1 model, FKBP12–rapamycin (PDB 1FAP) and an S6K1 recruitment peptide (PDB 5WBH) are alternative occupants of the FRB site [4, 5]; mTOR, mLST8 and RAPTOR provide the local context.

### S3 Structure-derived interfaces

*Supports main-text Sections 2.1 and 3.2; steps 1 and 2 of Fig. 1 of the main text.*

A residue is an interface residue when any heavy atom lies within 5 Å of a heavy atom of the partner chain. A chain pair is an interface when at least three qualifying residues are present. Chain identities are mapped from entity records, and two independent parsers agree exactly on all reported interfaces. The thresholds are operational. Overlapping partner interfaces on a common hub are scored by $O(A, B) = |I_A \cap I_B| / \min(|I_A|, |I_B|)$ and declared exclusive above a threshold. At these thresholds the extractor recovers 16/16 curated positive interfaces with one false positive ($F_1 = 0.97$) and agrees with PDBePISA on 73/73 chain pairs.

### S4 Additional results on allowed pathways

*Supports main-text Sections 2.2, 2.4 and 3.1–3.3; steps 3 and 4a of Fig. 1 of the main text.*

This section gives the further numbers behind Sections 3.1–3.3 of the main text: how the support of the SNARE acceptor complex depends on the declared binding dependencies (Table S2), the supports of SNARE and eIF3 subcomplexes (Tables S3 and S4) and the effect of scores (Table S5). Figure S1, at the end of the section, draws the two assembly modes and the interface loops on which these results depend. The basic SNARE network is a further case for the scores: it has loops, but every tree closes them in the same way, so a score that counts the interfaces formed at each joining step is the same for all trees.

The same graphs identify which interfaces carry mechanistic information. Deleting each interface of the 10/10 graph in turn leaves 27 trees for Prt1–Tif35, 23 for Tif32–Tif35, 20 for Tif32–Prt1 and for Tif32–Nip1, 17 for

| Encoding | Assembly trees | Acceptor support |
| --- | --- | --- |
| All declared binding dependencies | 1,242 | 284/1,242 (0.229) |
| Complexin binding dependencies omitted | 2,272 | 532/2,272 (0.234) |
| Syt-1 binding dependencies omitted | 2,750 | 284/2,750 (0.103) |
| Interfaces only | 5,412 | 532/5,412 (0.098) |

Table S2: Sensitivity of the SNAP25–syntaxin-1A acceptor support to the declared binding dependency assumptions. Omitting the complexin dependencies leaves the support as it was (0.229 against 0.234); omitting those of Syt-1 brings it to 0.103, so this conclusion rests on the Syt-1 evidence.

| Query | Nucleated (756) | Modular (1,242) |
| --- | --- | --- |
| SNAP25:syntaxin-1A | 0/756 | 284/1,242 (0.23) |
| SNAP25:VAMP2 | 180/756 (0.24) | 220/1,242 (0.18) |
| VAMP2:syntaxin-1A | 360/756 (0.48) | 360/1,242 (0.29) |
| Ternary SNARE | 240/756 (0.32) | 360/1,242 (0.29) |
| Ternary SNARE + complexin | 72/756 (0.10) | 96/1,242 (0.08) |

Table S3: Exact support of SNARE subcomplexes under the basic SNARE model (Table S1) in both assembly modes. In modular space the VAMP2:syntaxin-1A and ternary supports coincide, but 120 trees contain both, 240 only the binary and 240 only the ternary complex.

| Interface set | Trees | Tif34–Tif35 | Prt1–Tif34–Tif35 |
| --- | --- | --- | --- |
| Declared encoding | 14 | 5/14 (0.36) | 4/14 (0.29) |
| AlphaFold 3, 10/10 | 27 | 12/27 (0.44) | 6/27 (0.22) |
| AlphaFold 3, $\geq$8/10 | 30 | 15/30 (0.50) | 6/30 (0.20) |

Table S4: Unweighted eIF3 support under literature and recurrent AlphaFold 3 interface sets. Denser interface networks enlarge the set of allowed pathways: an added interface creates a new way to merge.

Prt1–Nip1, 15 for Tif34–Tif35 and 12 for Prt1–Tif34. Prt1–Tif35 is structurally redundant, whereas deleting Prt1–Tif34 removes 15 of the 27 pathways. Leave-one-out ablation of the declared eIF3 binding dependencies changes nothing: removing any or all of them leaves the 6 nucleated binding orders and the 14 assembly trees, because each subunit can only join a complex it interfaces and the interface network already fixes the order. The ordering information in the declared eIF3 model therefore comes from which subunits touch which, and none from structural weighting. (A binding dependency-only nucleated rule that ignores interfaces would attribute 1 bit each to the attachment rules Tif34$\rightarrow$Tif35 and Tif32$\rightarrow$Nip1, because it lets Tif35 or Nip1 join a complex they do not touch.)

With interface scores as weights, under the 10/10 interface set the Tif34–Tif35 support is 0.444, 0.409, 0.402 and 0.421 at $\lambda = 0, 1, 2, 4$; under the $\geq$8/10 set 0.500, 0.467, 0.453 and 0.450; under the declared encoding 0.357 at every $\lambda$. At $\lambda = 1$ on the 10/10 set the five leading pathways carry 0.0562, 0.0555, 0.0555, 0.0523 and 0.0518. The pathway in which Prt1–Tif32 and Tif34–Tif35 form as independent modules before joining keeps a constant rank across the sweep, whereas others move by ten or more places, so rank stability is reported alongside mass.

The ten AlphaFold 3 predictions recover the Tif34–Tif35 interface with a median of 84 interface residues (range 82–90). Under the fixed edge-additive score the seven interface scores of the 10/10 graph sum to 38.4447 in each of the 27 trees. The interface-level potential is $w = \exp(\lambda s_m)$ with $s_m = \bar{r}_m + \log(1 + n_m)$. Here $\bar{r}_m$ is the mean recurrence across predictions of the interfaces crossing merge $m$, and $n_m$ is the median, over those interfaces, of their number of interface residues (each itself the median across the ten predictions). The coefficients are declared, not fitted, and $\lambda$ is swept as a sensitivity parameter.

Under the GTEx abundance-weighted competition (Supplementary Proposition S6), all 252 VAMP2 binding orders remain allowed. The effective number of binding orders is $57.8 \pm 18.4$ in GTEx v10 and $63.7 \pm 25.2$ in v8, the mean $\pm$ SD of tissue means across brain tissues. These were computed by `analyse_gtex_abundance.py` from the GTEx expression files, which users download from the GTEx portal.

As an annotation rather than a reward, only 6 of the 252 VAMP2 binding orders are consistent with a coarse evolutionary-age ordering of the subunits, and conservation tier is barely associated with assembly depth (Kendall $\tau_b = -0.13$). Comparing assembly modes is meaningful only within one model, so the basic SNARE model (756 binding orders, 1,242 trees) and the stricter seating model (252 binding orders, 536 trees) are reported separately. The SNAP25–syntaxin-1A acceptor occurs in 284 trees in both.

| Interface set | Interface loops | Trees | $N_{\text{eff}}$ at $\lambda =$ | | | Top-5 mass |
|---|---|---|---|---|---|---|
| | | | 1 | 2 | 4 | $\lambda = 0 \rightarrow 4$ |
| Literature (declared) | 0 | 14 | 14.00 | 14.00 | 14.00 | $0.357 \rightarrow 0.357$ |
| AlphaFold 3, 10/10 | 3 | 27 | 24.49 | 20.42 | 15.61 | $0.185 \rightarrow 0.412$ |
| AlphaFold 3, $\geq$8/10 | 4 | 30 | 27.86 | 24.16 | 18.06 | $0.167 \rightarrow 0.432$ |
| VAMP2, Plackett–Luce encounter prior (GTEx v10): 252 binding orders allowed, $N_{\text{eff}} = 57.8 \pm 18.4$ | | | | | | |

Table S5: **Scores shift probability between pathways only when they depend on the assembly state** (main text, Section 3.3). The interface potential cannot distinguish trees on the loop-free literature network (Proposition S5) but concentrates the AlphaFold networks, which contain loops; a state-dependent abundance weighting concentrates the VAMP2 space without removing any pathway.

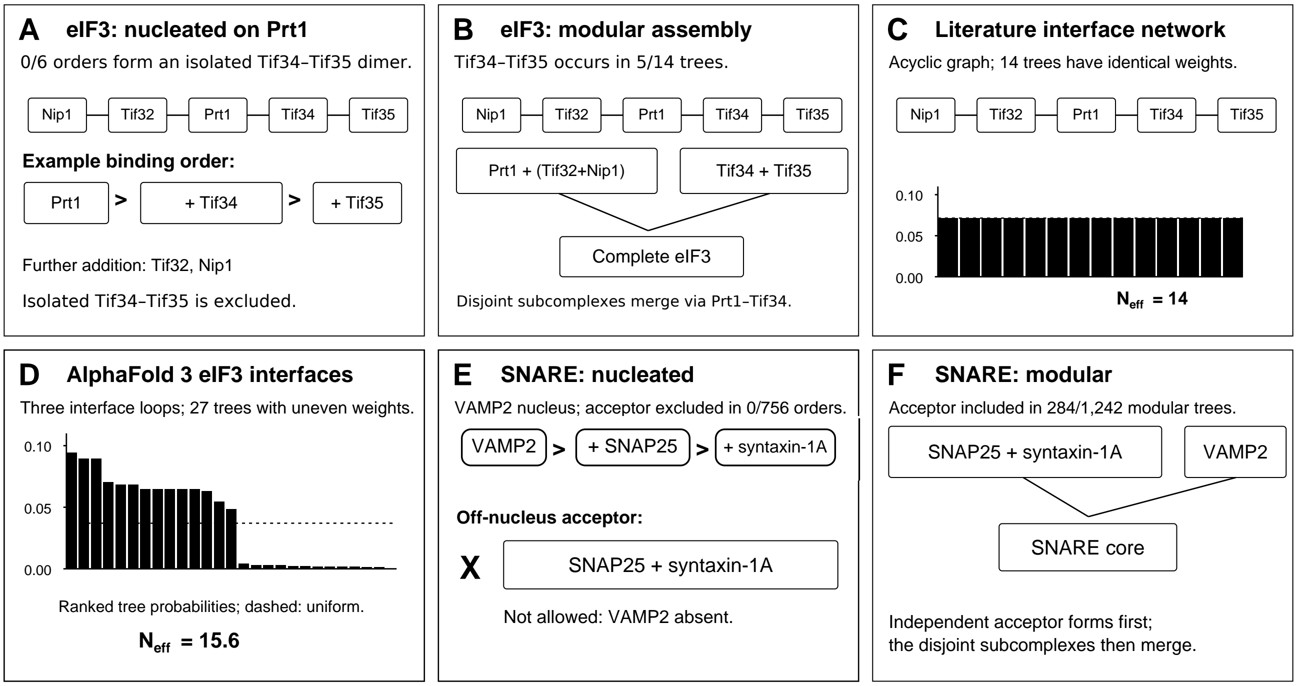


Figure S1: **Assembly representations and interface-based weighting.** (A) The accepted eIF3 interfaces include Nip1–Tif32–Prt1–Tif34–Tif35: Prt1-nucleated assembly excludes the isolated Tif34–Tif35 dimer (0/6 binding orders). (B) Modular assembly permits the disjoint Tif34–Tif35 and Tif32–Nip1 subcomplexes, which may subsequently merge via Prt1–Tif34 (the Tif34–Tif35 intermediate occurs in 5/14 trees). (C) The literature interface network, which has no loop, leaves 14 trees equally weighted under the interface-additive score (Supplementary Proposition S5). (D) 27-tree probability distribution for the three-loop AlphaFold-derived eIF3 interface network, showing concentration relative to uniform weighting ($N_{\text{eff}} = 15.6$); the full three- and four-loop results are in Supplementary Table S5. (E,F) The SNAP25–syntaxin-1A acceptor cannot form independently in VAMP2-nucleated assembly (0/756 binding orders), but appears in 284/1,242 assembly trees of the basic SNARE model. Diagrams illustrate allowed intermediates rather than experimentally observed time order.

### S5 Perturbations; alternative and partial evidence; off-pathway states

*Supports main-text Sections 2.6 and 3.2; steps 2 and 5 of Fig. 1 of the main text.*

Declared perturbations of the VAMP2 model are recomputed exactly (Table S7). Making syntaxin-1A unavailable makes the eight-subunit target unreachable and blocks Munc18-1, complexin and Syt-1 secondarily. The earliest recurrent failure is the attempted addition of syntaxin-1A to the VAMP2–SNAP25 state, and the largest trapped state contains VAMP2, SNAP25, synaptophysin and $\alpha$-synuclein. Making Munc18-1 unavailable is local: the other seven subunits remain jointly reachable in 60 maximal binding orders. Removing the VAMP2–complexin interface changes nothing, because the syntaxin-1A–complexin interface provides an alternative attachment; removing both complexin interfaces makes complexin unreachable.

Removing the VAMP2–$\alpha$-synuclein interface blocks productive incorporation of $\alpha$-synuclein while the other seven subunits remain jointly reachable. PCJ does not infer aggregation from this loss. Only when a provenance-linked rule encoding the reported protective role of VAMP2 binding [6, 7] is accepted does an aggregation-prone off-pathway state enter the extended graph. Model uncertainty is handled in the same explicit way. Suppose a modification that gates the SNAP25–syntaxin-1A core interface is present with probability $p$. The two accepted graphs are then kept separate, and the expected number of fusion-competent binding orders is $(1 - p) \times 252$. No individual graph has a fractional count.

Reference binding orders are replayed under the perturbed model until a binding step is no longer possible. The first blocked step, the preceding state and the declared reason are reported. Maximal perturbed states are computed independently, so that a locally blocked transition is not confused with the largest state reachable by other allowed additions. Off-pathway rules carry provenance and an outcome label (dead end, aberrant complex or aggregation-prone state) and are tested for being allowed under the perturbed state.

#### Which interfaces matter: evidence removed one interface at a time

Structural evidence is often incomplete: a contact may fall below the distance threshold, lie in a region of low resolution, or be absent from a partial structure. We asked what happens to the exact answer when interfaces are missing, and whether the effect of an interface is explained by its size. Interface size is the number of atom pairs within 5 Å.

Each of the 46 interfaces of the 16-chain network of 7ARC (Section S10) was removed in turn and the exact calculation repeated. Two interfaces are indispensable: without 75 kDa–B8 or without SDAP2–B14 the complex cannot assemble, because each is the only link to part of the structure. SDAP2–B14 has 289 atom pairs, below the median of 320. For the other 44 the complex still assembles. The number of assembly trees falls by 3% to 24% (median 11%), between 4 and 2,904 of the 30,830 possible subcomplexes are lost, and the supports of intermediates shift by 2% to 10%. At least 15 of the 20 most probable intermediates remain among the 20 most probable. (The shift is half the summed absolute change in the supports of all intermediates, relative to their total in the complete network.)

The loss of assembly trees is unrelated to the size of the interface removed (Spearman correlation $-0.03$). With the size-derived scores of Section S10 the shift in supports does follow size (0.74). That is because a larger interface carries a larger score. With all scores equal, so that every tree is equally likely, the correlation is $-0.05$. The three largest interfaces then rank 42nd, 35th and 43rd of 44 in influence, and the second most influential, 75 kDa–B14, is of median size (324 atom pairs). What predicts influence is position: the shift in supports follows the loss of trees (0.97) and is larger for interfaces whose subunits have few other partners ($-0.59$ with the smaller of the two partner counts). This is in part a consequence of the model, since with equal weights the calculation uses no sizes. What is observed is that in this structure the large interfaces do not sit in the critical positions.

Interfaces were then removed one after another until the complex could no longer assemble.

| Order of removal | Removed before assembly becomes impossible | Shift in supports after | | Top-20 intermediates kept after 5 |
|---|---:|---:|---:|---:|
| | | 5 removed | 8 removed | |
| Smallest first | 20 | 0.07 | 0.12 | 18 |
| Largest first | 11 | 0.15 | 0.20 | 15 |
| Random, order 1 | 27 | 0.12 | 0.20 | 17 |
| Random, order 2 | 1 | – | – | – |
| Random, order 3 | 25 | 0.13 | 0.21 | 16 |

The answer changes gradually and then at once, when an indispensable interface is reached. In the second random order that was the second interface removed. Losing small contacts first, the most realistic case, is the most benign: with the 20 smallest interfaces missing (43% of all) the complex still assembles, and 13 of the 20 most probable intermediates are still among the 20 most probable.

The same removal was applied to the nine complexes of Section S7, with interface networks extracted again from the coordinates by an independent script (5 Å, at least three residue pairs). The numbers of assembly trees agree with Table S8 for all nine.

| PDB | Chains | Interfaces | Trees | Network | Indispensable | Trees left after one removal |
|---|---:|---:|---:|---|---:|---|
| 1A0R | 3 | 2 | 2 | chain | 2 | – |
| 1VCB | 3 | 2 | 2 | chain | 2 | – |
| 2BQ1 | 4 | 3 | 5 | chain | 3 | – |
| 1IKN | 3 | 3 | 3 | every pair in contact | 0 | 2 |
| 2AZE | 3 | 3 | 3 | every pair in contact | 0 | 2 |
| 2E9X | 4 | 6 | 15 | every pair in contact | 0 | 12 |
| 2QSP | 4 | 6 | 15 | every pair in contact | 0 | 12 |
| 1KF6 | 4 | 5 | 12 | one pair not in contact | 0 | 8 (four interfaces) or 10 (one) |
| 3FH6 | 4 | 5 | 12 | one pair not in contact | 0 | 8 (four interfaces) or 10 (one) |

Of the 35 interfaces, seven are indispensable, all in the three chain-like complexes. Elsewhere the effect of a removal is fixed by the shape of the network and is the same whatever the size. In 2E9X the A–B contact has 25 atom pairs and B–D has 1,009, and removing either leaves 12 of 15 trees. In 2QSP sizes range from 22 to 486 with the same effect. The least influential interface is a large one in 1KF6 (808 atom pairs) and the smallest in 3FH6 (80).

As a control, the homodimeric citrate synthase of *Pyrococcus furiosus* (PDB 1AJ8; 8) has two chains and one interface (3,428 atom pairs at 5 Å). PCJ returns one assembly step and one pathway, and removing the interface makes the dimer impossible, as it must. A homodimer tests the extraction and the handling of identical chains, not the combinatorial part of the method.

For the question of which pathways are allowed, the weakest accepted contact counts as much as the strongest. Accepting or rejecting a contact of 22 atom pairs changes the answer from 12 trees to 15, as a contact forty times larger would. The marginal contacts are the uncertain ones, so it is there that an explicit decision matters most. Size enters the conclusions only through the scores that the user chooses to derive from it. These results concern the interface-only model and equal or size-derived scores.

### S6 Summary of model changes and perturbations

*Supports main-text Sections 3.2 and 3.5; step 5 of Fig. 1 of the main text.*

Two tables collect results from the case studies: what changes when the accepted model or the assembly mode is changed (Table S6), and the outcome of each declared perturbation of the VAMP2 model (Table S7).

Table S6 makes one point in five systems: a conclusion about an intermediate is a conclusion about the model it was drawn from. In each row a single declared element changes, and either a subcomplex that no pathway reached becomes reachable or the set of allowed pathways changes size. The assembly mode alone accounts for two of the five rows.

Table S7 reads the perturbations of one system. Losing a subunit is not confined to that subunit: when syntaxin-1A is unavailable the complex stops at four of its eight subunits, and Munc18-1, complexin and Syt-1 are blocked with it. Losing one interface can instead be absorbed, as the VAMP2–complexin interface is by the syntaxin-1A–complexin interface, which leaves every wild-type binding order in place. Both outcomes are read from the same calculation, and which of the two occurs is a property of the network rather than of the size of the change.

| System | Question | Change to $M$ or $\mathcal{R}$ | Exact result |
|---|---|---|---|
| eIF3 | Can the off-nucleus dimer form? | nucleus → modular | 0 → 5/14 trees contain Tif34–Tif35 |
| SNARE | Is the acceptor complex allowed? | nucleus → modular | 0/756 → 284/1,242 |
| VAMP2 | Does a structural correction matter? | revise interfaces (PDB 1KIL) | 336 → 252 binding orders of 5,040 |
| mTORC1 | Can both FRB occupants coexist? | competing subunits | 6 trees per state; joint state 0 |
| Proteasome | Do all precursors fit one pathway? | remove unsupported $\beta5 \prec \beta6 \prec \beta1$ | 1 → 6 orders; $S_{\cap} = 0$, $\kappa = 2$ |

Table S6: **Changes to the accepted model or assembly mode and their exact consequences.** All values are counts within the declared set of allowed pathways, not cellular frequencies.

| Scenario | Full target | Largest state | Consequence |
| --- | --- | --- | --- |
| Wild type | 252 binding orders | 8/8 | — |
| Syntaxin-1A unavailable | unreachable | 4/8; 6 maximal | Munc18-1, complexin, Syt-1 blocked |
| SNAP25 unavailable | unreachable | 3/8; 2 maximal | syntaxin-1A, Munc18-1, complexin, Syt-1 blocked |
| Munc18-1 unavailable | unreachable | 7/8; 60 maximal | no secondary loss |
| VAMP2–complexin interface removed | 252 binding orders | 8/8 | buffered by syntaxin-1A–complexin |
| Both complexin interfaces removed | unreachable | 7/8; 60 maximal | complexin cannot attach |

Table S7: **Exact VAMP2 perturbation outcomes** in the nucleated seating model (252 wild-type binding orders). Perturbations are declared molecular edits, not pathogenicity predictions.

### S7 Nine-complex structure-only pilot

*Supports main-text Section 3.3; steps 1 to 5 of Fig. 1 of the main text.*

This section reports the pilot of Section 3.3 of the main text: interface networks built from nine deposited structures, compared with assembly intermediates proposed in the literature.

This section uses several sets of complexes, each chosen for the question it answers. The table lists them. A count such as “19 of the 25” in the text below is a result, the number of complexes in which something holds, and not one of these sets.

| Question | Complexes | $n$ | What is measured |
| --- | --- | --- | --- |
| Are the reported intermediates allowed, and do the scores move their support? | The pilot: four trimers and five tetramers, from structures alone | 9 | Whether each reported intermediate is an allowed subcomplex, and its support under equal and under interface weights |
| Do interface scores improve the ranking of the reported intermediates? | A second set, of 6 to 12 chains, with no complex of the pilot in it (set A, six; set B, four) | 10 | The mean percentile of the reported intermediates: 0.69 under equal weights, 0.74 with scores |
| Are the interfaces that close early the larger ones? | The pilot and the second set together | 19 | Within each complex, the rank correlation of interface size with closing step; a sign test over the complexes |
| Does PCJ recover a known order as well as methods that return one order? | The complexes with known order of Peterson et al. [9], of three to seven chains; it holds the nine of the pilot and six of set A | 21 | Reported subcomplexes recovered, of the 52 reported |
| Which descriptors beyond size go with closing early? | The complexes with reported subcomplexes, holding 195 interfaces | 25 | Each descriptor against closing step within every complex, alone and as a set |
| Does a flexible interface close late? | The same 25 with RNA polymerase II and the two half-proteasomes, holding 365 interfaces | 28 | The coil fraction against closing step within every complex |

We assessed PCJ exact assembly-tree enumeration against candidate intermediates transcribed from the assembly-order study of Peterson et al. [9] (PDB IDs 1A0R, 1IKN, 1VCB, 2AZE, 2E9X, 1KF6, 2BQ1, 2QSP and 3FH6). Four three-chain complexes and five four-chain complexes were processed. The deposited structures supply interface contacts only; published assembly events were held out of the accepted interface network and used solely as evaluation queries. The trimer and tetramer reference annotations are *provisional*: biological chain mappings, repeated-subunit symmetry and source-evidence provenance were not independently established for every entry. Thus the analysis is a structural pilot, not a measurement of validated biological assembly-order prediction. The structural interface parameter was fixed at $\lambda_{\text{int}} = 0.35$ as a pilot choice, not calibrated on the nine reference outcomes. It is distinct from the disassembly trust parameter $\gamma$ in Section S8. The sensitivity of the pilot to the scores is examined below.

Protein-interface edges were extracted from deposited mmCIF coordinates, using a distance threshold of 5 Å and at least three contacting residue pairs per chain pair. We repeated the pilot at distance cutoffs of 4, 5 and 6 Å (same residue-pair threshold), and for the four trimers additionally varied the minimum count among 1, 3 and 5 residue pairs at 5 Å. One structural assembly was selected for each case (2E9X, 1KF6: author chains A–D; 2BQ1: E,F,I,J; 2QSP: A–D; 3FH6: F,G,A,B). For each graph the PCJ exact assembly-tree engine enumerated allowed connected binary trees. We calculated the fraction of allowed trees containing the candidate intermediate events (uniform support), and their summed probability under a fixed interface-based weighting ($\lambda_{\text{int}} = 0.35$). The enrichment is weighted support divided by uniform support, with no parameter optimisation on these nine outcomes.

A reference set can be partly specified: its support is the probability of all compatible trees, not necessarily one complete order. Reported tree counts concern labelled PDB author chains, so the repeated subunits of 2BQ1 and 2QSP are counted as distinct. The count up to symmetry is given below for 2QSP.

Table S8: Nine-complex structural pilot at 5 Å and at least three contacting residue pairs. All candidate intermediate sets were allowed, subject to independent annotation audit. The number of compatible trees is reported for the reference set.

| PDB | Allowed | Compatible | Uniform | Weighted | Enrichment |
| --- | ---: | ---: | ---: | ---: | ---: |
| 1A0R | 2 | 1 | 0.5000 | 0.5000 | 1.0000 |
| 1IKN | 3 | 1 | 0.3333 | 0.3272 | 0.9817 |
| 1VCB | 2 | 1 | 0.5000 | 0.5000 | 1.0000 |
| 2AZE | 3 | 1 | 0.3333 | 0.3736 | 1.1207 |
| 2E9X | 15 | 1 | 0.0667 | 0.0829 | 1.2433 |
| 1KF6 | 12 | 1 | 0.0833 | 0.1109 | 1.3311 |
| 2BQ1 | 5 | 1 | 0.2000 | 0.2000 | 1.0000 |
| 2QSP | 15 | 1 | 0.0667 | 0.0896 | 1.3440 |
| 3FH6 | 12 | 3 | 0.2500 | 0.2607 | 1.0430 |

The trimer queries were 1A0R: BG; 1IKN: AC; 1VCB: AB; and 2AZE: AB. The tetramer queries were 2E9X: BD and ABD; 1KF6: CD and BCD; 2BQ1: EF and IJ; 2QSP: AB and CD; and 3FH6: AB. All refer to the specified PDB author chains, not automatically to biological protein names. For 3FH6 the single AB query tests a shared putative MalK-dimer event, not each alternative complete assembly order. In 2BQ1 and 2QSP the two dimer queries represent separate branches of an assembly tree. Candidate-to-experimental correspondence and chain equivalence classes are not independently established by this pilot.

Table S9: Distance-cutoff sensitivity for the five four-chain cases, using a minimum of three contacting residue pairs. Cells show enrichment of the reference events over uniform support; the last column shows allowed-tree counts across 4/5/6 Å.

| PDB | 4 Å | 5 Å | 6 Å | Trees (4/5/6 Å) |
| --- | ---: | ---: | ---: | ---: |
| 2E9X | 1.2336 | 1.2433 | 1.2296 | 15/15/15 |
| 1KF6 | 1.2937 | 1.3311 | 1.3423 | 12/12/12 |
| 2BQ1 | 1.0000 | 1.0000 | 1.0000 | 5/5/5 |
| 2QSP | 1.1071 | 1.3440 | 1.2926 | 10/15/15 |
| 3FH6 | 1.0524 | 1.0430 | 1.0678 | 12/12/12 |

At 5 Å, raising the minimum contact-pair count from one to three removes the single-pair G–P interface in 1A0R, changing the number of allowed trees from three to two. Recalculation with the PCJ exact-flow engine from the logged contact counts, retaining only accepted edges in the merge score, gives identical tree weights and BG support exactly 0.50000000. The 3- and 5-pair results coincide. The other trimer counts and supports were unchanged across thresholds of 1, 3 and 5 contacting pairs. At a three-pair minimum and 4–6 Å, 1A0R remains effectively tied between two alternatives and 1VCB stays exactly tied. 2AZE favours the candidate AB event. 1IKN consistently favours AD rather than its candidate AC event (AC support 0.3307, 0.3272, 0.3238 at 4, 5, 6 Å). Thus the fact that a candidate is allowed does not imply reliable top-ranked assembly-order prediction. For 2BQ1 the selected interface network has no loop, and each of its five allowed trees has equal probability. For 2QSP, pruning at 4 Å reduces the allowed space from 15 to 10 trees; reporting that sensitivity is essential.

Size is one property of an interface; what it is made of is another. For every interface of the nine complexes we computed the fraction of contacting residues in helices and in strands, from the secondary-structure records of the deposited files. We then repeated the exact calculation with the join weight used for 7ARC (Section S10), taking the standardised score from size (logarithm of atom pairs), from helix content, or from helix plus strand content. In the 6 complexes with a loop, the support of the reference events rose above its value under equal weights in 6 (size), 3 (helix content) and 5 (helix plus strand content). Every change was small, and none alters which trees are allowed. In 1IKN the reference interface A–C is made of strands (58% strand, 6% helix), so a helix score lowers its support (0.312) and a score counting all regular structure raises it most (0.400; equal weights 0.333). Composition and size are not independent descriptors. Across the 36 interfaces of the nine complexes and the 1AJ8 control, smaller interfaces tended to be slightly more polar (Spearman $\rho = -0.23$, $p = 0.18$): polar or charged residues are 57% of those in contact in interfaces of fewer than 30 residues and 50% in larger ones. More polar interfaces contained fewer helical residues ($\rho = -0.37$, $p = 0.03$). With this weighting, which differs from that of Table S8, composition is thus no more informative than size on these complexes.

Descriptors used to predict binding affinity can be declared as scores in the same way. Models based on the numbers of interfacial contacts between residue classes predict the affinity of protein–protein complexes [10], and among the residues at the interface tyrosine, followed by glycine and serine, has been reported as the most informative [11]. We therefore added three counts per interface: contacting residue pairs with one polar or charged and one apolar residue, pairs with two apolar residues, and contacting tyrosine, glycine and serine residues.

Two residues of different chains are in contact when any of their non-hydrogen atoms are within 5 Å in the first biological assembly. Size is the number of such atom pairs. Helix and strand content are the fractions of contacting residues inside the helix and sheet records of the deposited file. Asp, Glu, Lys, Arg, His, Asn, Gln, Ser, Thr and Tyr are counted as polar or charged and the other residues as apolar. This two-class division is coarser than the three classes of Vangone and Bonvin [10]. Counts enter as $\log(1 + \text{count})$ and fractions unchanged. Each descriptor is standardised over the interfaces of the complex and limited to $\pm 1.5$, and then used as the interface score in the join weight of Section S10. No descriptor is fitted to assembly data, and none is an estimate of affinity.

Table S10: Exact support of the reference events in the six pilot complexes with a loop, with the interface score taken from different descriptors. The three complexes without a loop give the same support under every score (Proposition S5).

| Complex | Reference events | Trees | Equal weights | Size (atom pairs) | Helix content | Helix + strand | Polar–apolar contacts | Apolar–apolar contacts | Tyr + Gly + Ser residues |
| --- | --- | --- | --- | --- | --- | --- | --- | --- | --- |
| 1IKN | AC | 3 | 0.333 | 0.354 | 0.312 | 0.400 | 0.293 | 0.387 | 0.271 |
| 2AZE | AB | 3 | 0.333 | 0.404 | 0.375 | 0.394 | 0.403 | 0.400 | 0.393 |
| 2E9X | BD and ABD | 15 | 0.067 | 0.070 | 0.054 | 0.067 | 0.070 | 0.070 | 0.073 |
| 1KF6 | CD and BCD | 12 | 0.083 | 0.091 | 0.100 | 0.099 | 0.087 | 0.097 | 0.088 |
| 2QSP | AB and CD | 15 | 0.067 | 0.107 | 0.102 | 0.102 | 0.124 | 0.137 | 0.103 |
| 3FH6 | AB | 12 | 0.250 | 0.266 | 0.229 | 0.234 | 0.240 | 0.259 | 0.288 |

Table S10 gives the result. Being counts, the three new descriptors follow interface size: their Spearman correlations with the number of atom pairs, over the 35 interfaces of the nine complexes, are 0.97, 0.85 and 0.87. They also act like it. The support of the reference events rises above its value under equal weights in 4 (polar–apolar), 6 (apolar–apolar) and 5 (Tyr, Gly, Ser) of the six complexes, against 6 for size. Apolar–apolar contacts give the highest support for the strand-mediated reference interface of 1IKN. All differences are small, none alters which trees are allowed, and six complexes are too few to rank scores.

These descriptors, and affinity predictors built on them, improve the input of the model. They do not by themselves order the pathways: if the weight of an assembly were the sum of the scores of its interfaces, every assembly tree would receive the same total, because every tree forms all the interfaces (Proposition S4). A score matters only through the way it enters each joining step, and only where the network has loops (Proposition S5). The score therefore remains a declared choice of the model, and the calculation shows what follows from it (scripts in `research/pcj_gfn/composition/`).

The sensitivity analysis of Section S12 was run on the nine complexes, with the number of atom pairs as score. All interfaces of a complex come from one structure, so there is a single uncertainty $\gamma$.

| | | | reference | support | | range of the support, scores within | | direction holds |
| --- | --- | --- | --- | --- | --- | --- | --- | --- |
| complex | interfaces | loops | intermediate | equal weights | with scores | 50% | 100% | up to $\gamma$ |
| 1A0R | 2 | 0 | BG | 0.500 | 0.500 | 0.50–0.50 | 0.50–0.50 | independent of the scores |
| 1IKN | 3 | 1 | AC | 0.333 | 0.336 | 0.30–0.37 | 0.27–0.40 | 0.0 |
| 1VCB | 2 | 0 | AB | 0.500 | 0.500 | 0.50–0.50 | 0.50–0.50 | independent of the scores |
| 2AZE | 3 | 1 | AB | 0.333 | 0.385 | 0.35–0.40 | 0.27–0.40 | 0.6 |
| 2E9X | 6 | 3 | BD | 0.200 | 0.240 | 0.21–0.27 | 0.13–0.30 | 0.5 |
| | | | ABD | 0.200 | 0.190 | 0.17–0.22 | 0.13–0.29 | 0.2 |
| 1KF6 | 5 | 2 | CD | 0.250 | 0.273 | 0.24–0.31 | 0.18–0.33 | 0.3 |
| | | | BCD | 0.250 | 0.259 | 0.24–0.28 | 0.21–0.30 | 0.2 |
| 2BQ1 | 3 | 0 | EF | 0.400 | 0.400 | 0.40–0.40 | 0.40–0.40 | independent of the scores |
| | | | IJ | 0.400 | 0.400 | 0.40–0.40 | 0.40–0.40 | independent of the scores |
| 2QSP | 6 | 3 | AB | 0.200 | 0.254 | 0.21–0.29 | 0.13–0.30 | 0.6 |
| | | | CD | 0.200 | 0.253 | 0.21–0.29 | 0.13–0.30 | 0.6 |
| 3FH6 | 5 | 2 | AB | 0.250 | 0.262 | 0.23–0.30 | 0.18–0.33 | 0.1 |

In the three complexes without a loop the supports are independent of the scores, as Proposition S5 states, and the analysis confirms it with a range of zero width. In the six complexes with a loop, the last column gives the largest uncertainty at which the support of the reference intermediate stays on the same side of its value with equal weights. The direction of the weighting holds for every score within 50–60% of its declared value for 2AZE, 2QSP and the BD dimer of 2E9X, which are the firmest conclusions of the pilot, and within 20–30% for 1KF6 and the ABD trimer of 2E9X. For 3FH6 and 1IKN the supports lie close to the value with equal weights, so there the result is carried by the interface network and the scores add little. The analysis thus shows, complex by complex, how much the scores contribute to a conclusion. The thirteen analyses together take three seconds (`pilot_sensitivity.py`).

Many complexes contain several copies of one subunit. Their pathways then come in groups that differ only in which copy is used, and an experiment such as mass spectrometry cannot tell the copies apart. With the identical subunits declared (`pcjigsaw-analyse --same`; Section S12), the tool finds the symmetries of the model: colour refinement [12] proposes which subunits can be equivalent, and a search keeps the permutations that preserve the identical subunits, the kinds of interface, the binding dependencies and the competitions. Two quantities are then exact. The number of assembly trees *up to symmetry* counts once the trees that a symmetry maps onto each other, the orbits of trees studied for capsids by Bóna et al. [13]. It is obtained from the trees that each symmetry leaves unchanged, by a recursion of the same form as the count itself. The support of a *class* of equivalent subcomplexes is the share of trees that contain at least one copy.

Haemoglobin (PDB 2QSP; $\alpha$ chains A and C, $\beta$ chains B and D) has one symmetry besides the identity, which exchanges the two $\alpha\beta$ halves, and its 15 assembly trees are 9 up to symmetry. One copy at a time and with equal weights, the six pairs of chains are equally supported (0.20). By class, an $\alpha\beta$ dimer is favoured over $\alpha\alpha$ or $\beta\beta$ from the symmetry alone (0.33 against 0.20), and with the interface scores the $\alpha_1\beta_1$ dimer, the reference intermediate of this pilot, is the best supported (0.40).

| | | Equal weights | | With scores | |
|---|---|---|---|---|---|
| Class of subcomplexes | Copies | One copy | Any copy | One copy | Any copy |
| $\alpha_1\beta_1$ dimer (A+B, C+D) | 2 | 0.20 | 0.33 | 0.25 | 0.40 |
| $\alpha_1\beta_2$ dimer (A+D, B+C) | 2 | 0.20 | 0.33 | 0.22 | 0.36 |
| $\alpha\alpha$ (A+C) | 1 | 0.20 | 0.20 | 0.13 | 0.13 |
| $\beta\beta$ (B+D) | 1 | 0.20 | 0.20 | 0.14 | 0.14 |

The number of pathways falls by at most the number of symmetries, and by nearly that number once the complex is large (table below; apart from haemoglobin these are idealised networks, drawn to show the scaling). This is a constant factor. The larger change is in the supports: in a ring of seven $\alpha$ on a ring of seven $\beta$, a named $\alpha$–$\alpha$ dimer has support 0.12 and some $\alpha$–$\alpha$ dimer 0.67, and in a single ring a neighbouring pair forms on every pathway. The symmetries are those of the declared model: the network of a single ring also has reflections (14 symmetries for a ring of seven, where a ring of chiral subunits has seven rotations), and the kinds of interface can be declared to restrict them (script and results in `research/pcj_gfn/symmetry`).

| | | | | | | Dimer of neighbours | |
|---|---|---|---|---|---|---|---|
| Complex | Subunits | Symmetries | Assembly trees | Up to symmetry | Reduction | One copy | Any copy |
| Haemoglobin, $\alpha_2\beta_2$ (PDB 2QSP) | 4 | 2 | 15 | 9 | 1.7 | 0.20 | 0.33 |
| Homotetramer with three kinds of interface | 4 | 4 | 15 | 6 | 2.5 | – | – |
| Ring of 6 identical subunits | 6 | 12 | 126 | 12 | 10.5 | 0.28 | 1.00 |
| Ring of 7 | 7 | 14 | 462 | 34 | 13.6 | 0.27 | 1.00 |
| Ring of 12 | 12 | 24 | 352,716 | 14,728 | 23.9 | 0.26 | 1.00 |
| Two stacked rings of 3 | 6 | 12 | 393 | 39 | 10.1 | 0.16 | 0.72 |
| Two stacked rings of 5 | 10 | 20 | 770,840 | 38,629 | 20.0 | 0.16 | 0.89 |
| Two stacked rings of 7 | 14 | 28 | 2,220,473,864 | 79,304,900 | 28.0 | 0.15 | 0.95 |
| Ring of seven $\alpha$ on a ring of seven $\beta$ | 14 | 7 | 7,718,355,393 | 1,102,622,199 | 7.0 | 0.12 | 0.67 |

The structural pilot used the versioned PCJ exact-flow implementation, mmCIF-derived residue-contact counts and trimer/tetramer evaluation scripts. The 1A0R weighting calculation was repeated using only interfaces retained after contact filtering, yielding equal support (0.50000000) for its two allowed trees. The evaluation covers nine labelled-chain structural models and literature-based candidate intermediate queries, not the complete 15-complex dataset. The provenance of the experimental annotations is provisional. These results quantify which candidates are allowed, local weighting and structural sensitivity, rather than validated experimental assembly-order accuracy or performance directly comparable with Path-LZerD's top-order metric.

#### S7.1 Do interface scores improve the ranking of reported intermediates? A held-out test

The pilot above cannot say whether the weights add anything: its complexes have three or four chains, so an intermediate has only two to six alternatives of its size. We therefore assembled a second set that played no part in the pilot: ten complexes of 6 to 12 chains whose intermediates are reported from experiment. Six have an assembly order with experimental evidence in the benchmark of Peterson et al. [9] (set A), and four have subcomplexes observed by mass spectrometry or by disruption in solution [2] (set B; disassembly products, read as intermediates as in that study). The chain of every reported subunit was checked against the entity records of the deposited files. For 1KRA the file itself states $\gamma$ = chain A, $\beta$ = chain B, $\alpha$ = chain C. Interfaces were extracted as before (heavy atoms within 5 Å; biological assembly; atom pairs as score).

For each reported intermediate we computed its percentile among all allowed subcomplexes of the same size: the share with a lower exact support, plus half of those with the same support. Where a report names copies of one subunit, every connected set of chains with that composition was taken and the percentiles averaged. Per complex the percentiles were averaged over the reported intermediates, once with the interface scores of the main text and once with uniform tree weights. The summary is a sign test over the complexes (`research/pcj_gfn/heldout`).

| PDB | Complex | Set | Chains | Interf. | Loops | Reported intermediates | Mean percentile | | Size and closing step |
|---|---|---|---|---|---|---|---|---|---|
| | | | | | | | scores | uniform | |
| 1S5B | Cholera holotoxin | A | 6 | 10 | 5 | $B_2$, $B_3$, $AB_3$, $AB_4$ | 0.62 | 0.62 | $-0.87$ |
| 3VYT | HypC–HypD–HypE | A | 6 | 7 | 2 | HypCD, $HypE_2$, HypCD–$HypE_2$ | 0.65 | 0.65 | $-0.30$ |
| 4HI0 | UreF–UreH–UreG | A | 6 | 8 | 3 | UreFH, $UreG_2$, $UreF_2H_2$ | 0.75 | 0.42 | $-0.76$ |
| 4IGC | Bacterial RNA polymerase | A | 6 | 10 | 5 | $\alpha_2$, $\alpha_2\beta$, $\beta'\omega$, $\alpha_2\beta\beta'\omega$ | 0.77 | 0.73 | $+0.02$ |
| 3UKU | Arp2/3 | A | 7 | 11 | 5 | ARPC1–ARPC5, ARPC2–ARPC4, the five without Arp2 and ARPC3 | 0.64 | 0.59 | $-0.43$ |
| 4GWP | Mediator head module | A | 7 | 12 | 6 | Med11–17–22, with Med8 and Med6, Med18–Med20 | 0.86 | 0.83 | $-0.07$ |
| 1BXR | Carbamoyl phosphate synthetase | B | 8 | 8 | 1 | $\alpha\beta$, $\alpha_2\beta_2$, $\alpha_3\beta_3$ | 0.59 | 0.59 | $-0.87$ |
| 1KRA | Urease (*K. aerogenes*) | B | 9 | 21 | 13 | loss of one, two, three $\beta$; of an $\alpha$; $\gamma_3$; $\alpha_2$ | 0.67 | 0.74 | $-0.27$ |
| 2NS1 | AmtB–GlnK | B | 6 | 12 | 7 | $AmtB_3$, $GlnK_3$ | 0.95 | 0.80 | $-0.89$ |
| 1D09 | Aspartate transcarbamoylase | B | 12 | 18 | 7 | $C_3$, $R_2$, $C_6R_4$ | 0.95 | 0.90 | $-0.93$ |

With scores the reported intermediates ranked higher in 6 complexes, lower in 2 and the same in 2 (sign test $p = 0.29$). The mean percentile was 0.74 with scores and 0.69 with uniform weights (set A: 0.71 and 0.64; set B: 0.79 and 0.76). Of the 34 reported intermediates, scores ranked 10 higher, 9 lower and 15 the same. The scores therefore add a small improvement that is not statistically significant. Individual cases go both ways: the $UreF_2H_2$ tetramer of 4HI0 is second of eight with scores and last with uniform weights, whereas the $\gamma_3$ trimer of urease is first of 50 with uniform weights and eleventh with scores.

The following was not fixed in advance. With uniform weights the reported intermediates lie above the middle of their size-matched alternatives in nine of the ten complexes, and with scores in all ten (0.5 would be expected by chance). Most of what these experiments report is thus already contained in which pathways the interface network allows, before any weighting. The loop condition of Propositions S4 and S5 is visible in the table. In the two networks with fewest loops (1BXR and 3VYT) the scores change the rank of no reported intermediate, as in the three pilot complexes without a loop. At the other end, on 7ARC with 31 loops, the scores improved the rank of all seven known modules (Section S10).

A second hypothesis, also written down before the calculation: the subunits that come together first are bound by larger interfaces. Each interface was given a closing step, the number of chains of the smallest reported intermediate that contains both of its chains (the complete complex if none does), and the Spearman correlation between interface size and closing step was computed per complex (last column of the table; negative when early interfaces are larger). The correlation is negative in 9 of the ten held-out complexes and in 6 of the nine pilot complexes, positive in 2 and zero in 2 (all 19: sign test $p = 0.002$; median correlation $-0.35$). In cholera toxin the five interfaces of the B ring have 725–774 atom pairs and the interfaces with the A subunit 47–305. The exception is RNA polymerase, whose largest interface ($\beta$–$\beta'$) closes late. This agrees with earlier work [2, 14], from which the four complexes of set B are taken, so only set A and the pilot are independent of it.

If early interfaces are larger, a weight that favours large interfaces closed early might rank intermediates better. We gave every intermediate $S$ of a tree the weight $\exp(\lambda \sum_{e \subset S} s_e)$, with $s_e$ the size of interface $e$ divided by the mean of the complex. An interface then counts once for every intermediate that contains it, so that interfaces closed early count most, and the exact recursion applies unchanged. With $\lambda = 0.5$, 1 and 2, fixed in advance, this weighting ranked the reported intermediates of the held-out complexes lower than uniform weights did (better in 3, 2 and 2 complexes; worse in 7, 8 and 8). All three values put nearly all probability on one pathway. We then chose $\lambda$ on the nine pilot complexes alone, from 0.02 to 2. The chosen value was $\lambda = 0.02$, at a pilot mean percentile of 0.64 against 0.53. Applied once to the held-out complexes it was better in 2, worse in 6 and the same in 2 (mean percentile 0.68 against 0.69). The gain on the pilot did not carry over.

Interface size carries information about assembly, since early interfaces are larger; but turned into pathway probabilities, by either weighting, it adds little to what the network of allowed pathways already shows on complexes of this size. Nineteen complexes are few, the reports do not say which copy of a repeated subunit was observed, and interface size in a crystal is a rough stand-in for binding strength. Scores closer to binding strength, such as measured affinities or computed binding energies, can be entered as the score column of the same command.

#### S7.2 Comparison with methods that predict one assembly order

The test above asks how the reported intermediates rank among all subcomplexes. Existing methods answer another question: they predict a single order of assembly. The size rule takes it from the buried surface of the interfaces [2, 14], and Path-LZerD from docking the subunits in every order [9]. We compared PCJ with both on the complexes with known order collected by Peterson et al. [9]: 21 complexes of three to seven chains, which include the nine of the pilot and the six of set A.

Each method predicts one assembly tree, and a reported subcomplex is recovered when it is one of the subcomplexes of the tree; 52 are reported in all. When a method has several equally good trees, as with identical copies of a subunit, the score is the mean over them. When there are more such trees than a fixed limit, the mean is taken over those within the limit, and for the symmetric complexes it can then differ by a few hundredths between runs. All methods use the same interface tables (heavy atoms within 5 Å, at least three residues in contact on each chain), with the buried surface of two chains, $S(A) + S(B) - S(AB)$ [solvent-accessible surface with a 1.4 Å probe; 15], or the number of atom pairs as the size and the score of an interface. Surfaces within 2% of each other count as equal.

The *pairwise size rule* takes the interfaces in descending order of size, and each joins the subcomplexes of its two chains. The *subcomplex size rule* joins, at each step, the two subcomplexes that bury the largest surface between them. *PCJ* gives the tree of highest probability under the join weighting of the main text. *PCJ with time* gives the same under a second weighting,

$$\log w_{\text{time}}(A, B) = \frac{1}{|A \cup B| - 1} \sum_{e \in \partial(A,B)} z_e,$$

where $\partial(A, B)$ are the interfaces between the two parts and $z_e$ the standardised scores used throughout. A subcomplex of $k$ subunits is complete after $k - 1$ joins, so the divisor is the time of the join and early joins count more. There is no free parameter. Because this weight depends on the size of the subcomplex and not only on the interfaces closed, Proposition S5 does not apply to it: it separates the trees of a network without loops. The last column is a tree drawn uniformly from the allowed trees, which is what chance gives.

| | | | | | Reported subcomplexes recovered (this work) | | | | | Published* | |
|---|---|---|---|---|---|---|---|---|---|---|---|
| PDB | Complex | Chains | Loops | Reported | Pairwise size rule | Subcomplex size rule | PCJ | PCJ with time | Uniform tree | Subcomplex size rule | Path-LZerD |
| 1A0R | Transducin $\beta\gamma$–phosducin | 3 | 0 | 1 | 1 | 1 | 0.5 | 1 | 0.5 | 1/1 | 1/1 |
| 1IKN | NF-$\kappa$B–I$\kappa$B$\alpha$ | 3 | 1 | 1 | 0 | 0 | 0 | 0 | 0.3 | 0/1 | 1/1 |
| 1VCB | VHL–elongin B–elongin C | 3 | 0 | 1 | 0.5 | 0.5 | 0.5 | 1 | 0.5 | 1/1 | 1/1 |
| 2AZE | Rb–E2F1–DP1 | 3 | 1 | 1 | 1 | 1 | 1 | 1 | 0.3 | 1/1 | 1/1 |
| 2E9X | GINS | 4 | 3 | 2 | 1 | 1.3 | 1 | 1 | 0.4 | 1/2 | 0/2 |
| 1KF6 | Fumarate reductase | 4 | 2 | 2 | 1 | 1 | 1 | 1 | 0.5 | 0/2 | 1/2 |
| 2BQ1 | Ribonucleotide reductase | 4 | 0 | 2 | 1.5 | 1.5 | 0.8 | 1 | 0.8 | 2/2 | 0/2 |
| 2QSP | Haemoglobin | 4 | 3 | 2 | 2 | 2 | 2 | 2 | 0.4 | 2/2 | 2/2 |
| 3FH6 | Maltose transporter | 4 | 2 | 2 | 2 | 2 | 2 | 2 | 0.9 | 2/2 | 1/2 |
| 1S5B | Cholera holotoxin | 6 | 5 | 4 | 2 | 4 | 1.8 | 2 | 2.3 | 4/4 | 3/4 |
| 3VYT | HypC–HypD–HypE | 6 | 2 | 4 | 4 | 4 | 3.2 | 2 | 1.3 | 4/4 | 2/4 |
| 4HI0 | UreF–UreH–UreG | 6 | 3 | 4 | 2 | 0.4 | 2 | 4 | 0.8 | 1/4 | 4/4 |
| 4IGC | Bacterial RNA polymerase | 6 | 5 | 4 | 0.5 | 0 | 1 | 1 | 0.6 | 0/4 | 4/4 |
| 3UKU | Arp2/3 | 7 | 5 | 3 | 1.5 | 1 | 0.7 | 1 | 0.3 | 2/5 | 2/5 |
| 4GWP | Mediator head module | 7 | 6 | 3 | 1 | 1 | 1.3 | 1 | 0.4 | 4/5 | 0/5 |
| 1ES7 | BMP-2–receptor IA | 4 | 2 | 2 | 2 | 2 | 0 | 0 | 0.7 | 2/2 | 2/2 |
| 1GPQ | Lysozyme–inhibitor Ivy | 4 | 2 | 2 | 2 | 2 | 0 | 0 | 0.7 | 2/2 | 2/2 |
| 1HEZ | Protein L–antibody Fab | 5 | 0 | 3 | 3 | 3 | 1.3 | 3 | 1.3 | 3/3 | 3/3 |
| 1W88 | Pyruvate dehydrogenase E1 | 5 | 4 | 1 | 1 | 1 | 0.3 | 1 | 0.2 | 2/3 | 1/3 |
| 1DU3 | TRAIL–DR5 | 6 | 4 | 4 | 4 | 4 | 3.8 | 4 | 1.2 | 4/4 | 3/4 |
| 1RLB | Transthyretin–retinol-binding protein | 6 | 7 | 4 | 2 | 4 | 1.4 | 4 | 1.1 | 4/4 | 3/4 |
| Total | | | | 52 | 35 | 36.8 | 25.6 | 33 | 15.5 | 42/58 | 37/58 |
| With atom pairs | | | | 52 | 31 | 31 | 23.2 | 31 | 15.5 | | |

*Table 2 of Peterson et al. [9]: steps of the predicted pathway that are correct, as scored by its authors (58 steps; consensus of Path-LZerD with the GOAP score). Their count of steps differs from ours for three complexes, and Path-LZerD docks the subunits without the structure of the complex, a harder task than ordering the interfaces of a known structure.

With buried surface the subcomplex size rule recovers 36.8 of 52 reported subcomplexes, the pairwise rule 35, PCJ with time 33, PCJ with the weighting of the main text 25.6, and a uniform tree 15.5. PCJ with time is thus level with Path-LZerD (35–37 of 58) and a few subcomplexes below the size rule. On the four complexes without a loop, PCJ with time and the size rules recover 6 of 7, and the weighting of the main text 3.1, the value of chance, as Proposition S5 requires.

The weighting of the main text recovers fewer subcomplexes for three reasons. It does not depend on when a join is made, so it cannot prefer the same join made earlier. It takes the mean of the interfaces closed by a join, so one large interface closed together with small ones counts for less than alone. The standardised scores also span a narrow range, so that the best tree and the reported one differ by little. That weighting was designed to spread probability over pathways (Section 3.3 of the main text). The second one is designed to order them.

The weighting with time was introduced after the first run on the 21 complexes, so its result there describes and does not test. The four complexes of set B played no part in that choice. Scored in the same way on their reported subcomplexes:

| PDB | Complex | Chains | Loops | Reported | Pairwise size rule | Subcomplex size rule | PCJ | PCJ with time | Uniform tree |
|---|---|---|---|---|---|---|---|---|---|
| 1BXR | Carbamoyl phosphate synthetase | 8 | 1 | 3 | 2 | 2 | 1.0 | 3 | 1.0 |
| 1KRA | Urease (*K. aerogenes*) | 9 | 13 | 6 | 1 | 1.6 | 0.5 | 0 | 0.8 |
| 2NS1 | AmtB–GlnK | 6 | 7 | 2 | 2 | 2 | 2 | 2 | 0.1 |
| 1D09 | Aspartate transcarbamoylase | 12 | 7 | 3 | 2 | 3 | 1.6 | 2 | 0.6 |
| Total | | | | 14 | 7 | 8.6 | 5.2 | 7 | 2.6 |
| With atom pairs | | | | 14 | 7 | 8 | 5.0 | 7 | 2.6 |

The order of the methods is the same as on the 21 complexes: the subcomplex size rule first, PCJ with time level with the pairwise rule, then the weighting of the main text and chance. PCJ with time is the only method that recovers all three subcomplexes of carbamoyl phosphate synthetase, and recovers none of urease, whose reported subcomplexes lie on parallel pathways that no single tree holds.

We also tried 94 combinations of how the size of an interface enters (standardised, relative to the mean, as a rank) and how time enters (steeper and flatter divisors, the depth of the join in the tree, and one clock for the whole complex). They recover 23 to 38 of the 52, and the best form with buried surface is not the best with atom pairs, so we kept the form above. In the BMP-2 and Ivy complexes (1ES7, 1GPQ) a homodimer forms first. With time counted separately in each subcomplex, two small joins made in parallel both count as first and together outweigh the one large interface of the homodimer. Six complexes (1IKN, 4IGC, 3UKU, 4GWP, 2E9X, 1KF6) are fully recovered by no method based on interface size.

Three larger complexes with a known order were scored in the same way. The known orders were written down before the calculation. RNA polymerase II of yeast (PDB 1WCM, 12 chains) is built from three subassemblies. The Rpb3 subassembly (Rpb3, Rpb10, Rpb11, Rpb12) forms first, and the Rpb2 subassembly (Rpb2, Rpb9) joins it. The Rpb1 subassembly (Rpb1, Rpb5, Rpb6, Rpb8) joins last and gives the core. The stalk Rpb4–Rpb7 then binds to the core [16]. Six subcomplexes are reported. In the 20S proteasome the $\alpha$ ring forms first and is the template for the $\beta$ subunits, and two half-proteasomes then join. In yeast (1RYP) $\beta 2$, $\beta 3$ and $\beta 4$ are added first and $\beta 7$ last [17], and in the archaeon *Thermoplasma acidophilum* (1PMA) all $\alpha$ and all $\beta$ subunits are alike. PCJ is exact on the polymerase and on one half-proteasome of 14 chains. The complete particle of 28 chains has too many subcomplexes. Beside the reported subcomplexes, the table gives the share of triples of chains in which the two that the known order joins first are together first: one chain of each subassembly of the polymerase (known: Rpb3 with Rpb2 subassembly), and two $\alpha$ chains with one $\beta$ chain of the proteasome (known: the two $\alpha$).

| | | | Reported subcomplexes recovered | | | | | Triples in the known order (%) | | | | |
|---|---|---|---|---|---|---|---|---|---|---|---|---|
| Complex | Chains | Reported | Pairwise size rule | Subcompl. size rule | PCJ | PCJ with time | Uniform tree | Pairwise size rule | Subcompl. size rule | PCJ | PCJ with time | Uniform tree |
| RNA polymerase II | 12 | 6 | 2 | 2 | 0.1 | 1 | 0.3 | 19 | 38 | 45 | 25 | 35 |
| Half-proteasome (yeast) | 14 | 3 | 1 | 1 | 0 | 0 | 0.1 | 100 | 72 | 37 | 43 | 40 |
| Half-proteasome (archaeon) | 14 | 1 | 1 | 1 | 1 | 1 | 0 | 100 | 100 | 100 | 100 | 35 |

On the yeast half-proteasome the size rules are ahead. The $\alpha$–$\alpha$ interfaces are the largest, so a rule that takes the largest first builds the ring. Under PCJ with time the many $\alpha$–$\beta$ pairs that can form side by side all count as first, and the most probable tree is no nearer the known order than chance. On the archaeal half-proteasome every method builds the ring. The two half-proteasomes of a structure are copies of one assembly with slightly different coordinates, and the table gives one of them (chains O to 2 of the yeast particle). In the other half of the yeast particle the subcomplex size rule recovers 0.67 of the 3 reported subcomplexes and puts two $\alpha$ chains first in 68% of the triples, and the pairwise rule and PCJ with time give the same as in the table; the two archaeal halves agree (`proteasome_halves_test.py`). On the polymerase no method recovers the order of the three subassemblies: the size rules recover two of the six reported subcomplexes and PCJ with time one. With complex I, where PCJ favours the known order of the modules and the size rules give the reverse (Section S10.13), the result on large complexes is mixed: neither approach is reliably ahead. On the complete yeast proteasome the two size rules themselves disagree: the pairwise rule builds both $\alpha$ rings, and the subcomplex rule first joins $\beta$ subunits of the two halves, which the known order joins last.

In the weighting with time, a subcomplex has its own clock. We tested a weighting with one clock for the whole complex: the joins are put in one order, and the join made at step $t$ has log weight $\sum_e z_e/t$. The step is the number of chains minus the number of parts, so the weight depends only on the current set of parts, and the recursion of the main text applies with sets of parts as states, as in the sampler of Section S10.13. The most probable order was found exactly up to nine chains and by a beam search above. With buried surface it recovers 36 of the 52 reported subcomplexes of the 21 complexes (PCJ with time 33, size rule 36.8) and 8 of 14 on the four complexes (7 and 8.6), and on complex I it gives the known order of the modules in 75% of the triples. It does not build the $\alpha$ ring of the yeast proteasome (52% of triples), and with atom pairs it recovers 27 of 52 (PCJ with time 31). With the size of an interface divided by the mean size in place of the standardised score, it follows the size rule: it builds the ring on the yeast half-proteasome with atom pairs and gives the order of the size rule on complex I. How strongly size counts therefore matters more than the clock, and no single form is best on every set. The two forms used throughout, equal weights and early joins counting more, are the ones the tool carries. Scripts: `large_test.py`, `single_clock.py`.

Between a clock in every subcomplex and one clock for the whole complex we tested one clock for each module, the modules being the communities of the interface network weighted by buried surface, with the joins between modules on the clock of the whole complex. It recovers 36.5 of 52 on the 21 complexes and 6 of 14 on the four, and gives the known order of the modules of complex I in 43% of the triples: no better than the forms above. The communities themselves are informative: on complex I they are the peripheral arm (exactly the 16 chains of 7ARC), the proximal and the distal part of the membrane arm, and the carbonic anhydrase domain.

Where the order follows from function, it can be entered as evidence. In the yeast half-proteasome we declared that every $\alpha$ subunit binds before every $\beta$ subunit, since the $\alpha$ ring is the template for the $\beta$ subunits [17]. The assembly trees fall from $3.0 \times 10^{10}$ to $7.3 \times 10^6$, and the $\alpha$ ring is then on every pathway. What the rule leaves open is the order of the $\beta$ subunits. With the weighting with time, $\beta 2$, the first in experiment, is the most probable first $\beta$ subunit (0.149 against 0.143 for equal trees). The reported intermediate with $\beta 2$, $\beta 3$ and $\beta 4$ is second of the 35 possible sets of three; and $\beta7$, the last in experiment, is fifth of seven as the last. The structure thus adds little about the order of the $\beta$ subunits once the ring is in place, and the late arrival of $\beta7$ is a checkpoint of function that interface size does not show. Scripts: `module_clocks.py`, `proteasome_rule_test.py`.

For complexes of three to seven chains, the order predicted by PCJ with time agrees with experiment about as often as docking and slightly less often than the buried-surface rule. On larger complexes neither PCJ nor the size rule is reliably ahead. The three methods return different things: the size rule and Path-LZerD give one order, and PCJ gives the probability of every subcomplex and of every pathway, of which the most probable tree is one summary. Both are available from one command (`pcjigsaw-analyse --size-rule`, `--join-weight time`; Section S12). Scripts and tables: `benchmark_test.py`, `independent_test.py`, `weight_variants.py`.

#### S7.3 Descriptors of an interface beyond its size

Size is not the only property of an interface, so we asked which others go with early binding. The measures were examined on single interfaces, then as a set, and then on complexes that had no part in finding them. In the 25 complexes with reported subcomplexes (195 interfaces) each interface was given a closing step, the size of the smallest reported subcomplex that holds both of its chains, and each measure was correlated with it within every complex. A measure *beyond size* is the measure minus its straight line on the logarithm of buried surface over all interfaces. Table S11 lists the measures that rise with the size of an interface, and Table S12 the descriptors taken beyond size.

| Measure | Closes early / late (complexes) | Spearman with buried surface | Beyond size: early / late | Alone as the size: recovered of 66* |
| --- | --- | --- | --- | --- |
| Buried surface | 22 / 2 | | | 42, 45.3, 40 |
| Atom pairs within 12 Å | 23 / 2 | 0.99 | 12 / 11 | 44.8, 43.5, 45 |
| Sum of $1/d^2$ over the atom pairs | 23 / 2 | 0.99 | 12 / 10 | 45.8, 44.5, 43 |
| Atom pairs within 4 Å | 22 / 1 | 0.96 | 9 / 16 | 36.5, 38, 38 |
| Rugosity | 21 / 3 | 0.87 | 12 / 13 | 37.6, 37.2, 35 |
| Distance of the atoms from the plane | 19 / 6 | 0.87 | 13 / 11 | 36, 35.1, 34 |
| Interdigitation | 18 / 4 | 0.62 | 13 / 9 | 31.3, 31.9, 32 |
| Correlation dimension | 21 / 4 | 0.86 | 7 / 16 | 40.8, 38.6, 34 |
| Roughness of the surface | 20 / 4 | 0.80 | 11 / 12 | |
| Hydrogen bonds (number) | 20 / 2 | 0.83 | 9 / 14 | |

Table S11: **Measures that rise with the size of an interface.** *Reported subcomplexes recovered by the pairwise size rule, the subcomplex size rule and PCJ with time. Rugosity: half the buried surface over the area that the interface region (the atoms within 5 Å of the partner) covers on its least-squares plane; interdigitation: the depth over which the two chains overlap along the normal of that plane; correlation dimension: from the distances between the atoms of the region [18]; roughness: fractal dimension of the contact surface measured with probes of 1 to 4 Å [19]; hydrogen bonds: N or O atom pairs within 3.5 Å.

Every measure of the first table goes with closing early, and none does so beyond size. They are the size of the interface seen in different ways. Interfaces that close early are rough and folded into each other, since a large interface between two folded chains cannot be flat.

One by one, most of the twelve descriptors lean one way without being significant. Two pass a correction for twelve tests (the least compact chain, corrected $p = 0.005$, and the polar share at 5–10 Å, 0.007). Taken as a whole they are significant. The sum of the squares of the twelve mean correlations is 0.52, against 0.13 on average when the closing steps are shuffled (95th percentile 0.25; $p = 0.0006$). The shuffling keeps the correlations between the descriptors. In one composite, with equal weights and with the direction of each descriptor taken from the other 24 complexes, the mean correlation with the closing step is $-0.28$, negative in 15 complexes and positive in 6 ($p = 0.018$, the directions being learned again on each shuffle). Which descriptor is strongest differs from complex to complex: the apolar fraction in 7 complexes, the least compact chain in 6, the density of hydrogen bonds in 3, and five others in 1 or 2 each; within one complex a median of 67% of the descriptors lean in their general direction (17% to 92%). Binding order beyond size thus reflects several contributions whose mix changes between complexes. As tendencies: an interface that closes early is, beyond being large, apolar, between compact chains, and rich in carbon and poor in polar and charged atoms in the layer 5–10 Å behind the contact. One that closes late more often involves an extended chain and is polar in that layer. Script: `joint_descriptors_test.py`.

The number of atom pairs of the two chains within 12 Å follows buried surface closely and is a smoother measure of the same size, since it counts the atoms behind those in contact. The count was made at ten distances.

| Descriptor, beyond size | Mean correlation with the closing step | Closes early / late (complexes) | $p$ |
| --- | --- | --- | --- |
| Least compact chain | +0.35 | 5 / 17 | 0.0004 |
| Polar share of the atom pairs at 5–10 Å | +0.35 | 4 / 18 | 0.0006 |
| N/O atom pairs at 5–7 Å, per $Å^2$ | +0.28 | 6 / 17 | 0.005 |
| Apolar fraction | −0.23 | 14 / 6 | 0.02 |
| Hot-spot fraction (Trp, Tyr, Arg) | +0.18 | 8 / 14 | 0.07 |
| Hydrogen-bond density | +0.18 | 7 / 14 | 0.08 |
| N/O atom pairs within 3.5 Å, per $Å^2$ | +0.18 | 7 / 14 | 0.08 |
| Charged groups within 12 Å, per $Å^2$ | +0.16 | 8 / 13 | 0.13 |
| Roughness of the surface | +0.10 | 11 / 12 | 0.34 |
| Carbon atom pairs within 4.5 Å, per $Å^2$ | −0.09 | 10 / 12 | 0.37 |
| Uncharged fraction | −0.06 | 16 / 7 | 0.54 |
| Atom pairs within 8 Å, per $Å^2$ | +0.01 | 11 / 11 | 0.95 |

Table S12: **Descriptors taken beyond the size of an interface.** A negative correlation means that the descriptor goes with closing early. $p$: two-sided, from 5,000 shuffles of the closing steps among the interfaces of each complex. Least compact chain: the surface of a chain taken alone over that of a globular protein of its mass [20], for the less compact of the two chains.

| Recovered of 52, pairs within (Å) | 4 | 5 | 6 | 8 | 10 | 12 | 14 | 16 | 20 | 24 | Buried surface |
| --- | --- | --- | --- | --- | --- | --- | --- | --- | --- | --- | --- |
| Pairwise size rule | 29.5 | 30.8 | 33.3 | 36.5 | 38.8 | 37.8 | 36.3 | 32.8 | 33.8 | 34.3 | 35 |
| Subcomplex size rule | 31 | 30.3 | 32.7 | 35.5 | 36.5 | 35.5 | 34 | 32 | 32.4 | 30.5 | 36.7 |
| PCJ with time | 31 | 31 | 32 | 32 | 36 | 38 | 37 | 37 | 35 | 35 | 33 |

The curve is smooth: the pairs in contact (4 to 6 Å), the usual definition of an interface, recover fewest, and the count is best at 10–16 Å. With the pairs within 12 Å PCJ with time recovers 38 of the 52 reported subcomplexes of the 21 complexes, above the buried-surface rule. The four complexes of set B are unchanged (7, 8 and 7 for the three methods; 7, 8.6, 7 with buried surface). Two measures of the form of the profile that do not count pairs carry no signal (12 against 12, and 9 against 13 complexes). The gain has a simple origin. Some pairs of interfaces with different closing steps are put in opposite order by buried surface and by the count within 12 Å. Among those, the count puts the earlier interface first in all 17 (six complexes against none, sign test $p = 0.03$). Of those pairs, 13 are in two complexes, 1RLB and 4GWP. Within 4 Å the count does so in 25 pairs and buried surface in 33. The 17 pairs are near-ties in buried surface (median difference 7%), which the count separates: in the Mediator head module one early interface buries 585 $Å^2$ with 14,140 atom pairs within 12 Å, and a late one 601 $Å^2$ with 5,223. Three complexes outside the 25 test this. On complex I the subcomplex rule gives the known order of the modules in 79% of the triples with the count within 12 Å and in 25% with buried surface. In the 20S proteasome of ten species (three archaea, one bacterium, six eukaryotes), with the conserved order $\alpha$–$\alpha$ interfaces of a ring, then $\alpha$–$\beta$ and $\beta$–$\beta$ interfaces within a half, then the $\beta$–$\beta$ interfaces between the halves, the count within 12 Å is right in 344 disagreements and buried surface in 34 (8 species against none; two archaea have no disagreement), and from 14 Å in 9 or 10 species against none; within 4 to 8 Å neither is ahead. On RNA polymerase II buried surface is right in 5 disagreements and the count in 2. In the proteasome either measure alone orders the three steps only weakly (the earlier interface is the larger in 52% of the pairs by buried surface and in 54% by the count). Per $Å^2$ of buried surface, interfaces that close early have 2 to 8% more atom pairs up to 16 Å, most clearly within 8 Å (18 complexes against 7; Wilcoxon $p = 0.009$, and 0.09 after correction for the ten distances). In the proteasome this ratio changes direction with distance, so it is not a property to build on. The count is the column `atom_pairs_12` of `pcjigsaw-contacts --descriptors`. Scripts: `distance_test.py`, `distance_profile_test.py`, `early_late_distance_test.py`, `depth_stats_test.py`, `proteasome_depth_test.py`.

The pairs that hold an interface together are those within hydrogen-bond distance and in van der Waals contact, so early interfaces were expected to have more of them for a given buried surface. For hydrogen bonds this is not seen: N or O pairs within 3.5 Å are as frequent per $Å^2$ in early as in late interfaces (ratio 0.95; higher in 12 complexes and lower in 13). Used as the size of an interface, they recover 28, 31 and 30.5 of the 66 reported subcomplexes, against 42, 45.3 and 40 with buried surface. Carbon–carbon pairs within 4.5 Å are 14% more frequent per $Å^2$ in early interfaces (17 complexes against 8, $p = 0.02$). Followed shell by shell, the two classes of atom separate behind the contact: between 5 and 6 Å late interfaces have more N or O pairs (ratio early to late 0.82; 20 complexes against 5, $p = 0.001$), and between 6 and 8 Å early interfaces have more carbon pairs (1.11; 22 against 3, $p = 0.00005$); pairs of one polar and one carbon atom do not differ at any distance. The polar share of the pairs between 5 and 6 Å is lower in early interfaces in 19 complexes against 6 ($p = 0.00009$). About 55 comparisons were made. The carbon pairs at 6–8 Å and the polar share at 5–6 Å pass a correction for all of them. Salt bridges within 4 Å do not differ, and charged groups within 12 Å, of opposite or of like sign, are fewer in early interfaces (ratio about 0.7). The range of 5 to 7 Å is that of two polar atoms bridged by one water molecule, so late interfaces may be the wetter ones, a reading that the water molecules of the structures can test. The result may equally be the apolar composition of early interfaces seen at the distance where it is sharpest. Scripts: `bond_range_test.py`, `polar_range_test.py`.

The bonding itself is of one kind in all interfaces. A typical interface has 12 hydrogen bonds (N or O pairs within 3.5 Å), made by 10 residue pairs, beside 219 van der Waals contacts (other atom pairs between 3.3 and 4.5 Å): about 5 bonds per 100 contacts. The bonds are spread over the interface region as widely as the contacts are. The radius of gyration of their positions is 0.91 of that of the region, for both. Steric strain is avoided: 3 non-polar pairs per 100 contacts are closer than 3.3 Å, and 115 of the 195 interfaces have none within 3.0 Å. The restraints used in refining the structures contribute to this. This picture is common to early and late interfaces. Bonds per contact are higher in early interfaces in 13 complexes and lower in 10. Strained pairs are higher in 11 and lower in 12, and the spread of the bonds in 11 and 12. The contacts are spread more widely in early interfaces (19 complexes against 4), which follows from their size (7 against 13 beyond it). Scripts: `steric_features.py`, `steric_test.py`.

The bonds are in patches. The hydrogen bonds of an interface fall into a median of 4 patches (single linkage of their positions at 6 Å), the largest holding half of them, and 9 of the 165 interfaces with three or more bonds have them in one patch. The contacts are shared among 39 residues, of which the one that makes most accounts for 9% and the three that make most for 24%: a single substitution removes about a tenth of an interface at most, as resilience to mutation requires. Interfaces that close early are the more resilient. They have more patches of hydrogen bonds (ratio of early to late 1.30; 17 complexes against 3, $p = 0.002$), a smaller share of the contacts in the top residue (0.59; 21 complexes against 2, and rising with the closing step in all 21 complexes where it is defined) and more residues that carry the contacts (effective number 1.94; 20 against 3). Beyond size these differences are not kept (patches 5 complexes against 14, top residue 8 against 14, effective residues 10 against 9), and the effective number of residues, used as the size of an interface, recovers 43.5, 42.1 and 41 of the 66 reported subcomplexes (42, 45.3 and 40 with buried surface). In the proteasome of ten species, beyond size, early interfaces have more patches in 9 species and a larger share in the top residue in all 10. Resilience is thus the size of an interface seen from another side: a large interface is one that no single substitution breaks, which may be why the interfaces on which the rest of the assembly depends are the large ones. Scripts: `patch_features.py`, `patch_test.py`.

Can the measure of size be improved by the relief or the depth of the interface? Buried surface already follows the relief. A flat measure, the footprint of the interface region on its least-squares plane, recovers fewer reported subcomplexes (40.2, 39.4 and 40 of 66 for the pairwise rule, the subcomplex rule and PCJ with time; 42, 45.3 and 40 with buried surface). Buried surface multiplied by rugosity recovers slightly more with the size rules (44.3, 46.0 and 40). The gain is on the four complexes of set B, 9.5 and 11.0 against 7 and 8.6. A volume, the footprint times the depth of interdigitation, recovers fewer (33.5, 34.0 and 33). The atom pairs within 12 Å remain the best measure for PCJ (44.8, 43.5 and 45). Relief and depth thus refine the size of an interface at the margin. Script: `size_concept_test.py`.

Is the bonding concentrated at the centre of an interface? The residues that make most contacts are the central ones in 165 interfaces against 27 (sign test $p < 10^{-24}$), and 59% of the contacts lie within the root-mean-square radius of the interface, against 50% for contacts spread evenly over a disc. Apolar residues lie nearer the centre than the residues in contact do on average in 149 interfaces against 42, and charged residues further out in 143 against 37; hydrogen bonds lie slightly towards the rim (nearer the centre in 68 interfaces, further out in 97; $p = 0.03$). This is the apolar core and polar rim known for protein interfaces [21, 22]. It is common to early and late interfaces: no measure of position goes with the closing step beyond size (smallest $p = 0.12$).

Does the bond between two chains depend on a third? Interfaces overlap: a median of 19% of the residues of an interface also touch a third chain, more than a quarter in 72 of the 195 interfaces and none in 46. The burial is nevertheless additive. Over 277 connected triples of chains, the surface that the three bury together differs from the sum over their pairs by a median of 0.0% ($-6$% to $+13$%; by more than 5% in 8 triples), and the subcomplex size rule recovers as many reported subcomplexes with the surface that two subcomplexes really bury between them as with the sum over their interfaces (45.1 and 45.3 of 66). The sum of the interfaces closed by a join, on which the join weight of PCJ rests, is therefore a faithful account of the burial. Sharing residues with a third chain does not go with closing early or late (13 complexes against 7 beyond size, $p = 0.26$). A dependence through conformation, where one partner reshapes a chain for the next, is not visible in one finished structure. It enters PCJ as a binding dependency. Scripts: `centre_context_features.py`, `centre_context_test.py`.

Steric hindrance does order the chains during assembly: a chain that the others enclose has to arrive before they close around it. Two statements were written down before the calculation. First, in the 25 complexes, a chain that is more enclosed in the finished complex arrives earlier, its arrival step being the size of the smallest reported subcomplex that contains it. With enclosure measured as the share of the surface of a chain that the other chains cover, this holds in 15 complexes against 2 (sign test $p = 0.002$; median correlation $-0.68$). Part of it is the amount of interface that a chain has (its buried surface: 15 complexes against 3), and beyond that amount the share keeps its direction in 12 complexes against 4 ($p = 0.08$). A stricter measure, the share of directions along which the backbone of a chain can leave the complex in a straight line, is zero for 80 of the 135 chains and separates nothing (9 complexes against 5). Second, in the 20S proteasome of ten species the $\alpha$ subunits form the first ring. Within a half-proteasome they are the more enclosed in all ten species (median share 0.28, against 0.21 for $\beta$). In the complete particle the $\beta$ subunits are the more enclosed (0.34 against 0.28), because the two halves join after each is built. Enclosure thus reads the order when it is measured in the unit that assembles. Scripts: `enclosure_features.py`, `enclosure_test.py`.

Two ideas on chains that fold together were put to the structures. Two chains that cannot be pulled apart in a straight line cannot have met as two folded bodies. Twenty-five of the 195 interfaces are interlocked in this sense, in 12 of the 25 complexes. They are large (median buried surface 3,623 $\text{Å}^2$, against 1,597 for the others), and the pair is itself a reported subcomplex for 9 of the 25 (36%, against 25% of the other interfaces). The share of directions in which a pair can be separated goes with closing late in 18 complexes against 5 (sign test $p = 0.01$), which is the size of the interface again (11 against 13 beyond it), and joining the interlocked pairs first leaves the predicted order as it was (41.5, 45.3 and 37 of 66 reported subcomplexes for the pairwise rule, the subcomplex rule and PCJ with time; 42, 45.3 and 40 without). Second, if a subunit meets its partners while it is being made, its interfaces near the N-terminus are available first. The position of an interface along the chain shows no relation with the closing step (13 complexes against 11; chain by chain, 39 chains against 26, and 9 complexes against 9). Finished structures thus speak about folding together through the size of the interfaces. Support is also available for the intermediates themselves: for the nine complexes of six or seven chains, `cofold_jobs.csv` holds the exact support of 82 subcomplexes — every pair in contact, the best-supported triples and the reported subcomplexes of up to four chains — and `cofold_compare.py` reads the confidence of a structure prediction of any of them beside that support. Scripts: `cofold_features.py`, `cofold_test.py`, `cofold_jobs.py`, `cofold_compare.py`.

Two chains that both have disordered regions may fold together. Disorder was taken from the sequence, as the share of a chain in segments predicted unfolded when alone (FoldIndex [23]: $2.785\langle H \rangle - |\langle R \rangle| - 1.151 < 0$ over 51 residues, with $\langle H \rangle$ the mean hydropathy and $\langle R \rangle$ the mean net charge), and at an interface as the share of the residues in contact that lie in such segments: residues ordered in the complex and predicted disordered alone. Of the 135 chains, 51 have more than a fifth of their residues in such segments. Where an interface is made of such residues on one of its chains, it closes late (19 complexes against 5, sign test $p = 0.01$; 17 against 6 beyond size, $p = 0.03$). This is in line with the extended chains above: a chain that folds on a formed partner is added late. Where both chains have predicted disorder, the pair tends to close early once size is taken out (17 complexes against 7, $p = 0.06$; 9 against 8 as it is). This is the direction expected of two chains that fold together. Measured on the residues of the interface alone, the same is not seen (7 against 15). The interlocked pairs do not differ from the other interfaces in predicted disorder. Twelve comparisons were made and none is corrected, so the two directions, one-sided and mutual disorder, are reported as they stand. Scripts: `disorder_features.py`, `disorder_test.py`.

The tendencies above differ in strength, so the descriptors were combined with weights taken from the data and not searched. The importance of a descriptor is minus the median, over complexes, of its correlation with the closing step: positive when it goes with closing early, and larger when it does so in more complexes. From the 25 complexes: size $+0.76$, extended chain $-0.45$, hot-spot fraction $-0.21$, uncharged fraction $+0.15$, hydrogen-bond density $-0.13$, apolar fraction $+0.08$ (all but size taken beyond size); roughness had an importance of 0.00 and was left out. The score of an interface is $\exp(\sum_k \text{importance}_k \, z_k)$, with $z_k$ the descriptor standardised within the complex. To test it, each of the 25 complexes was scored with importances and size lines computed from the other 24.

| Reported subcomplexes recovered, of 66 | Pairwise size rule | Subcomplex size rule | PCJ with time |
| --- | --- | --- | --- |
| Buried surface alone | 42 | 45.3 | 40 |
| Weighted descriptors, each complex left out | 48.3 | 48.5 | 45 |
| Weighted descriptors, importances from all 25 | 48 | 47 | 45 |
| Left out: size alone, on this scale | 42 | 47.2 | 39 |
| Left out: size and extended chain | 44.8 | 45 | 45 |
| Left out: all without extended chain | 43.5 | 43.8 | 42 |
| Left out: all without hot-spot fraction | 46 | 43 | 41 |

Left out or not, the totals are the same, so the importances are stable. PCJ with time rises from 40 to 45 and is then level with the subcomplex size rule on buried surface alone. The gain comes mainly from the extended chains for PCJ, and from the extended chains and the hot-spot fraction for the size rules. For the subcomplex rule most of it is the change of scale of size (first row of the lower block). Against buried surface, the pairwise rule is better in 7 complexes and worse in 2, the subcomplex rule in 6 and 4, and PCJ with time in 5 and 3: the totals rise, but complex by complex the difference is not yet significant. On the complexes that played no part, with the importances from all 25: on complex I the subcomplex rule gives the known order of the modules in 100% of the triples (25% with buried surface) and the pairwise rule in none. On RNA polymerase II the triples in the known order rise from 19% to 62% (pairwise rule) and from 25% to 50% (PCJ with time), PCJ recovers 2 of the 6 reported subcomplexes (1 with surface) and the size rules 1 (2). On the yeast half-proteasome the subcomplex rule builds the $\alpha$ ring in all triples (72% with surface) and PCJ is unchanged. In the other half of the particle PCJ with the weighted score builds the ring as well (1 of 3 reported subcomplexes, all triples), so on this complex the result turns on small differences between two copies of one assembly (`proteasome_halves_test.py`). The choice of descriptors was guided by the same 25 complexes, so new complexes are the test. The five remaining heteromers of Marsh et al. [2] were read only after the importances had been fixed. Three are tetramers of two $\alpha$ and two $\beta$ chains (tryptophan synthase, 1WBJ; the carboxyltransferase of acetyl-CoA carboxylase, 2F9Y; anthranilate synthase, 1I7Q): every method recovers all 4 of their reported subcomplexes with either score, so they do not discriminate. The first assembly of nitrile hydratase (3QXE) holds a single $\alpha\beta$ pair and gives no order to predict. On the urease of *Helicobacter mustelae* (3QGA, 24 chains, beyond the exact calculation), whose four $\alpha_3\beta_3$ units come apart one by one, the subcomplex size rule recovers 4 of 4 reported subcomplexes with buried surface and 3 with the weighted score, and the pairwise rule 3.1 and 3. On these complexes buried surface alone does as well as the weighted score (`marsh5_test.py`). The score is available in the tool: `pcjigsaw-contacts --descriptors` writes the descriptors and the column `assembly_score`, which `pcjigsaw-analyse --score-column assembly_score` uses (Section S12). Script: `importance_weighted_test.py`. With all twelve descriptors of the second table in the score, each complex left out, the totals are 40, 44 and 37, and with the six descriptors from distances in place of the five, 40.7, 43.5 and 42: the association of the set with the order does not add to the predicted order, and the score of the tool keeps its five descriptors (`joint_descriptors_test.py`).

The weights of the descriptors can also be learned from complexes of known order. The recursion of the exact calculation was written for automatic differentiation (it reproduces $\log Z$ of the package to $10^{-14}$ on the 25 complexes), with the support of a subcomplex obtained as the derivative of $\log Z$ with respect to a bonus on that subcomplex, and the six weights of the score were fitted by maximising the support of the reported subcomplexes. With each complex read using weights learned from the other 24, the reported subcomplexes have a mean support of 0.31, against 0.27 with buried surface alone, 0.27 with the fixed importances and 0.22 with uniform trees (mean log support $-1.46$, $-1.54$, $-1.56$ and $-1.78$). The gain over buried surface is seen in 15 complexes and not in 10 (Wilcoxon $p = 0.13$), and the most probable tree recovers 35 of the 66 reported subcomplexes (40 with buried surface, 45 with the fixed importances): learning moves probability towards the reported intermediates without improving the single most probable tree. In a second version the weights depend on the surroundings of an interface, through a fixed Weisfeiler–Lehman description of the interface network that carries the descriptors, and a small network on it. With all six descriptors it does less well than the six weights alone (mean support 0.28; worse in 15 complexes and better in 8, $p = 0.02$), as 25 complexes lead one to expect. With the main classes of descriptors only, which are size, the apolar fraction and the least compact chain, the two are level. The mean support is 0.30 with the three weights and 0.30 with the context, better in 13 complexes and worse in 12. Buried surface gives 0.27, and each of the two is better in 15 complexes and worse in 10 ($p = 0.47$ and 0.25). The most probable tree recovers 40 and 39 of the 66 reported subcomplexes, against 40 with buried surface. Fewer descriptors thus remove the loss that the context brought, and the three weights, the context and buried surface are level here. Trained on the 21 complexes and read on the four of set B, the six learned weights recover 10 of the 14 reported subcomplexes (7 with buried surface), which the reading with each complex left out does not confirm (7). The learned weight is a score like any other and enters the exact calculation and the samplers unchanged. For the sampler this was checked on 7ARC, which had no part in the learning: PCJ-WLGFN was trained with the weighting with time and the score learned from the 25 complexes, the training script having been extended to that weighting (its exact teacher agrees with the package to $10^{-8}$ in $\log Z$). Over three runs of 1,500 steps the mean total variation from the exact split probabilities is 0.042–0.048 (0.56 for a split chosen at random), and $\log Z$ estimated from 2,000 sampled trees, which needs no exact answer, is 30.517–30.525 against the exact 30.519 (effective sample size 1,647–1,766). With the weighting with time and atom pairs as the score one run gives 0.042, and the weighting of the main text 0.033–0.034 (Section S10): the sampler follows the learned score as it follows any other, and the weighting with time is somewhat harder for it. For complexes beyond the exact calculation the training of the weights would take $\log Z$ and the supports from such a sampler. The learned weight is an add-on whose value will depend on more complexes of known order. Scripts: `learned_join_weight.py`; `train_recursive.py` with `--join-weight time --scores`.

The calculation, exact or sampled, runs in two regimes: without weights, where every assembly tree counts the same and the result reflects the interface network alone, and with weights taken from one descriptor of the interfaces or from an ensemble of descriptors. The difference between the two regimes is a test of the hypothesis that a descriptor carries, namely that interfaces with more of it close first. For each descriptor the exact support of the reported subcomplexes was computed in both regimes on the 25 complexes, with the weighting with time, and the mean log support was compared complex by complex. A descriptor was tested alone against no weights, and beside size against size alone. A negative difference supports the opposite hypothesis, that interfaces with more of it close last.

| | Alone, against no weights | | | Beside size, against size alone | | |
|---|---|---|---|---|---|---|
| Hypothesis: more of it closes first | Difference | Higher / lower | $p$ | Difference | Higher / lower | $p$ |
| Size (buried surface) | +0.24 | 23 / 2 | $< 0.001$ | | | |
| Atom pairs within 12 Å | +0.22 | 22 / 3 | $< 0.001$ | +0.01 | 15 / 10 | 0.75 |
| Effective number of residues in contact | +0.22 | 21 / 4 | $< 0.001$ | +0.04 | 14 / 11 | 0.34 |
| Interlocked pair | +0.11 | 18 / 7 | 0.02 | −0.08 | 10 / 15 | 0.14 |
| Apolar fraction | +0.05 | 14 / 11 | 0.37 | +0.05 | 15 / 10 | 0.30 |
| Uncharged fraction | +0.01 | 12 / 13 | 0.84 | −0.01 | 13 / 12 | 0.75 |
| Disorder in both chains | −0.01 | 8 / 9 | 0.75 | +0.01 | 13 / 12 | 0.92 |
| Hydrogen-bond density | −0.03 | 10 / 15 | 0.56 | −0.11 | 7 / 18 | 0.015 |
| Least compact chain | −0.08 | 10 / 15 | 0.13 | −0.16 | 6 / 19 | 0.0006 |
| Hot-spot fraction | −0.13 | 7 / 18 | 0.014 | −0.11 | 9 / 16 | 0.07 |
| Polar share of the atom pairs at 5–10 Å | −0.20 | 4 / 21 | 0.0003 | −0.16 | 7 / 18 | 0.002 |
| Interface residues predicted unfolded | −0.22 | 4 / 20 | 0.002 | −0.15 | 6 / 19 | 0.008 |
| Ensemble, fixed importances* | +0.25 | 22 / 3 | $< 0.001$ | +0.01 | 15 / 10 | 0.67 |
| Ensemble, learned, each complex left out* | +0.31 | 21 / 4 | $< 0.001$ | +0.08 | 15 / 10 | 0.13 |

Difference: mean over the 25 complexes of the mean log support of the reported subcomplexes, weighted regime minus reference. Higher / lower: complexes. $p$: Wilcoxon signed-rank test, two-sided, uncorrected. *Second comparison: against buried surface as the score.

Size, in each of its measures, separates the two regimes in 21 to 23 of the 25 complexes. Beside size, four hypotheses are turned into their opposites: an interface closes later when one of its chains is extended, when the layer behind the contact is polar, when the residues in contact are predicted unfolded alone, and when hydrogen bonds are dense. The first two pass a correction for the 24 tests of the table. Disorder in both chains is neutral here. The ensembles raise the support over the regime without weights more than any single descriptor (+0.25 and +0.31) and are level with buried surface. The same reading can be made on 7ARC, which is outside the 25 complexes, against the modules of complex I known from experiment. The core of the N module has a support of 0.005 without weights, second of the 621 subcomplexes of four chains. It has 0.019 with atom pairs or with buried surface under the weighting with time, and 0.021 and 0.024 with the two ensembles, first of 621 in every weighted regime. The Q module is 17th of 1,604 without weights, 7th with a single measure and 6th with either ensemble. Its core of four chains is 7th to 9th of 621 with a single measure, and 18th and 48th with the ensembles. PCJ-WLGFN works in both regimes on 7ARC: without weights its mean total variation from the exact split probabilities is 0.027 (two runs; $\log Z$ from 2,000 sampled trees 30.114 and 30.117, exact 30.120), and with the ensemble of learned weights 0.042–0.048, as above. A descriptor can thus be put to a complex as a question, with the regime without weights as the reference, by the exact calculation and, beyond its reach, by the sampler. Scripts: `descriptor_hypothesis_test.py`; `regimes_7arc.py`; `train_recursive.py --equal`.

Which ensemble works best, and what each descriptor adds to it, is the question that Shapley values answer [24]. Eight descriptors were taken as players, each with the direction found above (size, apolar fraction and uncharged fraction closing first; hot-spot fraction, hydrogen-bond density, least compact chain, polar share at 5–10 Å and residues predicted unfolded closing last). The value of an ensemble is the mean log support of the reported subcomplexes when the score of an interface is the product of its descriptors with unit weights, computed exactly for all 256 ensembles on the 25 complexes. The Shapley value of a descriptor is its gain averaged over all ensembles it can join. The full ensemble gains 0.194 over the regime without weights. Size accounts for 0.144 of it (bootstrap 95% interval 0.094 to 0.193 over complexes) and the least compact chain for 0.065 (0.008 to 0.120). The hot-spot fraction (0.027), the polar share (0.012) and the residues predicted unfolded (0.011) have intervals that include zero, and hydrogen-bond density (−0.014), the apolar fraction (−0.014) and the uncharged fraction (−0.037) take away from the ensemble. The descriptor with the largest Shapley value differs between complexes: size in 9, the hot-spot fraction in 4, the residues predicted unfolded and the least compact chain in 3 each, and the other four in 1 or 2. The best of the 256 ensembles is size with the hot-spot fraction, the least compact chain and the polar share (−1.463, against −1.568 for size alone and −1.582 for all eight). Chosen for each complex on the other 24, the best ensemble gives −1.537, higher than size alone in 14 complexes and lower in 10 (Wilcoxon $p = 0.46$). Shapley values thus separate the two descriptors that carry the gain, size and the compactness of the chains, from those that dilute it, and show that more descriptors do not make a better ensemble. The directions were found on the same complexes, so the values describe these complexes. Script: `shapley_descriptors_test.py`.

The comparison with existing methods in the main text is made on the 21 complexes of Peterson et al. [9] and their 52 reported subcomplexes, while the weighted score of Section S7.2 was reported over all 25 complexes and 66 subcomplexes. On the 21 alone, with the importances of each complex still taken from the other 24, buried surface gives 35.0 for the pairwise rule, 36.7 for the subcomplex rule and 33.0 for PCJ with time. The weighted score gives 37.5, 37.0 and 38.0. All three improve and PCJ improves most, so that with descriptors it is level with both rules rather than below them. PCJ is better in 4 complexes and worse in 2, which a sign test does not separate ($p = 0.69$), and the gain is in the totals rather than in a per-complex effect. The same protocol was run for every subset of the five descriptors. Buried surface alone gives 32.0 of the 52. The uncharged fraction alone gives 37.0, and no pair or triple does better. Four of the five give 38.0, the total of all five, so the apolar fraction adds nothing once the others are there and the set is not minimal on this benchmark. Choosing the subset is a different matter. When it is chosen on the other complexes and then applied to the held-out one, the total is 36.0, below both size rules, and the subset chosen changes from complex to complex: the uncharged fraction is in every one and the rest vary. Which descriptors matter is therefore not stable across complexes, as the single descriptors of Section S7.3 also show, and the fixed set of five is better founded than a smaller set selected from the data. Script: `descriptor_subsets_test.py`. Over the wider set of 25 complexes the two size rules gain more than PCJ (48.3 and 48.5 against 45.0 of 66), so which method leads depends on the set. Script: `weighted_benchmark21_test.py`.

Hydrogen bonding and van der Waals packing can be separated by distance class: pairs of nitrogen or oxygen atoms within 3.5 Å, against all other heavy-atom pairs within 4.5 Å. Their ratio was used first as a correction factor on the size of an interface, $\text{size}' = \text{size} \exp(cz)$ with $z$ the standardised logarithm of the ratio. For every method the grid of $c$ has its best value between $-0.1$ and $-0.2$: an interface rich in hydrogen-bond-range pairs behaves as a smaller one, so interfaces that pack close first and interfaces that hydrogen-bond close later, in the same direction as the apolar fraction and the polar share behind the contact. With $c$ chosen on the other complexes, PCJ with time recovers 36.0 of 52 and 43.0 of 66, against 33.0 and 40.0 with size alone, while the size rules do not gain (the subcomplex rule falls to 35.0 and 39.5), as a multiplicative correction changes the weight of whole pathways but only the order of a sort. Used instead as a descriptor beside the six of Section S7.2 the ratio adds nothing (38.0 of 52 and 45.0 of 66, as without it), because it carries the same information as hydrogen-bond density: the same importance of $-0.13$, Spearman $+0.815$ between them over the 195 interfaces and above $+0.8$ within 12 of the 25 complexes. The ratio is therefore the physical reading of that descriptor and not an independent one, and the ensemble remains the better route to the order. Script: `bond_ratio_test.py`.

Flexibility at an interface was measured in the same way. The residues in contact at each of the 365 interfaces of the 28 complexes were classified from the annotations of the deposited files as helix, strand or coil, coil meaning neither. Beyond size, the coil fraction goes with closing late in 15 of the 23 complexes with interfaces of different steps, and against it in 7 (median Spearman $+0.289$, $p = 0.006$ with the closing steps shuffled within each complex). There are strong exceptions in both directions: 1HEZ $-0.89$, 1BXR $-0.65$ and 1ES7 $-0.71$ against 1KF6 $+0.95$ and 2NS1 $+0.87$. The coil fraction therefore behaves like the other descriptors, as a tendency of the set rather than a rule of each complex. It is the structural counterpart of the residues predicted unfolded, which also close late (Section S7.1), and it runs against the expectation that flexible regions fold together with their partner first. The three tendencies that survive size can be put in one score without fitting anything: the interface keeps buried surface as its size, raised or lowered by how structured it is (helix plus strand minus coil) and by its share of hydrogen-bond-range pairs, each term weighted by its importance computed from the other complexes. PCJ with time then recovers 37.0 of the 52 reported subcomplexes of the benchmark and 44.0 of the 66, against 33.0 and 40.0 with buried surface alone, and close to the 38.0 and 45.0 of the ensemble of six statistical descriptors, which it reaches with two terms instead of five. The terms are not redundant: the structure term alone gives 33.0 and 41.0, the hydrogen-bond share alone 36.0 and 43.0. The two size rules gain nothing from either (33.5 and 34.5 of 52), as a multiplicative correction changes the weight of whole pathways but only the order of a sort. Added to the ensemble instead of replacing it, the coil fraction dilutes it (37.5 to 36.0 of 52), as the ratio did. Two limits hold for the composite. The directions of its terms were established on these same complexes. It therefore describes this set, and is not a prediction tested on a fresh one. On RNA polymerase II and the two half-proteasomes, which play no part in the importances, only the structure term can be read, because the hydrogen-bond counts cover the 25 complexes alone. There the composite is a wash. On RNA polymerase II, PCJ recovers 1 of 6 either way, and the share of triples in the known order rises from 0.250 to 0.500. On the yeast half-proteasome that share falls from 0.429 to 0.238. What the composite offers is therefore an interpretation rather than a better predictor: interfaces that pack, that are built of secondary structure and that hydrogen-bond little close first, and the quantities behind that sentence order assembly about as well as a statistical ensemble does. Read for design, these are the properties that would be changed to move an interface earlier or later. Two limits hold for that reading. By Proposition S5, no property of an interface orders the pathways at all unless the network has a loop. With the descriptors PCJ comes level with the size rules rather than past them, so what they give is the direction of an effect and not a quantitative rule. Scripts: `loop_features.py`, `loop_test.py`.

Size does not always separate two interfaces, and the question is what orders them when it does not. The 25 complexes give 550 pairs of interfaces that close at different steps; 31 of these pairs (6%) differ in buried surface by less than 10%, 141 by 10 to 50%, 67 by 1.5 to 2 times and 311 by more than 2 times. Each pair is one trial, the earlier of the two interfaces is to be named, and the direction of every quantity is taken from the other 24 complexes, so no complex contributes to its own prediction.

| Ordered correctly, of the pairs | within 10% | 10–50% | 1.5–2× | over 2× |
| --- | --- | --- | --- | --- |
| Buried surface | 0.226 (31) | 0.674 (141) | 0.851 (67) | 0.855 (311) |
| Apolar fraction | 0.774 (31) | 0.738 (141) | 0.851 (67) | 0.534 (311) |
| Hot-spot fraction | 0.839 (31) | 0.489 (141) | 0.642 (67) | 0.659 (311) |
| Uncharged fraction | 0.774 (31) | 0.659 (138) | 0.697 (66) | 0.569 (311) |
| Hydrogen-bond density | 0.700 (30) | 0.333 (141) | 0.266 (64) | 0.408 (306) |
| Structured (helix + strand − coil) | 0.452 (31) | 0.674 (141) | 0.672 (67) | 0.542 (308) |
| Segments of residues in contact | 0.483 (29) | 0.647 (139) | 0.818 (66) | 0.858 (310) |
| Mean length of a segment | 0.516 (31) | 0.582 (141) | 0.642 (67) | 0.627 (311) |
| Longest segment inside a helix | 0.100 (30) | 0.500 (134) | 0.820 (61) | 0.690 (258) |

The ratio of the two buried surfaces sets the column. 0.5 is a coin toss. Pairs in brackets: a pair counts when both interfaces have the quantity and their values differ.

Size orders the separated pairs well and the near ties not at all: 86% beyond twofold, 85% between 1.5 and 2 times, 67% between 10 and 50%, and 7 of 31 at the near ties, where the smaller of the two closes first in 24. There the composition of the interface takes over. The hot-spot fraction orders 26 of the 31 pairs, the apolar and uncharged fractions 24, and the hydrogen-bond density 21 of 30. Counting each complex once, the hot-spot fraction holds a majority in nine of the ten complexes in which near ties occur (sign test $p = 0.021$; resampling the complexes puts the share of pairs it orders correctly between 0.62 and 1.00). The complexes are the independent units here: two interfaces of one complex share its chains, its resolution and its reported subcomplexes, so a binomial test over the pairs ($1.9 \times 10^{-4}$ for the hot-spot fraction) does not account for that clustering. The apolar fraction holds a majority in seven complexes and the uncharged fraction in five, which the same test does not separate from chance ($p = 0.34$ and $p = 1.0$), so at near ties it is the hot-spot fraction that carries the order, as an exploratory descriptor: it names the same interface as the apolar fraction in 29 of the 31 pairs, which limits how separately the two can be read. Each of the three disagrees with the size decision in 19 of the 31 pairs, so this is not that decision in another form. The 31 near ties come from ten complexes, and 1D09 and 1RLB supply sixteen of them. Pairs of the same size whose closing steps differ are a selected set, in which a weak signal can appear inverted. The first row of the table shows that happening to buried surface. The hot-spot fraction is also largely a surrogate for apolarity here, the two naming the same interface in 29 of the 31 pairs. The segments that an interface is built of add nothing where size fails: their number follows size (0.858 beyond twofold, 0.483 at the near ties), and the mean and the longest segment, and the number of segments per residue, are at chance there. The interface with the shorter longest helical run closes first in 27 of 30 near ties, in nine complexes of nine. In 23 of those pairs it is also the smaller interface, so the signal follows size. Scripts: `segment_features.py`, `near_ties_test.py`.

The two descriptors that are significant alone were tested on the 20S proteasome of ten species, with the predictions and the size lines fixed from the 25 complexes. The polar share at 5–10 Å rises with the closing step in 7 species and falls in 3 (sign test $p = 0.34$): clearly in the three archaea (correlations 0.36, 0.50 and 0.85) and not in the bacterium or the eukaryotes ($-0.12$ to 0.18). The least compact chain goes against the prediction in all ten species (median correlation $-0.37$): the $\alpha$ subunits, which form the first ring, are the less compact chains (about 1.20 against 1.10 to 1.15 for $\beta$). An extended segment can be the last piece to fold onto a formed core, or the arm that holds a ring together, and the descriptor does not tell them apart. The descriptors are therefore reported as tendencies that vary between complexes, and the score of the tool is to be tried beside buried surface, not in its place. Script: `proteasome_descriptors_test.py`.

Earlier attempts to turn single descriptors into a rule did not hold outside the complexes that suggested them. Composition alone (apolar, hot-spot and uncharged fractions) recovers 10 to 29 of the 52 reported subcomplexes of the 21 complexes; buried surface multiplied by the apolar fraction gives 37 with the pairwise rule (35 with surface alone) and 34 with PCJ with time (33). A combination of buried surface and the three fractions with weights from a grid reaches 37.5, 36.7 and 36 when fitted on all 21, and 34.5, 31.8 and 31 when each complex is scored with weights fitted on the other twenty. A score declared without fitted weights from three tendencies, buried surface $\times \exp(z_{\text{apolar}} - z_{\text{hot spot}} - z_{\text{extended}})$, recovers 40, 39 and 35 on the 21 complexes (35, 36.7 and 33 with surface alone) and 6, 7 and 6 on the four of set B (7, 8.6, 7). On single large complexes some descriptors do better than size: on RNA polymerase II hydrogen bonds raise the triples in the known order from 38% to 75% (subcomplex rule), and on complex I the rule that takes the least compact chain first gives the known order of the modules in 94% of the triples and the apolar fraction in 96% (buried surface 25%), the interfaces of the membrane arm being apolar. Is the interface fractal? The number of atom pairs within $r$ grows nearly as a power of $r$ (median $R^2 = 0.994$ over 4–24 Å), but the exponent falls from 6.3 between 4 and 5 Å to 4.2 between 8 and 10 Å and 3.5 between 20 and 24 Å: at these scales the two chains behave as compact solids in contact, for which the exponent is 4 or less, and no range of distances has a fractal dimension of its own. The exponents do not go with closing early (9 against 13 complexes over 6–16 Å). The correlation dimension of the interface region is 2.1 to 2.6. Last, the atom pairs within 4 Å were divided by the amino acid that makes them and by class, as shares of the close contacts: of 26 shares none passes a correction for their number (smallest corrected $p = 0.45$). The strongest tendencies are contacts between two aromatic residues (closing early in 15 complexes against 4), histidine (16 against 6), phenylalanine (15 against 6) and valine (16 against 7), and, towards closing late, arginine and contacts between two polar residues (14 against 7 each). The tendency of interfaces rich in Trp, Tyr and Arg to close late thus comes from arginine. Scripts: `composition_test.py`, `combined_score_test.py`, `hbond_disorder_test.py`, `fractal_test.py`, `early_interfaces_test.py`, `declared_score_test.py`, `shape3d_test.py`, `fractal_distance_test.py`, `close_contact_test.py`.

### S8 Disassembly evidence and disassembly rules

*Supports main-text Sections 2.5 and 3.4; step 4a of Fig. 1 of the main text.*

A *disassembly rule* gives, for each partly assembled complex, the probability that each subunit dissociates next. In GFlowNet terms it is a backward policy $P_B$ (main text, Section 2.5).

#### S8.1 Construction

Take the assembled complex as the single terminal of the nucleated construction. States are sets $S$ of placed subunits (the nucleus is always present). The reverse step $S \to S \setminus \{p\}$ is allowed when $S \setminus \{p\}$ is reachable and adding $p$ to it is allowed (binding dependencies present, no competing pair, an interface with the current complex). A disassembly rule assigns probabilities to the allowed reverse steps of each state. Define $F(\text{complex}) = 1$ and, processing states by decreasing size, $F(S') = \sum_{S:\, S' = S \setminus \{p\}} F(S)\, P_B(S \to S')$, and set $P_F(S' \to S) = F(S) P_B(S \to S') / F(S')$. The proof that this construction gives Proposition S7 is in Section S14.

With one terminal of reward 1 and a fixed $P_B$, the trajectory-balance residual $\log Z + \sum_t \log P_F - \sum_t \log P_B$ equals the residual for a construction in which each binding order is its own terminal with reward $\prod_t P_B$. A fixed disassembly rule is therefore a state-local, normalised specification of a pathway reward. A per-subunit factor that is not normalised over the subunits that can leave would multiply every binding order by the same constant, as in Proposition S6. On an interface network without loops an unnormalised interface weight is likewise constant over binding orders (the nucleated analogue of Proposition S5).

#### S8.2 Disassembly evidence in eIF3

The disassembly rule uses the AlphaFold 3 median number of qualifying interface residues for each declared interface: Tif32–Prt1 195, Tif32–Nip1 206, Tif34–Tif35 84 and Prt1–Tif34 73. It is $P_B(S \to S \setminus \{p\}) \propto \exp(-\gamma\, n_p(S)/100)$, normalised over the allowed dissociations of $S$, where $n_p(S)$ is the number of interface residues between $p$ and the rest of the complex. The score is $b = n_p(S)/100$. The coefficient $\gamma$ is declared and swept, not fitted. The eIF3 state graph has 9 states, 4 of which have more than one parent.

#### S8.3 Learning disassembly rules with GFlowNets

On the 252-binding order VAMP2 seating model the nucleated state graph has 40 states, 32 of them with more than one parent. A forward policy network (two hidden layers of 64 units, one-hot input of the placed set, softmax over allowed additions) was trained with trajectory balance including the $\log P_B$ terms, a learned $\log Z$ (exact value 0), batches of 32 trajectories, 5% uniform exploration and 2,000 Adam steps, for three random seeds. Learned pathway distributions were computed exactly by enumerating all 252 binding orders.

With a learned disassembly rule (a second network of the same form, trained jointly), $|\log Z|$ reached $8 \times 10^{-8}$–$6 \times 10^{-7}$, so the terminal flow is identified, but the three runs converged to different pathway distributions ($N_{\text{eff}}$

Table S13: **eIF3 assembly pathways under disassembly rules.** Supports are probabilities that the subcomplex occurs as an intermediate; the most probable binding order is Prt1, Tif32, Nip1, Tif34, Tif35 in every row.

| Disassembly rule | $N_{\text{eff}}$ | Prt1–Tif34 | Prt1–Tif34–Tif35 | top binding order |
| --- | --- | --- | --- | --- |
| uniform binding orders (counting $P_B$) | 6.00 | 0.500 | 0.167 | 0.167 |
| uniform disassembly | 5.66 | 0.500 | 0.250 | 0.250 |
| interface, $\gamma = 0.5$ | 4.87 | 0.285 | 0.128 | 0.428 |
| interface, $\gamma = 1$ | 3.45 | 0.132 | 0.056 | 0.611 |
| interface, $\gamma = 2$ | 1.76 | 0.018 | 0.008 | 0.860 |
| interface, $\gamma = 4$ | 1.08 | 0.000 | 0.000 | 0.988 |

Table S14: **Learned forward policies against exact backward-defined pathway distributions** (three random seeds). The irregular policy assigns an independent Gaussian log-propensity ($\sigma = 1.5$) to every allowed dissociation; it is a stress test, not a biological model.

| Fixed disassembly rule | $N_{\text{eff}}$ exact | $N_{\text{eff}}$ learned | TV | $\lvert \log Z \rvert$ |
| --- | --- | --- | --- | --- |
| uniform disassembly | 194.2 | 194.2 | $1.5 \times 10^{-7}$–$6.0 \times 10^{-6}$ | $1 \times 10^{-7}$–$5 \times 10^{-7}$ |
| irregular disassembly, $\sigma = 1.5$ | 44.6 | 43.8–44.9 | 0.008–0.013 | $2 \times 10^{-4}$–$2 \times 10^{-3}$ |

208–228; pairwise total variation between runs 0.09–0.11). The disassembly rule carries biological meaning only when evidence fixes it.

#### S8.4 Trust in evidence: sensitivity, entropy and usefulness

Write the disassembly weight as $b \mapsto e^{-\gamma b}$, normalised over the allowed dissociations of a state. The score $b$ carries the biological information (here, the interface residues binding a subunit to the rest of the complex, divided by 100). The scalar $\gamma \geq 0$ sets only how strongly that information is used. We call $\gamma$ the *trust* placed in the evidence, as in the main text (it is the argument `beta` in the released code). It is dimensionless and declared, not fitted, and it is not a biological constant. At $\gamma = 0$ every allowed dissociation is equally likely, and increasing $\gamma$ makes the policy progressively less likely to break strongly anchored subunits first. The accepted model is unchanged for every $\gamma$ (Proposition S7).

Although $\gamma$ does not measure missing evidence, the sensitivity of a conclusion to $\gamma$ does indicate whether the accepted evidence determines it. For a queried subcomplex $B$ with support $S_\gamma(B)$ we report

$$\Delta_\gamma(B) = \max_{\gamma \in \mathcal{B}} S_\gamma(B) - \min_{\gamma \in \mathcal{B}} S_\gamma(B)$$

over a declared range $\mathcal{B}$. A small value means that the score is silent on $B$. A large value means that the answer depends on how strongly the score is weighted, not by itself that evidence is missing. A complementary local measure is the backward entropy $H_B(S) = -\sum_p P_B(S \to S \setminus \{p\}) \log P_B(S \to S \setminus \{p\})$, in nats: high values mark states whose reverse explanations remain comparably plausible. If two dissociations have equal scores, no value of $\gamma$ separates them, and the state is unresolved under that score. These measures are not causal claims: they show where the current score leaves alternatives unresolved, not that further evidence exists or would suffice.

Table S15: **Sensitivity of an eIF3 conclusion to the disassembly rule.** Support of the Prt1–Tif34 intermediate at each $\gamma$, its range $\Delta_\gamma$ over $\mathcal{B} = \{0, 0.5, 1, 2, 4\}$, and the flow-weighted backward entropy at $\gamma = 1$ (maximum $\ln 2 = 0.69$). The relation-count score is $b = n_C + n_P$, the accepted interfaces and binding dependency arcs between a subunit and the rest of the complex.

| Score $b$ | $\gamma = 0$ | 0.5 | 1 | 2 | 4 | $\Delta_\gamma$ | $H_B$ |
| --- | --- | --- | --- | --- | --- | --- | --- |
| interface residues | 0.500 | 0.285 | 0.132 | 0.018 | 0.000 | 0.50 | 0.53 |
| relation count | 0.500 | 0.599 | 0.700 | 0.858 | 0.978 | 0.48 | 0.61 |
| relation count, Tif34$\prec$Tif35 removed | 0.500 | 0.500 | 0.500 | 0.500 | 0.500 | 0.00 | 0.69 |

Under the interface score the Prt1–Tif34 support falls from 0.50 to 0.00 across the range ($\Delta_\gamma = 0.50$): the answer depends on how strongly the interface score is weighted. A minimal relation-count score reverses the ordering, because it treats the binding dependency Tif34$\prec$Tif35 as extra anchoring of Tif35: Nip1 then dissociates first (probability 0.73 at $\gamma = 1$, against 0.23 under the interface score), and the Prt1–Tif34 support rises to 0.98. That binding dependency is implied by the interfaces and leaves the six binding orders unchanged (Section S4). Removing it, the relation-count policy is uniform for every $\gamma$: $\Delta_\gamma = 0$ for every subcomplex and $H_B$ stays at its maximum. On an interface network without loops each dissociating subunit has exactly one interface to the rest, so an interface count cannot discriminate (the nucleated analogue of Proposition S5), and the whole signal of the count score came from a redundant relation. These measures thus behave as intended: they expose that the conclusion depends on what the score encodes. A richer score could combine contact count, binding-dependency count, interface strength and provenance terms, $b = \alpha_C C + \alpha_P P + \alpha_S S + \alpha_E E$, with $\gamma$ keeping its separate role. Only binding dependencies that are not implied by the interfaces should then contribute.

A minimal biological reading of $\gamma$ is the trust placed in the evidence summarised by $b$: $\gamma = 0$ ignores it, small $\gamma$ uses it as a hint and $\gamma \to \infty$ treats it as a rule (here, “the least anchored subunit always leaves first”). The usefulness, or influence, of that evidence for a queried subcomplex $B$ is the slope of $B$’s support, a marginal probability, as trust begins. It is

$$U(B) = \left.\frac{\mathrm{d}S_\gamma(B)}{\mathrm{d}\gamma}\right|_{\gamma=0} = -\mathrm{Cov}_0\big(\mathbf{1}_B, D\big), \qquad D(h) = \sum_t \big(b_t - \bar{b}_t\big),$$

where the covariance is over pathways at $\gamma = 0$, $b_t$ is the score of the subunit that dissociates at step $t$ of pathway $h$ and $\bar{b}_t$ is the mean score of the allowed alternatives at that step. The identity follows from differentiating $\log \prod_t P_B$ at $\gamma = 0$, and the released code checks it against finite differences. $U$ needs no choice of $\gamma$ range. Dividing $b$ by its typical spread (the root-mean-square of $b_t - \bar{b}_t$ over dissociations at $\gamma = 0$) puts $\gamma$ in units of one typical difference in evidence, so that different kinds of evidence can be compared. $U = 0$ means the evidence is useless for $B$. Its sign says which way trusting the evidence moves the answer, and the limit $S_\infty(B)$ says where the evidence leads if fully trusted.

Table S16: **Usefulness of two kinds of evidence for eIF3 questions.** Entries are $U$ (per standard deviation of the score) and $S_\infty$, the support when the evidence is treated as a rule; at $\gamma = 0$ the supports are 0.50, 0.25 and 0.50.

| Evidence $b$ | Prt1–Tif34 | Prt1–Tif34–Tif35 | Prt1–Tif32 |
| --- | --- | --- | --- |
| interface residues | -0.75 / 0.00 | -0.48 / 0.00 | +0.75 / 1.00 |
| relation count | +0.48 / 1.00 | +0.65 / 1.00 | -0.48 / 0.00 |
| relation count, Tif34$\prec$Tif35 removed | 0 / 0.50 | 0 / 0.25 | 0 / 0.50 |

Interface evidence is the more useful of the two for these questions and argues against the intermediates observed by solution disruption. The relation count is less useful, argues the other way, and its usefulness vanishes once the redundant binding dependency is removed. Calibrating $\gamma$ against observed disassembly intermediates, or expressing $b$ as an interface free energy so that $\gamma$ becomes $1/RT$ under the reversibility assumption, would turn this sensitivity into a measured quantity.

#### S8.5 Forest constructions and a learned trust parameter

A disassembly rule can also be made non-trivial by building assembly trees bottom-up from forests, merging any compatible pair of current subcomplexes, so that independent merges can occur in either order. There the terminal objects are assembly trees, each reached by several trajectories. At the optimum of trajectory balance every tree has probability $R(x)/Z$ whatever $P_B$ is, because $P_B$ distributes each tree’s flow over its own trajectories. The disassembly rule then changes only the relative timing of independent merges, never the support of a subcomplex. Learning the trust $\gamma$ jointly with the forward policy is not identified for the same reason: the loss can be satisfied for every $\gamma$, and the forward policy compensates. Our learned-$P_B$ runs show the consequence (runs agree on $Z$ but not on pathways; Section S8.3). For these reasons PCJ fixes $\gamma$, sweeps it over a declared range and reports $\Delta_\gamma$ and $U$, and uses the complex as the terminal when the disassembly rule is meant to carry biological information. We confirmed both points on an independent implementation of the forest construction with the relation-count score $b = n_C + n_P$ (`benchmark/gflownet/forest`). On the eIF3 model (14 trees, 24 trajectories), the backward probabilities of each tree’s trajectories sum to 1 at $\gamma = 0$, 1 and 4, so tree probabilities cannot depend on $\gamma$. Trained with a learned $\gamma$ from two initial values (0.69 and 3.05), the sampler reached the same tree distribution and the exact $\log Z = \ln 14$ in both runs, while $\gamma$ ended at 0.25 and 0.79 and was still drifting.

Translating a specified backward dissociation policy to assembly probabilities assumes a suitable relation between disassembly and assembly (Section S8.1). Energy-driven, cotranslational and chaperone-assisted processes can violate this assumption. The sensitivity analysis does not infer measured association rates.

**Part II. Neural samplers**

### S9 Learned GFlowNet benchmark

*Supports main-text Section 3.6; steps 4a and 4b of Fig. 1 of the main text.*

This section describes the test of Section 3.6 of the main text: a standard GFlowNet is trained to build assembly trees and its output is compared with the exact calculation (Fig. S2).

A state records the partially constructed assembly tree together with an ordered stack of unresolved subcomplexes, initialised with the full complex. At each step the most recently pushed unresolved subcomplex $S$ with $|S| \geq 2$ is popped and split into an allowed canonical pair $\{A, B\}$ (main text, Section 2.2). In such a pair $A$ contains the lowest-indexed subunit of $S$, both parts are interface-connected, at least one interface crosses the split, and $A \cup B$ is closed under binding dependencies. Both parts must also be completable ($F > 0$); $F$ is computed once from the exact recursion and used only to mask dead-end actions. Both parts are pushed in the canonical order. The process ends when only single subunits remain.

For a general GFlowNet trajectory $\tau = (s_0 \to \cdots \to x)$, trajectory balance requires

$$Z \prod_t P_F^\theta(s_{t+1} \mid s_t) = R(x) \prod_t P_B(s_t \mid s_{t+1}).$$

Here the state retains the partial tree and the split order is fixed, so every non-root state has exactly one parent and every complete assembly tree exactly one trajectory. Consequently $P_B(s_t \mid s_{t+1}) = 1$ for the unique predecessor and the loss reduces to

$$\mathcal{L}_{\mathrm{TB}} = \left(\log Z + \sum_t \log P_F^\theta(s_{t+1} \mid s_t) - \log R(x)\right)^2$$

[25]. The backward policy is therefore not omitted: it is deterministic because of the chosen state graph. Constructions with a non-trivial backward policy are analysed in Section S8.

Each allowed split of $S$ is scored by a multilayer perceptron (two hidden layers of 128 ReLU units) applied to the concatenated one-hot masks of $S$, $A$ and $B$. A softmax over the allowed splits of $S$ gives $P_F^\theta$. For the merge-local multiplicative rewards used in this benchmark the target factorises over independently resolved subcomplexes, so the policy may condition on the subcomplex being split. This locality holds for that reward class, not for arbitrary terminal rewards. $\log Z$ is a learned scalar initialised at 0.

Training used Adam with learning rate $10^{-3}$ for the network and 0.1 for $\log Z$ (0.05 in the SNARE runs); 64 trajectories per step; $\epsilon$-uniform exploration starting at $\epsilon = 0.1$ and decaying linearly to 0 over the first 70% of training; 3,000 steps for SNARE and 2,000 for the 14-subunit space. Three random seeds each.

The rewards were equal weights, and a synthetic irregular reward in which each allowed merge $(A, B)$ receives an independent log-potential drawn from $\mathcal{N}(0, 1.5^2)$ by a generator seeded with $(A, B)$. The irregular reward is a stress test with no biological interpretation. We also confirmed exactly that, on the basic SNARE space, an edge-additive potential, a potential equal to the number of interfaces closed per merge, and its logarithm all give a uniform distribution (main text, Section 3.3).

The synthetic 14-subunit model is a random spanning tree on 14 subunits plus random extra interfaces up to 22, and four binding dependencies oriented along a random order of a random subset of the interfaces (generator seed 7). Its modular space contains 357,454,744 trees over 2,199 reachable subcomplexes and 25,873 allowed splits.

For SNARE, every tree is replayed under the learned policy, giving the learned distribution $q$ exactly ($\sum q = 1$ to machine precision). We report total variation, $\mathrm{KL}(p \,\|\, q)$, $N_{\mathrm{eff}}$ and subcomplex supports against the exact $p$. For the 14-subunit space, $\log Z$ and the support of each interface pair are computed exactly by the flow recursion; $\mathrm{KL}(q \,\|\, p)$ is estimated from 10,000 learned samples using exact $\log p = \log R - \log Z$, and supports are estimated from the same samples. An exact sampler driven by $P_F$ with the same number of samples gives the sampling-noise baseline (mean absolute support error 0.002 for equal weights, 0.001 for the irregular reward).

On the 14-subunit space under the irregular reward, at the standard training budget, $\log Z$ was 1.8–1.9 nats below the exact value (a six- to seven-fold difference in the total weight of all pathways), $\mathrm{KL}(q \,\|\, p)$ was 1.77–1.86 nats and individual supports were off by up to 0.54, consistently across three random seeds. On the SNARE space under the irregular reward the learned sampler reached a total variation of 0.006–0.015 (at most 1.5% of the probability misplaced), $\mathrm{KL}(p \,\|\, q) \leq 0.001$ nats and $N_{\mathrm{eff}} = 23.1$ (exact 23.2). On the 14-subunit space with equal weights, $\mathrm{KL}(q \,\|\, p)$ was 0.014–0.020 nats. In the extended irregular runs (five times more training, three times more exploration) $\log Z$ was 0.49–0.76 nats below the exact value, $\mathrm{KL}(q \,\|\, p)$ was 0.54–0.65 nats and the largest support error was 0.15–0.19. The network is a two-layer perceptron over one-hot encodings of the subcomplex and its two parts; disallowed and dead-end splits are masked, and only the forward policy and $\log Z$ are learned, so any error comes from them.

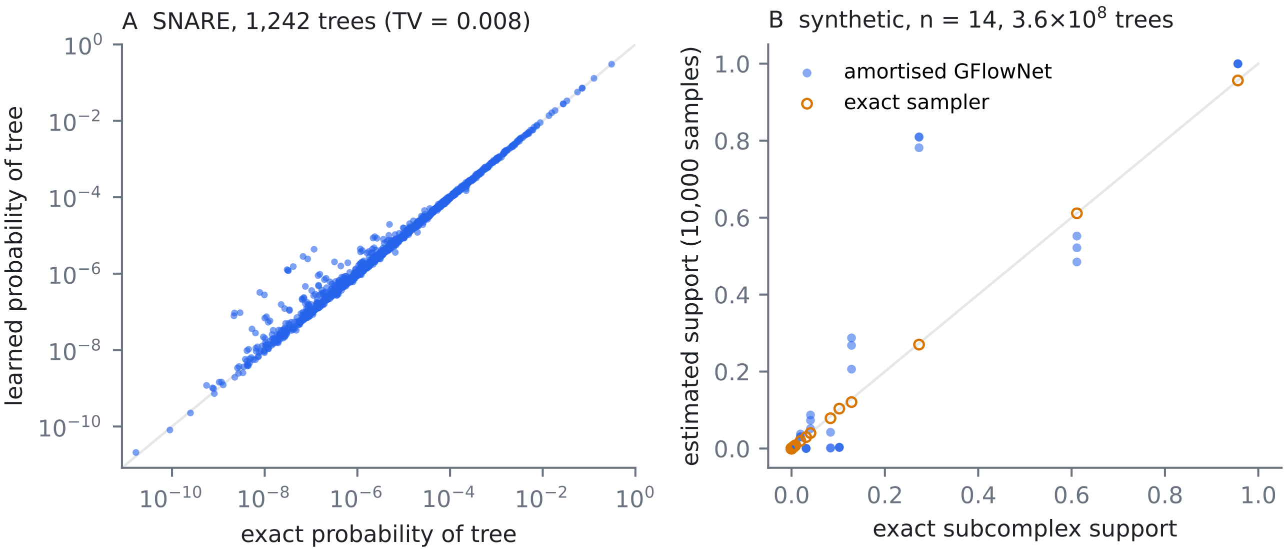


Figure S2: **Learned GFlowNet samplers against the exact calculation** (main text, Section 3.6). (A) Basic SNARE model, all 1,242 assembly trees, with a synthetic irregular reward: exact against learned probability for each tree (one of three runs). (B) Synthetic 14-subunit space ($3.6 \times 10^8$ trees) with the same type of reward: support of the subcomplex formed by each of the 22 interfacing pairs estimated from 10,000 samples of the learned sampler (three runs) and of an exact sampler, against the exact support from the flow. Under the same training budget the learned sampler is accurate on the small space and with equal weights (not shown), and on the large irregular space it departs from the exact distribution, with individual supports differing by up to 0.54.

The benchmark (an independent explicit modular-tree enumerator used to cross-check the released engine, the environment, training and evaluation scripts, and the figure script) accompanies the release.

### S10 Neural GFlowNets tested against exact answers on 7ARC, and the complete complex I

*Supports main-text Sections 2.9 and 3.7; step 4b of Fig. 1 of the main text.*

This section is the neural half of the design described in the Overview: the exact, classical calculation is used here as the reference against which neural networks are tested. It describes the neural sampler of the main text (Sections 2.9 and 3.7), how it is trained, and how it compares with the exact calculation on a real 16-chain complex. A second contribution of the section is the comparison itself: because the exact answer is known at every one of the 30,784 states of 7ARC, graph-network samplers can be compared with each other and with the truth, not only with each other. Three small graph networks of the same size are compared under four training methods (flow matching, trajectory balance, detailed balance and distillation), together with controls that use no network, ablations of PCJ-GFN, and a run at equal computing time. Every experiment was run twice, on random seeds 19–21 and, after an audit of code and data, again from the released contact table on seeds 22–24; ranges below are over all six seeds unless stated. PCJ-GFN, the one presented in the main text, follows the recursion of the exact calculation. The other two score a split directly: the *pooled scorer* has the architecture of PCJ-HGTFlow (`research/hgtflow`), and the *flat scorer* is a plain graph network built as a control. The training and evaluation scripts for everything below are in `research/pcj_gfn/neural/`.

GFlowNets have been used elsewhere in this area, and what that work does is a different task. Oyelade and Wang [26] train a GFlowNet to build a small molecule fragment by fragment against an embedding of a receptor protein, rewarded by a docking score together with drug-likeness and synthetic accessibility, and test it on the Docking Benchmark 5 set of complexes. What is generated there is a ligand, and the trajectory is the order in which its fragments are added. Here what is generated is the assembly of a complex from its own subunits, and the trajectory is the order in which they join. That work describes the receptor with a geometric vector perceptron network and uses no Weisfeiler–Lehman refinement, and its samples are judged by the reward they reach, there being no exact distribution to compare them with.

A reader unfamiliar with GFlowNets may find it useful to keep three things apart before the details. (i) *Direct training on 7ARC.* A network is trained as a GFlowNet on the 7ARC network itself, from the weights alone. It never sees an exact value. This asks whether training recovers the exact distribution. It does not test generalisation. (ii) *Distillation.* A network is fitted to exact answers on small synthetic networks and then applied to 7ARC, which it has never seen. Only this tests transfer to an unseen graph, and it is tested on one structure. (iii) *Evaluation.* In both cases the exact calculation on 7ARC is used only afterwards, to measure how close the network's probabilities are to the exact ones.

#### S10.1 The three networks

All three build an assembly tree top-down, as the exact calculation does: at each step a subcomplex $S$ is split into two connected parts $A$ and $B$, and the same network is applied again to each part. All use the same encoder: two layers of graph attention (four heads, 32 dimensions), with attention biased towards subunits that share an interface.

The exact calculation rests on the recursion $Z(S) = \sum_{(A,B)} w(A,B)\, Z(A)\, Z(B)$, where the sum runs over the legal splits of $S$, $w(A,B)$ is the weight of joining $A$ and $B$, and $Z$ of a single subunit is 1. The exact probability of a split is $w(A,B)Z(A)Z(B)/Z(S)$. PCJ-GFN learns one quantity, $\log F_\theta(S)$, as a stand-in for $\log Z(S)$. The encoder is run on the subcomplex alone: subunits and interfaces outside $S$ are not seen, and each subunit is described by its number of interfaces within $S$ and their summed score. Four numbers describe $S$: the logarithm of its size, its interfaces and its independent loops per subunit, and its mean interface score. They join the mean and the maximum of the subunit representations, and go through a two-layer network. Its output is multiplied by $|S| - 1$, so that $\log F_\theta$ of a single subunit is exactly 0. A split is scored by $\log w(A,B) + \log F_\theta(A) + \log F_\theta(B)$, and a softmax over the legal splits of $S$ gives the policy. The policy has no parameters of its own. The network has 17,665 parameters.

In the pooled scorer, each subunit is described by its number of interfaces, their summed score, and whether it belongs to $S$. The encoder is run once on the whole complex with $S$ marked. A split is scored by a two-layer network from the averaged representations of $S$, of $A$ and of $B$, with five numbers describing the split (the sizes of the two parts, and the number, mean score and absolute mean score of the interfaces between them). It has 17,345 parameters.

In the flat scorer, the split is written into the node features, as two flags saying whether a subunit is in $A$ or in $B$. The encoder is run once for every candidate split. The split is then scored from a single average over all subunits and the same five numbers. It has 17,317 parameters and no separate representation of $S$, $A$ or $B$.

#### S10.2 Training

Flow matching on subcomplexes, used for PCJ-GFN, is training as a GFlowNet, from the weights alone. Trees are sampled top-down with the current policy. At every subcomplex $S$ visited, the loss is

$$\Bigl(\log F_\theta(S) - \log \sum_{(A,B)} w(A,B) F_\theta(A) F_\theta(B)\Bigr)^2,$$

with the sum over all legal splits of $S$: the flow into a subcomplex must equal the flow through its splits. When the loss is zero everywhere, $F_\theta = Z$ and the policy is the exact one. The estimate of $\log Z$ is $\log F_\theta$ of the full complex. We used Adam (learning rate $10^{-3}$), 1,500 steps of four trees, gradient clipping at 2, and $\epsilon$-uniform exploration decaying linearly from 0.1 to 0 over the first 70% of training. No exact quantity enters the training. Each step encodes 10,000 to 20,000 subcomplexes, and one run takes 84–102 minutes on one CPU core.

For trajectory balance (pooled scorer), as in Section S9, each tree has a single construction path, so the backward policy is deterministic and the loss for a sampled tree $x$ is $\bigl(\log Z + \sum_t \log P_F^\theta - \log R(x)\bigr)^2$, with $\log Z$ a learned scalar (learning rate 0.1, initialised at 0). We used 2,000 steps of eight trees and otherwise the settings above. One run takes 10 to 14 minutes. One further run used 14,000 steps (93 minutes), to match the computing time of PCJ-GFN.

For detailed balance (pooled and flat scorers), a small head predicts $\log F_\theta(S)$, and the loss over the steps of sampled trees is $\bigl(\log F_\theta(S) + \log P_F^\theta(A,B \mid S) - \log F_\theta(A) - \log F_\theta(B) - \log w(A,B)\bigr)^2$. Unlike in PCJ-GFN, the policy is a separate scorer and only the sampled split enters the loss. The pooled scorer was trained with 2,000 steps of eight trees. The flat scorer, whose steps cost several times more, with 600 steps of four trees.

The second protocol is distillation from the exact calculation. A network is fitted to exact answers on synthetic interface networks. It is then applied, without further training, to a complex it has not seen. This is not GFlowNet training. It needs the exact calculation as a teacher. The two scorers are fitted to the exact probabilities of the next step, under two protocols. The *smaller* protocol uses 16 networks of six to eight subunits, 192 gradient steps, three states per step. The *larger* protocol uses 96 networks of six to fourteen subunits and 3,000 steps of six states, drawn evenly across subcomplex sizes. PCJ-GFN is fitted to the exact $\log Z(S)$ under the larger protocol (3,000 steps of 64 subcomplexes; squared error per joining step). The synthetic networks come from the released generator, and 7ARC, with 16 chains, is larger than anything in the training sets.

#### S10.3 The 7ARC interface network

We extracted chain-level candidate contacts from the deposited mmCIF coordinates of PDB 7ARC, the peripheral arm of *Polytomella* mitochondrial complex I, not the full complex. The 16 resolved chains are B (PSST), C (ND9), D (ND7), E (24 kDa), F (51 kDa), G (75 kDa), I (TYKY), P (39 kDa), Q (18 kDa), R (13 kDa), S (B8), U (SDAP2), V (B13), W (B14), q (B17.2), and r (B14.5a). Candidate interfaces require heavy atoms in different protein chains to lie within 5 Å, and at least three distinct contacting residues on *each* side; cofactors and ligands are omitted from this protein-only graph. The resulting network has 46 candidate edges and remains connected. Repeating the extraction at 4 and 6 Å gives 44 and 48 edges, both connected. These contacts reflect proximity in the deposited final structure: they do not demonstrate intermediate stability, binding order, free energy or assembly kinetics.

Table S17: Largest candidate interfaces in 7ARC at the 5 Å heavy-atom cutoff. Counts are atom pairs, not independently verified binding energies.

| Chains | Protein pair | Atom pairs | Contact residues |
| --- | --- | ---: | ---: |
| C–D | ND9 / ND7 | 1610 | 73 / 61 |
| E–F | 24 kDa / 51 kDa | 1599 | 68 / 92 |
| D–I | ND7 / TYKY | 1023 | 58 / 51 |
| C–V | ND9 / B13 | 1021 | 41 / 48 |
| C–Q | ND9 / 18 kDa | 994 | 48 / 56 |
| G–Q | 75 kDa / 18 kDa | 847 | 55 / 42 |

#### S10.4 The exact calculation on 7ARC

With interfaces only and modular assembly, the 5 Å network (16 chains, 46 interfaces, 31 independent loops) has 30,846 possible subcomplexes and $1.205 \times 10^{13}$ assembly trees. The full complex can be split in 4,801 ways, the largest number for any state. The count and all step probabilities take about 6 s in a single-threaded Python script (`exact_7arc.py`). The exact teacher shipped in the release (`ExactMerger`) gives the same weighted total (log partition function 30.9458, agreement to $10^{-7}$) in about a minute. The weights are those of the released 7ARC analysis: a join is scored by the mean standardised log atom-pair count of the interfaces it closes (clipped to $\pm 1.5$) times the logarithm of one plus their number.

At the full complex the exact calculation puts 83% of the probability on the 14 splits that detach a single chain, and 91% on splits whose smaller part has one or two chains, because the number of trees under a part grows very fast with its size. Most of the 4,801 legal splits are balanced, so uniform selection gives those two groups 0.3% and 1.0%. A sampler has to learn this counting term to be right at large subcomplexes.

#### S10.5 Results on 7ARC

Every model was compared with the exact step probabilities at each of the 30,784 states that offer a choice, over all 2,492,275 legal splits and without a shortlist. Six random seeds were run for each row unless stated; ranges are over seeds.

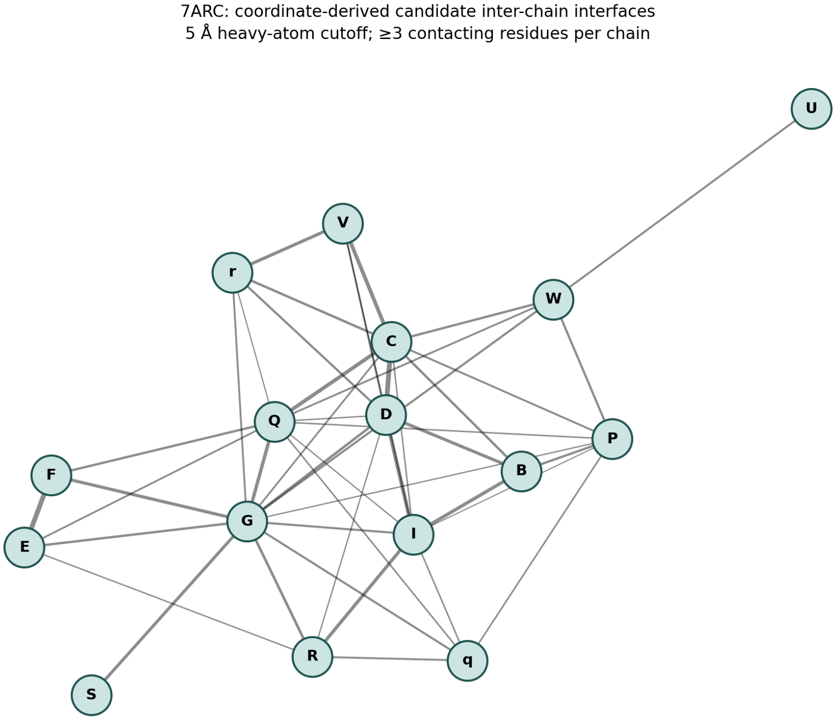


Figure S3: Coordinate-derived 16-chain interface network of 7ARC. Edges are structural candidate interfaces at the 5 Å cutoff, not direct evidence of temporal assembly.

| Model and training | Mean TV | TV, full | Tree div. | $\log Z$ error | ESS (%) |
| --- | ---: | ---: | ---: | ---: | ---: |
| Uniform selection | 0.553 | 0.920 | 21.1 | $-2.6$ | $< 0.1$ |
| *Trained as a GFlowNet on 7ARC, without exact answers* | | | | | |
| PCJ-GFN, flow matching on subcomplexes | 0.029–0.031 | 0.020–0.026 | 0.02–0.03 | $-0.40$ to $+0.12$ | 94–95 |
| Pooled scorer, trajectory balance | 0.132–0.151 | 0.123–0.155 | 0.79–0.91 | $-0.92$ to $-0.73$ | 11–18 |
| Pooled scorer, trajectory balance, computing time of PCJ-GFN[‡] | 0.080 | 0.098 | 0.34 | $-0.41$ | 48 |
| Pooled scorer, detailed balance | 0.174–0.192 | 0.111–0.145 | 1.19–1.37 | $-1.62$ to $-0.91$ | 5–6 |
| Flat scorer, detailed balance[†] | 0.174–0.202 | 0.151–0.206 | 1.16–1.51 | $-2.67$ to $-1.11$ | 4–9 |
| *Distilled from exact answers on synthetic networks, then applied to 7ARC* | | | | | |
| PCJ-GFN, 6–14 subunits | 0.042–0.059 | 0.087–0.164 | 0.11–0.24 | $-1.46$ to $-0.38$ | 62–81 |
| Pooled scorer, 6–14 subunits | 0.104–0.150 | 0.140–0.313 | 0.60–1.51 | | 4–32 |
| Flat scorer, 6–14 subunits | 0.065–0.108 | 0.085–0.167 | 0.24–0.64 | | 30–63 |
| Pooled scorer, 6–8 subunits (smaller protocol) | 0.415–0.482 | 0.902–0.913 | 14.0–16.6 | | $< 0.1$ |
| Flat scorer, 6–8 subunits (smaller protocol) | 0.369–0.432 | 0.759–0.844 | 7.5–11.0 | | $< 0.1$ |

Mean TV: total variation between the model's and the exact probabilities of the next step, averaged over states (0 is perfect). TV, full: the same at the full complex. Tree div.: Kullback–Leibler divergence, in nats, from the exact distribution over complete trees to the model's, computed exactly. $\log Z$ error: the model's own estimate of the log total weight minus the exact value, 30.95. For uniform selection, the importance-sampling estimate. ESS: effective sample size of the importance weights $R(x)/q(x)$ as a percentage of the trees drawn, in the limit of many trees, computed exactly by a recursion over subcomplexes (see below). [†]Smaller training budget; see Training. [‡]One seed, 14,000 steps. The three models of the pooled scorer supplied with the release, evaluated in the same way, give a mean TV of 0.483–0.495, 0.914–0.915 at the full complex and a tree divergence of 16.8–17.4 nats.

Trained on 7ARC with no exact answers, PCJ-GFN brings the mean total variation from 0.55 (uniform selection) to 0.029–0.031 and the divergence between tree distributions from 21 nats to 0.02–0.03, in six runs. At the full complex it puts 0.83 of the probability on single-chain splits, where the exact value is 0.83. Its own $\log Z$ is between 0.40 nats below and 0.12 above the exact value, and the effective sample size is 94–95%. With importance weights, 2,000 of its trees estimate $\log Z$ to within 0.002–0.011 nats. The probabilities of intermediates follow: over all 30,846 subcomplexes the largest error in the probability that a subcomplex appears during assembly is 0.005–0.008, and 18 to 20 of the 20 most probable pairs of chains are recovered.

The second set of seeds reproduces the first for every row (for PCJ-GFN, 0.030–0.031 against 0.029–0.030; for the pooled scorer by trajectory balance, 0.144–0.151 against 0.132–0.148). Three runs repeated with the same seed (one distilled PCJ-GFN, one distilled pooled scorer, one trajectory-balance run) gave identical numbers.

#### S10.6 What the test on 7ARC measures: controls without a network

The exact probability of a split is $w(A, B)Z(A)Z(B)/Z(S)$. To see which part of it a sampler must get right on 7ARC, we evaluated policies that use no network.

| Policy: a split is chosen in proportion to | Mean TV | TV, full | Tree div. | ESS (%) |
| --- | ---: | ---: | ---: | ---: |
| 1 (uniform selection) | 0.553 | 0.920 | 21.1 | $< 0.1$ |
| the weight of the join, $w(A, B)$ | 0.561 | 0.929 | 22.5 | $< 0.1$ |
| $w(A, B)$ times the number of binary trees on $\lvert A \rvert$ and on $\lvert B \rvert$ leaves, $(2k - 3)!!$ | 0.286 | 0.346 | 3.31 | 0.2 |
| $w(A, B)$ times the best function of the sizes of $A$ and $B$ (mean exact $\log Z$ by size) | 0.285 | 0.351 | 3.25 | 0.2 |
| the exact numbers of trees of $A$ and of $B$, weights ignored | 0.053 | 0.082 | 0.31 | 55 |
| $w(A, B)$ times the exact numbers of trees of $A$ and of $B$ | 0.254 | 0.312 | 2.74 | 0.8 |

Three things follow. First, on 7ARC with these weights the answer is mostly a count: a policy that knows how many trees each part has, and ignores every weight, is already at 0.053 and 0.31 nats. The weights add little to $\log Z$ (30.95, against 30.12 for the logarithm of the number of trees), because the standardised scores have mean zero. Second, the count is not a function of size: no function of the sizes of the parts does better than 0.285, so the interface network of each part matters. Third, the weights cannot be added one join at a time: multiplying the counts by the weight of the join alone moves the policy away from the exact one (0.254), because the weights inside the parts, which nearly cancel that of the join, are left out. PCJ-GFN trained as a GFlowNet does better than the count alone (0.02–0.03 nats against 0.31), so it has learned the weights as well; distilled PCJ-GFN (0.11–0.24 nats) is close to the count alone.

We repeated the test with every interface score multiplied by three, so that the weight $w$ of each join becomes $w^3$ and differences between joins count three times as much on the logarithmic scale ($\log Z = 34.31$). Multiplying each weight by a constant would not do: every tree has 15 joins and would gain the same factor. The count alone then gives a mean TV of 0.155, a tree divergence of 2.35 nats and an effective sample size of 2%. PCJ-GFN, trained as a GFlowNet on these weights (one seed), gives 0.070, 0.15 nats and 75%, with $\log Z$ 0.36 nats high and an importance-weighted estimate within 0.002. It therefore learns the weights when they count, but less accurately than at the original weights. The distilled networks, applied to the tripled scores without retraining, give 0.159–0.194 and 1.3–2.2 nats, close to the count: as distilled here, PCJ-GFN does not extrapolate to weights stronger than those it was fitted on.

#### S10.7 What in PCJ-GFN does the work: ablations and equal computing time

| Model (flow matching on 7ARC, seed 22) | Mean TV | Tree divergence | ESS (%) | Minutes |
| --- | ---: | ---: | ---: | ---: |
| PCJ-GFN | 0.031 | 0.03 | 94 | 100 |
| PCJ-WLGFN: fixed Weisfeiler–Lehman features in place of the encoder | 0.034 | 0.04 | 92 | 18 |
| PCJ-GFN without the graph encoder (four numbers per subcomplex) | 0.051 | 0.12 | 79 | 4 |
| PCJ-GFN from the size of the subcomplex only | 0.284 | 3.29 | 0.2 | 4 |
| Pooled scorer, trajectory balance, 2,000 steps | 0.149 | 0.84 | 18 | 12 |
| Pooled scorer, trajectory balance, 14,000 steps | 0.080 | 0.34 | 48 | 93 |
| *Scores tripled ($w \to w^3$):* PCJ-GFN | 0.070 | 0.15 | 75 | 102 |
| *Scores tripled ($w \to w^3$):* PCJ-WLGFN | 0.102 | 0.30 | 54 | 18 |
| *Scores tripled ($w \to w^3$):* PCJ-GFN without the graph encoder | 0.105 | 0.43 | 42 | 4 |

In the ablation without the encoder, $\log F_\theta(S)$ is computed from four numbers only: the logarithm of the size of $S$, its interfaces per subunit, its independent loops per subunit, and its mean interface score. Distilled, the same ablations give 0.055–0.061 without the encoder (0.042–0.059 with it) and 0.286–0.287 from size alone (three seeds each).

With the encoder removed, PCJ-GFN is a two-layer network on four numbers, trained in four minutes, and it still reaches 0.051 and 0.12 nats. That is better than the pooled scorer with its graph encoder after 93 minutes (0.080 and 0.34 nats). The reason is in what is learned. PCJ-GFN learns one number per subcomplex and places it in the exact recursion, so the same estimate serves every split in which the subcomplex appears and the policy needs no parameters. The scorers must learn the product $Z(A)Z(B)$ for every pair of parts. From the size alone the recursion is not enough (0.284): the number of interfaces and of loops must be known.

Under flow training the encoder takes the tree divergence from 0.12 to 0.03 nats at the original weights and from 0.43 to 0.15 with the scores tripled, at 25 times the computing time. In distillation it adds little. These ablations were run on one seed under flow training. Two further seeds of the four-number model gave 0.050 and 0.052. The comparison shows that graph attention improves the result. The next paragraph shows that a fixed description of the arrangement of the scores recovers most of this gain.

What the encoder adds is how the interfaces and their scores are arranged within the subcomplex. Weisfeiler–Lehman refinement [12] describes this arrangement without any learning. Each subunit starts from two numbers, its number of interfaces and their summed score inside the subcomplex. In each of three rounds it appends what its neighbours carry: the average of its own values and their mean, and their mean weighted by the interface scores. The subcomplex is then described by the mean, the maximum and the spread of every value over its subunits, 90 numbers in all, which do not depend on the order or the names of the subunits. A two-layer network on these and the four summary numbers (12,289 parameters) gives $\log F_\theta(S)$, which enters the recursion as before. This is the only part that is trained (`train_recursive.py` --ablate wl). We call this version PCJ-WLGFN, a Weisfeiler–Lehman-based GFlowNet.

On 7ARC, three seeds of PCJ-WLGFN gave a mean total variation of 0.033–0.034, a tree divergence of 0.03–0.04 nats and an effective sample size of 92–93%, after 18 minutes of training. Doubling the budget to 3,000 steps, 39 minutes a run, gives 0.026–0.028 over the same three seeds, a tree divergence of 0.020–0.025 nats and an effective sample size of 95–96%: the loss had not plateaued at 1,500 steps, so the figures above are conservative rather than wrong, and the fixed description is then at least as accurate as the learned encoder at under half its cost. The same doubling gives 0.0234–0.0238 without weights (0.027 at 1,500 steps) and 0.034–0.041 with the weighting in which early joins count more and the learned score (0.042–0.048). Because the policy scores a split by $\log w(A, B) + \log F(A) + \log F(B)$, it depends on differences of $\log F$ while runs differ most in the level; averaging $\log F$ over the three seeds, which needs no further training, is therefore the natural combination and is better than any single run: 0.0257 with atom pairs, 0.0232 without weights and 0.0338 with the weighting with time, with the error in $\log Z$ falling where the seeds agree. An ensemble is only as good as its members: under the weighting with time the two better seeds give 0.0332 and all three 0.0338. Two larger fixed descriptions were tried and both are worse. A richer refinement – four rounds instead of three, a third channel, sums beside means and a deeper head, 83,314 parameters against 29,954 – gives 0.068 without weights and 0.056 with the weighting with time, so the published description is not improved by enlarging it. Taking the base of the recursion exactly for subcomplexes of four subunits or fewer, which is cheap at that size, gives 0.036 and 0.048: the error below the boundary becomes zero and the error just above it grows, because a fixed base leaves a seam in a function whose differences are what the policy uses. Scripts: `train_recursive.py` with `--steps 3000`, `--ablate wl2` and `--exact-base`; `ensemble_eval.py`. The learned encoder gives 0.029–0.031 after about 100 minutes, and the four numbers alone 0.050–0.052 after four. Most of what the encoder contributes is therefore recovered at under a fifth of its training time. With the scores tripled the fixed features improve the tree divergence and the effective sample size over the four numbers (0.30 against 0.43 nats; 54% against 42%) but hardly the total variation (0.102 against 0.105), and the learned encoder stays ahead (0.070, 0.15 nats, 75%): when the scores dominate, a learned description is worth its cost.

On six synthetic networks of the benchmark of Section S13, each model was trained for the same 15 minutes (table below; mean total variation, one seed). The fixed features are about two to five times more accurate than the four numbers on five of the six networks, and more accurate than the learned encoder on four. The reason is that in the same time the encoder completes far fewer training steps: 311 against 1,789 on the 16-subunit network of medium density. On the densest network of 16 subunits, where even the fixed features complete only 464 steps, the four numbers are the most accurate.

| Synthetic network | PCJ-GFN (learned encoder) | PCJ-WLGFN | Four numbers |
| --- | --- | --- | --- |
| 12 subunits, sparse | 0.006 | 0.012 | 0.051 |
| 12 subunits, medium | 0.028 | 0.021 | 0.044 |
| 12 subunits, dense | 0.020 | 0.016 | 0.033 |
| 16 subunits, sparse | 0.013 | 0.012 | 0.064 |
| 16 subunits, medium | 0.071 | 0.037 | 0.068 |
| 16 subunits, dense | 0.111 | 0.073 | 0.060 |

When subunits are repeated, the pathways that a sampler draws come in copies that differ only by which copy of a subunit is used (Section S7). The same refinement removes this repetition from the output. A subcomplex gets a label by refining its own interfaces, starting from the types of its subunits and the classes of its interfaces; subcomplexes with one label are counted as one class. An assembly tree gets a label by one more refinement of the whole complex with the tree written on it: each subunit is coloured by the subcomplexes it passes through, and each interface by the step at which its two subunits come together. Trees with one label are counted as one pathway (`wl_grouping.py`).

We checked the labels against the symmetries of each complex, which were found by exhaustive search. The cases were haemoglobin, idealised rings, and a ring of seven $\alpha$ on a ring of seven $\beta$ subunits with illustrative scores (table below). In every case the labels of the subcomplexes are exactly the classes under the symmetries, and no label joins two classes. An exact test confirmed that subcomplexes with one label are the same up to renaming of their subunits. Where all assembly trees can be listed, the labels of the trees are exactly the classes counted by `pcjigsaw-analyse --same`: 9, 34, 39 and 38,629. On the two complexes of 14 subunits, 20,000 sampled pathways were labelled, and again no label joined two classes.

| Complex | Symmetries | Subcomplexes | Classes (labels) | Assembly trees | Classes (labels) | Largest difference |
| --- | ---: | ---: | ---: | ---: | ---: | ---: |
| Haemoglobin (PDB 2QSP) | 2 | 11 | 7 | 15 | 9 | 0.0001 |
| Ring of 7 | 14 | 36 | 6 | 462 | 34 | $<0.0001$ |
| Two stacked rings of 3 | 12 | 45 | 9 | 393 | 39 | 0.0001 |
| Two stacked rings of 5 | 20 | 493 | 39 | 770,840 | 38,629 | 0.003 |
| Two stacked rings of 7 | 28 | 3,993 | 178 | 2,220,473,864 | 79,304,900[†] | 0.022 |
| Seven $\alpha$ on seven $\beta$, with scores | 7 | 6,093 | 873 | 7,718,355,393 | 1,102,622,199[†] | 0.010 |

Subcomplexes are those of more than one subunit. [†]Number of classes from `pcjigsaw-analyse --same`. The labels were checked on 20,000 sampled pathways. The last column compares the sampler with the exact calculation: PCJ-WLGFN was trained on each complex (2 to 15 minutes), and for every class of intermediates we computed the probability that a pathway passes through at least one of its copies, under the sampler and exactly. The column gives the largest difference over the classes. For haemoglobin the sampler gives 0.399 for an $\alpha_1\beta_1$ dimer in either copy and 0.358 for $\alpha_1\beta_2$, as the exact calculation does (Section S7). On seven $\alpha$ on seven $\beta$, the 872 classes of intermediates agree to within 0.010, the largest absolute difference over the classes (correlation 0.9998). An $\alpha$–$\alpha$ dimer in any copy has 0.775 against 0.769. On this complex, at 15 minutes of training each, PCJ-WLGFN reached a mean total variation of 0.028, the learned encoder 0.037 and the four numbers 0.036.

Two limits are worth stating. Grouping whole pathways condenses the output only when the classes are few, or when the scores single out a few of them. The complexes of 14 subunits have about $10^8$ to $10^9$ classes, and almost every one of the 20,000 sampled pathways fell in a class of its own. There it is the grouping of intermediates that summarises the sample. The labels do not produce the equal treatment of symmetric subcomplexes either: both PCJ-GFN and PCJ-WLGFN describe a subcomplex by its own interfaces only, so their estimates for symmetric subcomplexes agree without any constraint in training (Proposition S8a; to within $10^{-5}$ here). Proposition S8 also states when the description allows an exact answer, and gives a counter-example.

Weisfeiler–Lehman refinement thus enters at three points, which together form one pipeline: it proposes the symmetries of the complex (Section S7), it supplies the description on which the policy is built, and it groups what the sampler returns.

With 2,000 steps the pooled scorer trained by trajectory balance reaches 0.132–0.151. With 14,000 steps, the computing time of PCJ-GFN, it reaches 0.080 and 0.34 nats (one seed), and its $\log Z$ is still 0.41 nats low. Part of the difference reported at 2,000 steps was therefore training budget. PCJ-GFN used 6,000 trees and the long pooled run 112,000: PCJ-GFN needs fewer trees and more computation per tree, because its loss sums over all splits of each visited subcomplex. One difference between the networks is not controlled: PCJ-GFN describes a subunit by its interfaces within the subcomplex, the scorers by its interfaces in the whole complex.

Fitted to exact totals on synthetic networks of six to fourteen subunits and applied to 7ARC without further training, PCJ-GFN reaches a mean total variation of 0.042–0.059 and an effective sample size of 62–81%. The scorers distilled on the same networks reach 0.065–0.108 (flat) and 0.104–0.150 (pooled). The flat scorer is at least as good as the pooled one, so averaging representations over $S$, $A$ and $B$, which the earlier name “hierarchical” referred to, is not in itself an advantage. Distilled on networks of six to eight subunits only, transfer needs larger training networks (0.369–0.432 and 0.415–0.482): the result reported for the supplied models was a matter of training data. Given the controls above, most of what transfers is the count of trees.

For a policy $q$ and exact distribution $p$ over trees, the effective sample size of $n$ importance weights tends to $n/G$ with $G = \sum_x p(x)^2/q(x)$, and $G$ obeys the same recursion as $Z$: $G(S) = \sum_{(A,B)} \bigl(p(A, B \mid S)^2/q(A, B \mid S)\bigr)\, G(A)\, G(B)$. The table reports $1/G$. The value estimated from 2,000 sampled trees needs no exact answer, and agrees with it for good samplers (94–96% for PCJ-GFN). For samplers far from the exact answer it needs the exact check. For the pooled scorer by trajectory balance it ranged from 4% to 26% over six seeds where the exact value is 11–18%, and for uniform selection it gave 0.2% where the exact value is below $10^{-13}$%. A sampled effective sample size is a useful warning when low. It should not be read as a measurement. The flow-matching loss is a second check that needs no exact answer, since it is zero at every subcomplex only for the exact answer.

#### S10.8 What PCJ-GFN has learned

PCJ-GFN returns one number for a subcomplex, $\log F_\theta(S)$, meant to equal $\log Z(S)$: the logarithm of the total weight of the assembly trees of $S$. Because the exact $\log Z$ is known for every subcomplex of 7ARC, the learned values can be compared with it directly (Fig. S4; 30,830 subcomplexes of two or more chains).

For the flow-trained network, which never saw an exact value, the correlation between $\log F_\theta$ and $\log Z$ is above 0.999 in all six runs. The mean absolute difference is 0.11–0.21 nats, on values that range from 0 to 31, or 0.015–0.029 nats per join. The largest difference for any subcomplex is 0.9–1.1 nats. Among subcomplexes of the same size the correlation is still 0.996–0.997, so the network does not simply read the size.

$\log Z(S)$ can be written as the logarithm of the number of assembly trees of $S$ plus a remainder due to the interface scores. Over the subcomplexes of 7ARC the first part dominates (its correlation with $\log Z$ is 0.957, and size alone accounts for 91% of the variance), but the remainder is not small (standard deviation 1.40 nats). The flow-trained network captures both: its own remainder, $\log F_\theta$ minus the exact log count, has a correlation of 0.994–0.996 with the exact remainder. In the probability of a split the remainders of $S$, $A$ and $B$ and the weight of the join largely cancel, which is why a policy that ignores the scores is already close on 7ARC (controls above) although the scores change $\log Z$ itself appreciably.

Without the graph encoder (four numbers per subcomplex) the mean absolute difference is 0.19 nats and the correlation of the remainders 0.983: the numbers of interfaces and loops and the mean score carry most of the information, and the encoder adds how the scores are arranged within the subcomplex. From the size alone the difference is 2.3 nats and the remainder is not captured (correlation 0.09). The distilled network is as good as the flow-trained one on small subcomplexes and less accurate on large ones (Fig. S10b): it was fitted on networks of up to 14 subunits, and its error reaches 0.4–1.5 nats at the full complex and tends to grow with the number of loops. At the weights it was fitted on it captures the remainder (correlation 0.978–0.989). It does not extrapolate to scores three times stronger.

The pooled and flat scorers return a score for a split, not a value for a subcomplex, so there is no corresponding quantity to compare. They must represent $\log w(A, B) + \log Z(A) + \log Z(B)$ for each of the 2.5 million splits, up to a constant per state. Nothing ties the score of $A$ in one split to its score in another.

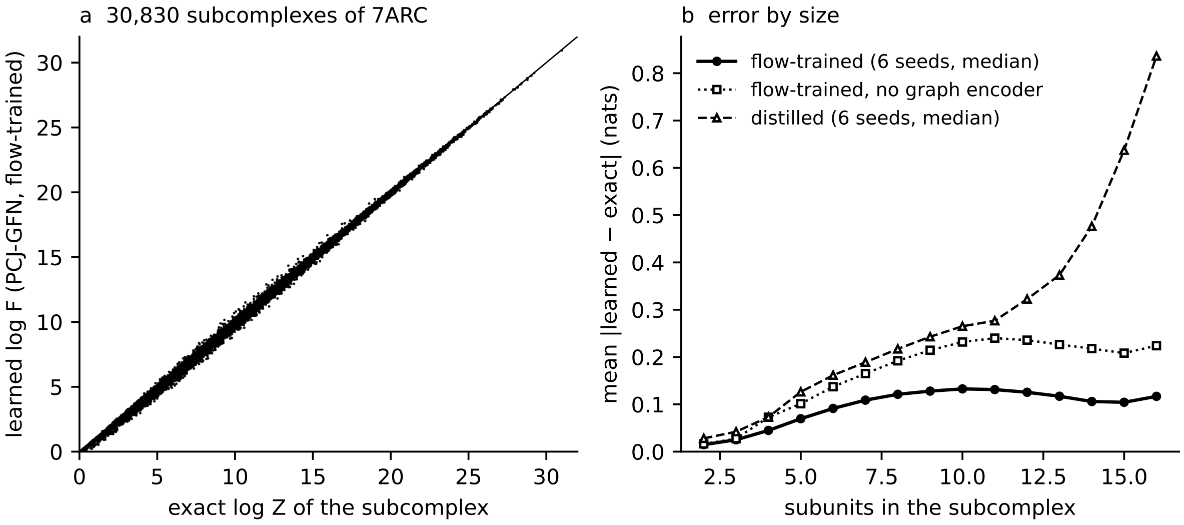


Figure S4: **What PCJ-GFN has learned on 7ARC.** (a) Learned $\log F_\theta(S)$ against exact $\log Z(S)$ for every subcomplex of two or more chains; flow-trained, seed 22; the line is equality. (b) Mean absolute difference between learned and exact values, by number of subunits.

#### S10.9 How the reported numbers were verified

Each of the following was checked independently, with the scripts supplied (`research/pcj_gfn/check/`). (i) The 7ARC network was rebuilt from the released contact table, without cached files: 16 chains, 46 interfaces, weights as stated. The contacts themselves were not extracted again from the coordinates. The extraction script is in the release (`extract_7arc.py`). (ii) The exact recursion used as reference was compared with a listing of every assembly tree on small networks. (iii) Every measure in the tables was compared with direct enumeration on a small network, for an arbitrary policy. (iv) On 7ARC the exact policy scores zero on every measure, and uniform selection reproduces an independently written script. (v) The training loops of the flow-trained models were read and scanned for any use of exact quantities. There is none. (vi) The saved parameters of all 68 trained models were reloaded and evaluated by a script that shares no code with the training scripts' evaluation. All reproduce the stored numbers.

The three networks have the same encoder and the same number of parameters to within 2%.

#### S10.10 Results on the synthetic benchmark

A benchmark in the release (`extended_synthetic_benchmark.py`) uses eight generated networks at each of 6, 8 and 9 subunits and evaluates every state that offers a choice. The three models supplied with the release, used without further training, give mean total variations of 0.085–0.088, 0.122–0.127 and 0.165–0.171, against 0.110, 0.190 and 0.236 for uniform selection. On the same 24 networks, the models distilled here give:

| Distilled model | 6 subunits | 8 subunits | 9 subunits |
| --- | --- | --- | --- |
| PCJ-GFN, 6–14 subunits | 0.008–0.011 | 0.016–0.020 | 0.020–0.026 |
| Pooled scorer, 6–14 subunits | 0.052–0.067 | 0.058–0.077 | 0.061–0.082 |
| Flat scorer, 6–14 subunits | 0.029–0.045 | 0.035–0.048 | 0.037–0.055 |
| Pooled scorer, smaller protocol | 0.071–0.084 | 0.102–0.114 | 0.132–0.158 |
| Flat scorer, smaller protocol | 0.038–0.128 | 0.047–0.101 | 0.075–0.133 |

The synthetic generator is shared between training and test networks, so these numbers measure fit within one family of networks. The test on 7ARC is the one that matters.

#### S10.11 Which model works where: networks of different size and density

The test on 7ARC is one network. The ranking of the models may depend on the size and connectivity of the complex. To see whether it does, we generated synthetic interface networks of 8, 10, 12, 14 and 16 subunits at three densities. Each is a random spanning tree plus 0.25, 1 or 2 further interfaces per subunit, called sparse, medium and dense. Scores were drawn from a standard normal distribution and limited to $\pm 1.5$, used unchanged or tripled ($w \to w^3$), with two networks per condition: 30 conditions and 60 networks. On every network the exact calculation gives the reference, and each model is compared with it at every state. Two baselines without a network (uniform choice; exact tree counts that ignore the scores) and the four distilled networks of this section (three seeds each, applied without retraining) were evaluated on all 60 networks. Three models were trained as GFlowNets on the network itself, without exact answers, for 15 minutes each: PCJ-GFN, PCJ-GFN without its encoder, and the pooled scorer with trajectory balance. These were run on one network and one seed per condition at 8, 12 and 16 subunits (18 conditions).

Table S18: Divergence from the exact distribution over assembly trees (nats; 0 is exact) on synthetic networks, with scores unchanged / tripled. One network per row (the first of the two generated). Columns 5–8: trained on the network itself for 15 minutes, or no network at all; columns 9–10: distilled on other networks and applied unseen (mean of three seeds).

| Subunits, density | Interfaces | Loops | Subcomplexes | Counts only (no network) | PCJ-GFN | PCJ-GFN, no encoder | Pooled, traj. balance | PCJ-GFN, distilled | Pooled, distilled |
| --- | --- | --- | --- | --- | --- | --- | --- | --- | --- |
| 8, sparse | 9 | 2 | 99 | 0.021 / 0.18 | 0.001 / 0.000 | 0.006 / 0.004 | 0.003 / 0.001 | 0.018 / 0.23 | 0.10 / 0.19 |
| 12, sparse | 14 | 3 | 536 | 0.023 / 0.20 | 0.001 / 0.002 | 0.11 / 0.17 | 0.031 / 0.018 | 0.12 / 2.39 | 0.40 / 0.68 |
| 16, sparse | 19 | 4 | 2,022 | 0.018 / 0.14 | 0.006 / 0.012 | 0.15 / 0.18 | 0.12 / 0.072 | 0.18 / 0.97 | 1.37 / 1.36 |
| 8, medium | 15 | 8 | 192 | 0.074 / 0.65 | 0.001 / 0.000 | 0.012 / 0.043 | 0.022 / 0.012 | 0.020 / 0.47 | 0.12 / 0.47 |
| 12, medium | 23 | 12 | 2,026 | 0.15 / 1.59 | 0.018 / 0.032 | 0.059 / 0.14 | 0.14 / 0.21 | 0.049 / 1.02 | 0.31 / 1.23 |
| 16, medium | 31 | 16 | 24,439 | 0.20 / 2.36 | 0.18 / 0.26 | 0.17 / 0.52 | 0.62 / 0.89 | 0.14 / 2.29 | 1.21 / 1.88 |
| 8, dense | 23 | 16 | 245 | 0.15 / 1.45 | 0.000 / 0.001 | 0.003 / 0.026 | 0.059 / 0.10 | 0.031 / 1.10 | 0.32 / 1.60 |
| 12, dense | 35 | 24 | 2,593 | 0.19 / 1.88 | 0.011 / 0.026 | 0.057 / 0.22 | 0.34 / 0.22 | 0.074 / 0.82 | 0.38 / 1.90 |
| 16, dense | 47 | 32 | 46,919 | 0.61 / 7.15 | 0.51 / 0.68 | 0.12 / 0.35 | 1.35 / 4.40 | 0.13 / 1.55 | 0.97 / 4.85 |

Which model is most accurate depends on the network. On small or sparse networks PCJ-GFN trained on the network is essentially exact (0.03 nats or less at 8 and 12 subunits and on the sparse 16-subunit network, also with tripled scores). The pooled scorer with trajectory balance is also good on sparse networks, so there the choice of model matters little. On sparse networks of any size, tree counts that ignore the scores are within about 0.02 nats with unchanged scores, because few loops leave the scores little to act on (Proposition S5). With more loops, or with tripled scores, counting departs from the exact values (by up to 7 nats). On denser and larger networks the recursive models keep their accuracy longest. The pooled scorer, whether trained on the network or distilled, loses accuracy first and is second or lower on each of the 60 networks. The models built on the recursion remain the most accurate: among the 18 conditions with training on the network, PCJ-GFN is best in 15, PCJ-GFN without encoder in two and the distilled PCJ-GFN in one. With unchanged scores the distilled PCJ-GFN stays between 0.01 and 0.18 nats on all 30 networks. With tripled scores no distilled model is accurate (the best of the four is 0.12–1.7 nats from exact), as on 7ARC: the distilled networks do not extrapolate to a weight scale they were not trained at.

On the 16-subunit dense network (46,919 subcomplexes, more than 7ARC) the 15-minute budget allowed PCJ-GFN only 75 and 83 training steps, against some 2,000–3,000 without the encoder, and the simpler model was then the more accurate. The largest, densest network was therefore trained again for 100 minutes, about the time used on 7ARC. PCJ-GFN then made 498 and 595 training steps and reached 0.17 and 0.21 nats (unchanged and tripled scores; exact effective sample size 70% and 65%), against 0.51 and 0.68 after 15 minutes. Without the encoder, 100 minutes gave 0.12 and 0.32 nats (0.12 and 0.35 after 15 minutes): at equal time the full model is then the more accurate with tripled scores and the simpler one with unchanged scores. On large, dense networks the accuracy of the full model is thus limited by training time. The 15-minute columns of Table S18 compare models at equal time and are not their final accuracy.

The networks are synthetic and share their generator with the networks used for distillation. Training on the network was run once per condition (one network, one seed), so the table shows a pattern and not a ranking with error bars. Scripts and all results are in `research/pcj_gfn/sweep/`.

The curated human complexes of the Complex Portal [27] give an estimate. We read the file of 8 December 2026, with 2,533 complexes, and replaced subcomplexes by their members. A stoichiometry that is not known counts as one chain, so the numbers of chains are lower bounds.

| | Median | More than 7 | More than 12 | More than 20 | More than 50 |
| --- | --- | --- | --- | --- | --- |
| Chains (with stoichiometry) | 4 | 14.8% (375) | 5.4% (137) | 2.6% (66) | 0.5% (13) |
| Different proteins | 3 | 8.7% (220) | 3.4% (86) | 1.4% (36) | 0.0% (1) |

The exact calculation, practical to about 20 chains on dense networks and further on sparse ones (Section S11), therefore covers all but a few per cent of the curated complexes. The 66 entries above 20 chains are forms of a small number of machines: 14 forms of the proteasome, among them the immunoproteasome, the thymoproteasome and the spermatoproteasome, 17 states of the spliceosome, tissue variants of the large ribosomal subunit and four variants of the vacuolar ATPase. A large complex is thus analysed many times, in its tissue forms, functional states and variants, and in other species and in disease. This, more than the number of large complexes, is the case for a sampler that is trained once and applied to variants (the transfer result of Section S10.5). Script and counts: `research/pcj_gfn/complex_sizes/`.

#### S10.12 Comparison with the assembly modules of complex I known from experiment

The results above compare models with the exact answer. Here the exact answer itself is compared with experiment. Complex I is assembled from modules. In mammalian cells the Q module is formed by NDUFS2, NDUFS3, NDUFS7, NDUFS8 and NDUFA5. The N module is formed by NDUFV1, NDUFV2, NDUFS1 and NDUFA2, and completed by further subunits including NDUFS4, NDUFS6, NDUFA6, NDUFA7 and NDUFA12. The pre-assembled N module is the last to be attached [28]. None of this entered the model of 7ARC, which contains only the interfaces of the finished peripheral arm. We mapped the chains of 7ARC to these subunits, assuming that the modules are conserved between mammals and the alga *Polytomella*, and asked three questions.

The model recovers which subunits belong together. For each known module we computed its exact support (the probability that an assembly tree contains it as an intermediate) and ranked it among all connected subcomplexes with the same number of chains:

| Module or part of a module | Rank, size-derived scores | Rank, equal weights |
| --- | --- | --- |
| N module core: NDUFV1, V2, S1, A2 (51 kDa, 24 kDa, 75 kDa, B8) | 1 of 621 | 2 of 621 |
| NDUFV1–V2–S1 | 2 of 185 | 10 of 185 |
| NDUFV1–V2 | 5 of 46 | 10 of 46 |
| Q module: NDUFS2, S3, S7, S8, A5 (ND7, ND9, PSST, TYKY, B13) | 10 of 1,604 | 17 of 1,604 |
| Q module without NDUFA5 | 24 of 621 | 137 of 621 |
| NDUFS2–S3–A5 | 13 of 185 | 42 of 185 |
| NDUFS2–S3 | 19 of 46 | 44 of 46 |

The core of the N module is the best-supported intermediate of four chains, and the Q module is among the ten best of 1,604 intermediates of five chains. The N module is found from the network alone. The Q module and its early pair NDUFS2–NDUFS3 need the interface scores, a case in which scores add information to counting. The two interfaces that cannot be removed (Section S5) also fall inside modules: 75 kDa–B8 is NDUFS1–NDUFA2, and SDAP2–B14 joins the acyl carrier protein to NDUFA6. Only ranks are meaningful: the supports themselves are small (0.008 for the N module core), because probability is spread over $1.2 \times 10^{13}$ trees. A high rank is in part expected, since modules are compact structural units. The comparison is with all connected subcomplexes of the same size, compact ones included.

The order in which the modules are assembled is not recovered. The probability that the N module core and the Q module are still separate at the last join is 0.003. In 83% of the probability the last step adds a single chain, most often one with a single interface (SDAP2, B8), and NDUFS4 (18 kDa), a subunit that completes the module, is among the chains least likely to be added last. The interfaces of the finished structure thus indicate which subunits form units, but not when the units are assembled.

One added structural fact gives the right direction. The peripheral arm is built on the membrane arm, which this model does not contain. We took the docking contacts from the structure of the complete complex (PDB 7ARD, 51 chains; same extraction rule, which gives 189 interfaces and reproduces the 46 interfaces of 7ARC exactly). Three chains of the peripheral arm sit on the core membrane subunits ND1 and ND3: ND7 (964 atom pairs with the membrane arm), TYKY (475) and PSST (446); B14, SDAP2, ND9 and B13 make smaller contacts with the ferredoxin bridge and the carbonic-anhydrase domain. We added the membrane arm as a nucleus in contact with the three chains, or with all seven, and computed the nucleated model exactly ($3.1 \times 10^{11}$ and $1.6 \times 10^{12}$ allowed binding orders). The mean position in the binding order, from 1 (first) to 16 (last), is then 6.9–7.5 for the chains of the Q module, 8.6–9.2 for the N module core and 8.8–9.5 for the late accessory subunits, over both choices and both weightings. The direction agrees with experiment, and the flavoprotein subunits and B8 are among the last chains (51 kDa 10.0, 24 kDa 9.9, B8 10.6 with three docking chains and size-derived scores). The difference is small, and one subunit is misplaced: 75 kDa (NDUFS1), which has the most interfaces, comes first (4.2), although it belongs to the N module. That it arrives pre-assembled with its partners is the kind of statement a binding dependency supplies.

A model built from a finished structure recovers the composition of the known modules and, once told where assembly starts, the direction of their assembly, but not the order in detail. This is the distinction drawn in the main text: interfaces say what can bind, and order requires further evidence. The exact calculation already gives the answer for this model; what would change the answer is a model of the whole complex with its assembly factors. That model is out of reach for the exact calculation and for PCJ-GFN, which lists every split of each subcomplex it visits. A sampler that proposes joins instead reaches it approximately (next section). Scripts and results are in `research/pcj_gfn/modules/`.

#### S10.13 A sampler that proposes joins, and the complete complex I

PCJ-GFN works from the complete complex downwards and, for every subcomplex it visits, lists all its splits. This is what limits it. The complete complex I of *Polytomella* (PDB 7ARD) has 51 chains, 189 interfaces and 139 independent loops. The number of connected subcomplexes containing a given chain grows about sixfold with each chain added (1,250,224 with eight chains), and the lists become too long. A GFlowNet does not need them if it works in the other direction and its backward policy is fixed [25]. We built this variant for the same model of assembly trees.

A state is the set of parts assembled so far, each with the tree of joins that built it, starting from the single chains. A step joins two parts that share at least one interface, so there are never more choices than interfaces (46 on 7ARC, 189 on 7ARD). A graph network on the graph of parts gives one score to each possible join (three rounds of message passing, 57,170 parameters; the join weight $w(A, B)$ of the model is added to the score as a starting point). The backward policy is not learned: it undoes the last join of one of the parts with more than one chain, chosen uniformly. Training uses trajectory balance with a learned $\log Z$. One assembly tree corresponds to several orders of its joins, and with this backward policy their probabilities add up to one, so the trained sampler targets trees in proportion to their weight, as the exact model does. Importance weights (weight of the tree and backward probability, divided by the forward probability) give an estimate of $\log Z$ and an effective sample size, which need no exact answer.

As a check against the exact answer on 7ARC, two seeds were trained for 75 minutes each on two processor cores and 20,000 assemblies were sampled from each.

| | Exact | Trained, two seeds | Random joins, not trained |
| --- | --- | --- | --- |
| $\log Z$ estimated from the samples | 30.946 | 30.946; 30.949 | 30.7; 31.7 |
| Divergence between sampled and exact orders of joins (nats) | 0 | 0.04; 0.04 | 3.8 |
| Effective sample size (%) | 100 | 92; 91 | under 1 |
| Support of the N module core | 0.0079 | 0.0069; 0.0057 | |

The divergence between orders of joins is an upper bound on the divergence between trees. Of the 20 intermediates with the highest exact support, 19 are among the 20 most frequent in the samples of either seed. The sampler therefore reproduces the exact model of 7ARC without listing a split.

The same code was trained on the network of 7ARD (interface scores standardised over its 189 interfaces), two seeds, 213 minutes each, and 12,000 assemblies were sampled from each. No exact answer exists here. The checks are internal. As a control, the same sampler was trained with all scores set to zero (108 minutes), so that every assembly tree has the same weight and only the shape of the network acts.

| Two seeds each | Interface scores | All trees equal |
| --- | --- | --- |
| $\log Z$ estimated from the samples | 146.51; 146.50 | 144.80; 144.77 |
| Effective sample size (%) | 35; 41 | 8; 16 |
| Divergence between orders of joins (nats), from the samples | 0.47; 0.41 | 1.19; 1.17 |
| A Q-core chain and a core membrane chain join before either joins an N-core chain (%) | 43.9; 43.2 | 42.6; 42.6 |
| N core and Q core join first (%) | 26.8; 26.9 | 27.3; 27.7 |
| N core and membrane core join first (%) | 29.4; 29.9 | 30.1; 29.7 |
| Last join adds a single chain (%) | 93.0; 92.7 | 93.0; 94.3 |

The two seeds agree on $\log Z$ to within 0.02 with scores and 0.03 without. After half the training time the effective sample sizes with scores were 19 and 6% and the divergences 0.71 and 0.96 nats, so the sampler was still improving and the result is approximate. With all trees equal, $\log Z$ is the logarithm of the number of assembly trees: the complete complex has about $10^{63}$ of them, a number no listing can reach.

The backward policy above is one of many valid ones. We compared it with two others on 7ARC, where the exact answer is known. The first undoes the last join of a part chosen in proportion to the number of joins inside it, which makes every order of the joins of a tree equally likely, the maximum-entropy choice. The second is a backward policy learned together with the forward policy by a second head of the network [29]. We also removed the join weight $w(A, B)$ from the score of the forward policy. Each configuration was trained for 25 minutes with two seeds, and 20,000 assemblies were sampled. The measures in the table do not depend on the backward policy.

| Two seeds each | Error in $\log Z$ | Effective sample size (%) | Largest error in a support | Of the 20 most supported, found |
| --- | --- | --- | --- | --- |
| Uniform over parts (as above) | -0.001; -0.000 | 94; 93 | 0.008; 0.011 | 19; 19 |
| In proportion to joins inside the part | -0.002; -0.000 | 96; 95 | 0.008; 0.008 | 18; 20 |
| Learned backward policy | +0.000; +0.001 | 95; 96 | 0.011; 0.010 | 19; 19 |
| Uniform over parts; forward score without $w(A, B)$ | -0.003; -0.001 | 96; 96 | 0.007; 0.005 | 19; 20 |

All four recover the exact answer, and the differences between them are within what two seeds can distinguish. On 16 chains the sampler is therefore robust to these choices.

On the 51 chains of 7ARD the assemblies are longer, and the choice of backward policy helps. The maximum-entropy and the learned backward policy were each trained with two seeds for the same 10,800 steps as the runs above, with the same batch size and learning rates, and 4,000 assemblies were sampled from each.

| Two seeds each | $\log Z$ | Effective sample size (%) |
| --- | --- | --- |
| Uniform over parts (as above) | 146.51; 146.50 | 35; 41 |
| In proportion to joins inside the part (maximum entropy) | 146.50; 146.51 | 51; 52 |
| Learned backward policy | 146.53; 146.52 | 50; 56 |

All six runs gave $\log Z$ between 146.50 and 146.53, so three different policies support the same estimate for the complete complex. The maximum-entropy and learned policies raised the effective sample size to 50–56%. Each backward policy defines its own target over the orders of the joins, so the effective sample sizes are indicative, while the values of $\log Z$ are directly comparable. We recommend the maximum-entropy policy for large complexes: it adds no parameters and gave the most consistent runs.

Subcomplexes that grow in parallel can be joined in many orders, and these orders reach the same intermediate states. A tree of $n$ chains is built by $(n-1)!/\prod_S(|S|-1)$ orders of joins, the product running over its subcomplexes $S$: one order if chains are added one at a time, many if several subcomplexes grow side by side. In the weighted samples a typical tree (geometric mean) is built by about 160 orders on 7ARC and by about two million on 7ARD, and at some point two to three subcomplexes are growing at the same time. A GFlowNet merges these orders at the states they share, so every tree receives its weight whatever the number of orders that build it. The maximum-entropy policy shares the weight of a tree equally among its orders, which helps most on large complexes, where the orders are numerous.

No exact answer exists for 51 chains, but one exists for every small subcomplex. A subcomplex $S$ may be built as a part of a tree. The weight of that tree is the product of a term for the joins inside $S$ and a term for the rest. The way $S$ was last joined must therefore follow $w(A, B)Z(A)Z(B)/Z(S)$, which the exact recursion gives from the interfaces inside $S$ alone. In 8,000 sampled assemblies per seed, a subcomplex of three to six chains with more than one possible last join was built 39,513 and 40,040 times. No join was one that the exact model does not allow. For each occurrence we took the exact probability of the join that was used and compared its mean with the mean expected under the exact distribution.

| Two seeds | Samples as drawn | With importance weights |
| --- | --- | --- |
| Mean exact probability of the join used | 0.335; 0.337 | 0.337; 0.336 |
| Expected under the exact distribution | 0.331; 0.334 | 0.338; 0.337 |
| Difference in standard errors | 10.8; 9.2 | -0.9; -0.1 |
| Most probable join used (%) | 39.3; 39.1 | 38.9; 38.3 |
| Expected (%) | 37.9; 38.1 | 38.4; 38.3 |

As drawn, the samples are slightly more concentrated than the exact distribution. The most probable join is used about one percentage point too often. Joins of exact probability between 0.05 and 0.15 are used at 0.90 and 0.90 of their exact rate (0.15–0.3: 1.00; 0.99; 0.3–0.5: 1.04; 1.04). The deviation is absent for three chains and present for four to six, as expected of a sampler that is still converging. With importance weights, which are used for all results on the complete complex, the samples agree with the exact distribution in both seeds. This tests how small subcomplexes are built once they appear, not how often they appear or how large parts are joined: it is a necessary condition for the distribution over trees, checked exactly. Script: `check_small_exact.py`.

The three orders refer to triples of one chain from the N module core, one from the Q module without NDUFA5 and one of the seven core membrane subunits ND1–ND6 and ND4L, averaged over all triples. The order known from experiment, Q module with the membrane arm first and N module last, is the most frequent of the three. It is almost as frequent when all trees are equal: it follows mainly from the position of the Q module between the membrane arm and the N module, and the interface scores add little to it. The modules do not appear as separately built blocks. The N module core is a part in fewer than 0.1% of the weighted samples with or without scores, the complete Q module, the peripheral arm and the membrane arm in almost none, and in more than 90% the last join adds a single chain, as on 7ARC. This is a property of the weighting, not of the size of the network: a score derived from interface size does not reward completing a module before attaching it. Assembly factors and binding dependencies would, and with this sampler a model of the whole complex that includes them can be computed. Scripts, trained models and results are in `research/pcj_gfn/joinflow/`.

Section S7.2 compares PCJ with the rule that orders assembly by buried surface, on complexes of three to seven chains. On the 51 chains of 7ARD the two part ways. Each size rule gives one tree, scored on the same triples:

| Share of triples (%) | Q with membrane arm first, N last (known order) | N with Q first | N with membrane arm first |
| --- | --- | --- | --- |
| Pairwise size rule, buried surface | 0 | 100 | 0 |
| Subcomplex size rule, buried surface | 25 | 75 | 0 |
| Sampler, all trees equal (two seeds) | 42.6; 42.6 | 27.3; 27.7 | 30.1; 29.7 |
| Sampler, weighting of the main text | 43.9; 43.2 | 26.8; 26.9 | 29.4; 29.9 |
| Sampler, weighting with time | 44.6; 44.9 | 27.4; 27.0 | 28.0; 28.1 |

The size rules join chains of the N and Q modules before the membrane arm, the reverse of the known order, and none of the known modules is a subcomplex of their trees; atom pairs in place of buried surface give the same two rows. Under the sampler the known order is the most frequent in all three rows, and the ranking equal, main text, time holds in both seeds. The gain over equal trees is about two percentage points: the shape of the network carries most of it and the weights add a little. The sampler was first checked on 7ARC with the same weighting, where it gave $\log Z = 30.950$ against the exact 30.949 (effective sample size 98%), and then trained on 7ARD for 90 and 85 minutes from the two networks with equal trees. The two seeds agree on $\log Z$ (146.81; 146.84; effective sample size 27; 20%). With time, the three core subunits 24 kDa, 51 kDa and 75 kDa are together as a part in 1.6; 1.4% of the weighted samples, against 0.3; 0.3% with the weighting of the main text. On 7ARC the exact support of the N module core rises from 0.0053 with equal trees to 0.0079 and to 0.0186. One complex is an illustration and not a benchmark; RNA polymerase II and the proteasome are in Section S7.2, and Path-LZerD has been applied to complexes of up to seven chains. Scripts: `size_rule_7ard.py`, `joinflow.py --join-weight time`, `exact_7arc_time.py`.

#### S10.14 One sampler for many complexes

The sampler here is PCJ-WLGFN, whose features are fixed and do not refer to the complex, so one set of parameters reads any interface network, including one it was never trained on. The distillation of Section S10.7 supplies the training: $\log F_\theta(S)$ is regressed on the exact $\log Z(S)$ of a pool of networks, and the policy that results is then compared with the exact split probabilities of a complex outside the pool. With each of the 25 complexes with reported subcomplexes left out in turn and the sampler trained on the other 24, the mean total variation is 0.011 against 0.105 for uniform choice, lower in 23 of the 25. The two others have a single split, which both get right. On 1D09, the largest, with 12 subunits and 1,219 states that offer a choice, it is 0.064 against 0.340. On 7ARC the size of the training networks decides the accuracy, not whether they come from real complexes.

| Trained on | Networks | Up to subunits | Mean TV on 7ARC | Tree divergence (nats) | $\log Z$ error |
| --- | --- | --- | --- | --- | --- |
| The 25 complexes | 25 | 12 | 0.086–0.101 | 0.69–1.17 | +3.6 to +5.3 |
| Synthetic networks | 96 | 14 | 0.039–0.050 | 0.11–0.21 | +0.3 to +1.9 |
| Both pools | 121 | 14 | 0.041–0.048 | 0.12–0.23 | +0.9 to +1.4 |

Three seeds each, 3,000 steps, six to seven seconds of training. 7ARC has 16 subunits and is in no training pool. Uniform choice gives 0.553. The same network trained on 7ARC itself gives 0.026–0.028 in 39 minutes.

The pool of real complexes is the weakest of the three on a complex of 16 subunits, and adding those complexes to the synthetic pool changes nothing. Two controls separate size from realism. Twenty-five synthetic networks drawn over the same range of sizes as the real pool give 0.057 on 7ARC; twenty-five drawn over 4 to 7 subunits, where most of the real pool lies, give 0.105, the result of the real pool itself. Varying the largest training network and holding everything else fixed gives the cost of reading the sampler above its training sizes.

| Largest network in training | 12 subunits | 14 subunits | 16 subunits | 7ARC |
|---|---|---|---|---|
| 8 subunits | 0.043 | 0.057 | 0.067 | 0.074 |
| 10 subunits | 0.040 | 0.052 | 0.059 | 0.057 |
| 12 subunits | 0.041 | 0.051 | 0.058 | 0.055 |
| 14 subunits | 0.037 | 0.047 | 0.053 | 0.042 |
| 16 subunits | 0.038 | 0.048 | 0.054 | 0.046 |
| Uniform choice | 0.358 | 0.455 | 0.535 | 0.553 |

Mean total variation; three seeds and 48 networks for each pool; three held-out networks of each size, none of them in any pool, and 7ARC. The exact calculation is still affordable at 16 subunits, which is why the comparison can be made at all.

A pool that stops at 8 subunits, read on twice that size, is about 1.6 times less accurate than the best pool and seven times better than no network. A pool that reaches 16 is no better than one that reaches 14. Beyond 16 subunits there is no exact answer to compare with, which is the regime the sampler exists for; what the table offers is the rate at which accuracy falls away with the gap, measured where both answers are available. The learned encoder transfers as well, since it also reads any network: distilled on the synthetic pool it gives 0.042–0.059 on 7ARC, against 0.039–0.050 for the fixed features (seeds 22 to 24 in both cases). The fixed features match it with 12,289 parameters against 17,665 and a third of the training time, so a sampler trained once in seconds is a useful starting point on a complex for which no run has been made. Message-passing networks cannot tell apart what Weisfeiler–Lehman refinement cannot [30], which bounds in theory what a network of that kind can learn about local structure from the graph alone. The measurements here are narrower than that bound and are what the fixed features rest on: on 7ARC they match the learned encoder, and in the size sweep a pool that reaches 14 subunits is as accurate on a complex of 16 as a pool that reaches 16. Scripts: `transfer_wl.py`, `transfer_sizes.py`.

#### S10.15 Where transfer is accurate: the distance to the training pool

The sampler of Section S10.14 can be trained on synthetic networks alone, with no real complex in the pool. Distilled on 96 synthetic networks of 6 to 14 subunits, in four to six seconds for each of three seeds, and applied without further training, it reaches a mean total variation of 0.007 over the 25 complexes, against 0.105 for uniform choice. It is better than uniform choice in 23 of the 25. The other two are three-chain complexes with a single state at which a choice arises, and there the exact answer is uniform. Uniform choice is therefore exactly right on them, and the sampler reaches 0.0003 and 0.00001. Both round to zero at three decimal places. The unit of analysis is the complex: each contributes the mean of its three seeds, and the spread over seeds within a complex is small (median 0.0015, largest 0.0070) and is never pooled with the complexes.

Uniform choice is a floor, and a reader will ask what the sampler adds over a rule that already reads the structure. The exact probability of a split is proportional to $\exp(w + \log Z(a) + \log Z(b))$: a local term $w$ from the interfaces the split breaks, and the partition functions of the two parts, which count how each part can still be built. A rule that reads the structure has the local term for nothing. It cannot have the partition functions, which are the expensive part. Four such rules were applied to the same complexes, against the same exact probabilities and with the same metric. Choosing in proportion to the exact local term gives 0.202. The summed score of the interfaces the split breaks gives 0.281, the most even split 0.171, and all the mass on the largest local term 0.686. Uniform choice gives 0.105 and the sampler 0.007. The sampler is the more accurate on all 25 complexes against the three rules that read the interfaces, and on 23 of the 25 against uniform choice and the most even split; the exceptions are the two three-chain complexes on which uniform choice is exact. Reading the interfaces without the counting is therefore worse than ignoring them. What the exact distribution is mostly made of is the number of ways each part can still be built, and that is what the sampler learns and what no cheap rule supplies. As a check on the comparison, the policy that adds both partition functions to the local term reproduces the exact probabilities, to $6 \times 10^{-8}$ on the worst complex. Script: `interface_baselines.py`.

The same refinement that supplies the features can also say in advance where the samples will be less accurate. For each complex we took the Weisfeiler–Lehman distance (Section S7) to the nearest of the 96 training networks. Among the 12 complexes inside the size range of the pool, the error rises with that distance: Spearman $+0.89$ ($p = 0.0003$, the distances permuted over complexes). With the number of chains held fixed it falls to $+0.54$ ($p = 0.09$), so at twelve complexes the association is not separated from chain count. Rank correlations here use the average rank for tied values, which matters wherever the number of chains or of subunits is held fixed, since both repeat values. Over all 25 the relation reverses ($-0.69$), for a reason visible in Figure S5a. The complexes of three to five chains are far from a pool of six-to-fourteen-subunit networks and at the same time offer the sampler few choices, and the mean distance to the pool runs against the number of chains ($-0.97$, and $-0.74$ for the nearest). Distance and difficulty pull in opposite directions below the size range, and only inside it does the distance measure what it is meant to measure.

On the complexes the refinement says more than the size and the density of the network. Against a plain summary distance, the Euclidean distance between the pairs (subunits, interfaces per subunit) standardised over the pool, the nearest training network carries no association with the error ($+0.23$, $p = 0.47$). The Weisfeiler–Lehman distance keeps its own when that summary is held fixed ($+0.91$, $p = 0.0003$), the summary holds nothing when the refinement is held fixed ($-0.48$, $p = 0.14$), and the two distances agree only at $+0.48$. Five of the twelve complexes have a training network of exactly their size and density, so the summary puts them at distance zero, and their errors still range from 0.008 to 0.014.

The distance does not carry over to synthetic networks, and there a different quantity does. We drew 120 further synthetic networks of 6 to 14 subunits with a seed that trained nothing, and applied the same distilled samplers to them. The error is 0.027 against 0.279 for uniform choice, lower on every one of the 120. Against that error the distance to the nearest training network is $+0.39$, but nothing once the number of subunits is held fixed ($+0.01$, $p = 0.92$), and within a single size it changes sign from one size to the next. The sampler's own flow-matching residual on the target network behaves differently. It needs no exact answer, since it only asks whether the learned flow is consistent with itself, and it is $+0.89$ against the error, $+0.76$ with the number of subunits held fixed and $+0.82$ with the number of states held fixed, positive in all nine groups of equal size (from $+0.25$ to $+0.98$). The mean entropy of the policy, the other quantity a model can compute about itself, is a measure of size rather than of error ($+0.93$ raw, $-0.31$ once size is held fixed). On the 25 complexes the residual is $+0.85$ raw and $+0.76$ among the twelve inside the size range, but after the number of chains it adds nothing ($+0.34$, $p = 0.31$), which is where the distance keeps its association.

The two therefore answer different questions, and neither is established as general. The distance compares a target with the kind of network the sampler was trained on, and it is informative where the target is of another kind, as a real complex is beside a generated network. The residual asks whether this particular model is consistent on this particular network, and it is informative among networks of the same kind, where the distance has little to vary over. Both are computable before any exact answer, and a user has reason to look at both. Three further checks bound the claim on the complexes. Restricting the pool to the networks with the same number of chains as the target changes the nearest distance in only 2 of the 12 complexes and leaves both correlations unchanged, because the nearest network is almost always one of the same size; the size-matched test is therefore not independent of the pooled one. Permuting the distances only within groups of equal chain count gives $p = 0.19$. Among the seven complexes of six chains, the one group large enough to stand on its own, the association is $+0.54$ with an exact permutation $p = 0.24$ over all 5,040 orderings. No threshold for relying on the sampler is proposed; that would need complexes outside this set. Scripts: `transfer_distance.py`, `transfer_distance_stats.py`, `transfer_distance_summary.py`, `interface_baselines.py`, `diagnostics_at_scale.py` and `real_diagnostics.py`.

#### S10.16 Where an approximate answer can be trusted, and which subunits to check

Section S10.15 compares whole complexes, twenty-five of them, and finds an association between the distance and the error that the number of chains explains most of. The description is defined on subcomplexes, so the same question can be asked of the states themselves, where there are more of them and the confound can be held fixed.

For each of the 2,063 states at which the sampler has a choice, across the 25 complexes, we took the ninety-four numbers the network reads, the four scalars and the fixed refinement, and the distance to the nearest subcomplex of the pool it was distilled on. Against that we put the error at that state. The distance rises with the error, $+0.59$, and with the number of chains in the subcomplex held fixed it is $+0.07$. Measured only against training subcomplexes of the same size, which cannot stand in for the size, it is $+0.65$ and $-0.02$. The three seeds give $+0.11$, $+0.01$ and $+0.15$ for the first of these. What does predict the error is the size of the subcomplex itself, $+0.85$, and it survives the distance ($+0.75$) where the distance does not survive it. The mean error rises from 0.0012 over the 277 three-chain states to 0.0194 at five chains, 0.0367 at seven and 0.0445 at ten. As a rule for where to trust the sampler the size is also the better of the two: keeping the half of the states it ranks most reliable gives 0.0116 against 0.0162 for the distance, and the nearest tenth 0.0010 against 0.0015. Script: `wl_state_distance.py`.

That answer is of no use while a complex is being designed, because there the number of subunits is large by assumption and fixed by the design. The question is then whether, at one size, the description separates the networks the sampler gets right from the ones it does not, and the complexes of Section S10.14 cannot answer it: above seven chains only one to three of them contribute to a size. We therefore generated 60 networks at each of 12,

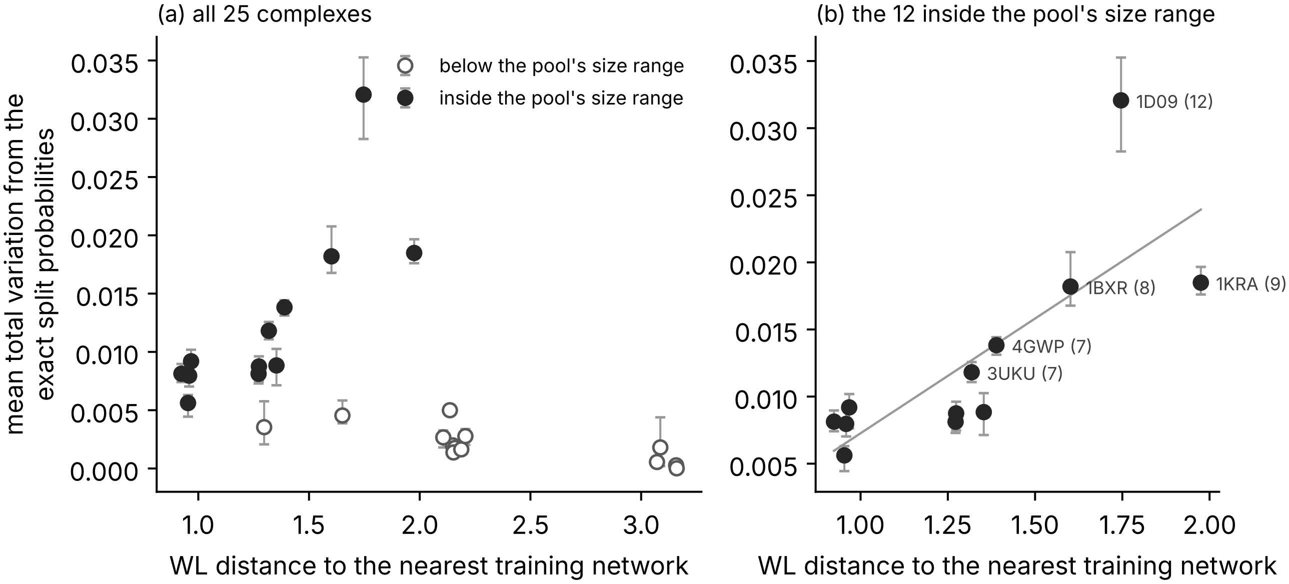


Figure S5: **Zero-shot transfer and the distance to the training pool.** The sampler was distilled on 96 synthetic interface networks of 6 to 14 subunits and applied, without further training, to the 25 complexes with reported subcomplexes. Each point is one complex: the mean total variation from the exact split probabilities, averaged over three seeds, with the bar giving the spread over seeds. **(a)** All 25. Filled circles are the 12 complexes inside the size range of the pool, open circles the 13 below it, which are far from the pool and at the same time offer few choices. **(b)** The 12 inside the size range, with the complexes of seven or more chains named; the line guides the eye. Alt text: two scatter plots of sampling error against Weisfeiler–Lehman distance; in the left panel the open points lie at large distance and low error, in the right panel the filled points rise from left to right.

14 and 16 subunits, half of them modular, none of them trained on, computed the exact split probabilities of every one and applied the same three distilled samplers. Sixteen subunits is outside the range of the training pool.

The sampler does not break outside that range. The mean error is 0.0360 at twelve subunits, 0.0450 at fourteen and 0.0527 at sixteen, so the step out of the range is the size of the step inside it, and against uniform choice the error is a tenth of it at twelve subunits and a ninth at sixteen. At a fixed size the distance does rise with the error, but in the opposite direction to the obvious one: $-0.64$, $-0.57$ and $-0.70$, the networks farthest from the pool being the easiest. The reason is that it measures how dense a network is. Its rank correlation with the number of independent loops is $+0.84$, $+0.90$ and $+0.88$, and with the loops held fixed it keeps $-0.19$, $-0.02$ and $-0.27$. Used as it invites, it misleads: at sixteen subunits the quarter of networks nearest the training pool has mean error 0.0568 against 0.0527 over all sixty, and the farthest quarter 0.0484.

A plain property of the interface graph does better. The algebraic connectivity, the second eigenvalue of its Laplacian, gives $-0.53$, $-0.71$ and $-0.75$, improving with size, and it keeps $-0.43$ and $-0.43$ at fourteen and sixteen subunits with the number of loops held fixed, where the loops keep $-0.08$ and $-0.04$ once it is held fixed. It costs one eigendecomposition. It is also as good as the quantities that need the exact calculation: the number of states that offer a choice gives $-0.61$, $-0.70$ and $-0.71$, so the answer need not be computed in order to judge whether to trust the approximation. Networks that are modular by construction are the harder ones ($+0.54$, $+0.64$, $+0.67$, and $+0.33$ after the connectivity), which matters for design, where a complex is usually modular by intent. Scripts: `design_trust_region.py` and `combinatorial_trust.py`.

The same reading can be taken subunit by subunit, which is what a designer wants: not whether the whole answer is sound but which parts of it are. For each subunit we measured the error of the sampler over the sampled states that contain it, and compared it with properties of the network that cost no exact calculation, across the subunits of one network so that everything else about the complex is held fixed. Over 90 networks of twelve to sixteen subunits the number of interfaces of a subunit runs against the error ($-0.52$, $-0.49$, $-0.44$; the expected sign in 89 of the 90), its distance from the weakest cut of the network runs with it ($+0.51$, $+0.58$, $+0.48$; 87 of 90), and so does the connectivity the network keeps when the subunit is removed ($+0.56$, $+0.42$, $+0.39$; 89 of 90). The three agree: an approximate answer is least sound around peripheral subunits. Ranking the subunits by their distance from the cut places the worst of them among the three least reliable in 69 of the 90 networks, against 21 per cent by chance. The summed score of a subunit's interfaces carries nothing ($+0.03$ pooled) and is not reported.

These networks are dense and have no bridges, so the test was repeated on sparse ones, built as a spanning tree with two and with six further interfaces. The three properties hold there and more strongly: the distance from the cut gives $+0.68$, $+0.67$ and $+0.67$ with two added interfaces, the number of interfaces $-0.71$, $-0.55$ and $-0.56$, the connectivity without the subunit $+0.62$, $+0.48$ and $+0.56$, and all three carry the same sign in all 90 networks at every size. Six added interfaces give the same picture. `pcjigsaw-analyse --reliability` reports the three for each subunit with the subunits ranked by them. It reads the interface network only: it says where an approximate answer is least sound, not whether the accepted model is right. Script: `subunit_reliability.py`.

Three kinds of quantity appear in this section and they cost different things. A GFlowNet gives what a trained flow is needed for: an estimate of $\log Z$ with an effective sample size, and the flow-matching residual, which asks whether the model is consistent with itself on this network and needs no exact answer to do it. The Weisfeiler–Lehman description gives what needs no training: a policy that reads a complex it has not seen, the classes that symmetric subcomplexes fall into, and a distance that compares one complex with another, as it does for the proteasome across eleven species. The interface graph alone gives the rest: its algebraic connectivity, and the three properties of a subunit above. The last are the cheapest and the only ones available before anything is trained or computed, which is what makes them the ones to reach for while a complex is still being designed.

#### S10.17 Where alternative pathways converge, and whether the sampler finds it

The labels of Section S7 group intermediates into classes, and on these models the classes are exactly those under the symmetries. A class is then a quantity an experiment can observe: a dimer of two identical subunits is seen as such, whichever copies form it. For each class we computed the probability that an assembly tree visits at least one of its members. A tree that contains several members counts once, so a class cannot appear obligatory merely by having many copies. The probability is computed exactly twice, with equal weights on every join and with the declared interface scores. The two together separate what PCJ keeps apart: a class visited by most trees under both weightings is a property of the accepted model, while a class that gains its support only once the scores are applied is a preference that the evidence induces.

On the ring of seven $\alpha$ on seven $\beta$ subunits, 6,092 intermediates fall into 872 classes. The complete complex is left out of both counts. The 873 classes of the main text are these 872 and the complete complex as a class of its own. The $\alpha$–$\alpha$ dimer class is visited by 0.669 of trees with equal weights and by 0.769 with the scores, in which the $\alpha$–$\alpha$ interface is the strongest. The $\beta$–$\beta$ dimer class falls from 0.669 to 0.555, and the class of the whole $\alpha$ ring with one $\beta$ subunit rises from 0.389 to 0.521. The first two are preferences induced by the scores; the model alone treats $\alpha$–$\alpha$ and $\beta$–$\beta$ alike. The convergence of routes is read from the last join, the one that completes the complex. The 722 root splits are the possible final joins in the 14-subunit model of two stacked seven-membered rings. Every one of them can reach the $\alpha$–$\alpha$ class, and every one reaches it with probability above a half, whereas the class of the $\alpha$ ring with one $\beta$ subunit is reachable from only 21 of them. Alternative pathways therefore converge on the dimer class and separate at the larger one.

A PCJ-WLGFN sampler trained on the same model for eight minutes was then asked for the same quantity. Over the 872 classes its mean absolute error is 0.0009 and its largest 0.0207, both over the classes and with a tree counted once however many members of a class it contains. The ranking agrees with the exact one at Spearman 0.989, and the most visited class is also its first. On haemoglobin the classes are six. There the largest error is 0.0003 and the ranking is exact. The $\alpha_1\beta_1$ dimer class rises from 0.333 to 0.399 with the scores, while $\alpha\alpha$ and $\beta\beta$ fall to 0.140 and 0.131. That dimer class can be reached from 5 of the 7 first joins, against 2 for each three-chain class. A sampler can predict most single splits well and still misrank the few intermediates that matter, so this is a stricter test than the mean error over splits, and the sampler passes it. Script: `class_convergence.py`.

#### S10.18 Three training objectives at matched computing time

The objective is the part of a generative flow network that a paper usually chooses once and does not revisit. Here the exact answer allows the choice to be tested. One model, the policy with fixed Weisfeiler–Lehman features, was trained on each of six synthetic networks of six to eight subunits with three named objectives and the same wall clock, 45 seconds for each objective and each of two seeds, and scored by the mean total variation from the exact split probabilities.

*Flow matching* asks, at every subcomplex the sampler visits, that $\log F_\theta(S)$ equal the log-sum-exp over all its splits of $\log w(A, B) + \log F_\theta(A) + \log F_\theta(B)$. *Detailed balance* asks the same of each step of a sampled tree, that $\log F_\theta(S) + \log P_F^\theta(A, B \mid S) = \log w(A, B) + \log F_\theta(A) + \log F_\theta(B)$; the backward policy is deterministic, because a tree has one construction path, so $\log P_B$ is zero. *Trajectory balance* [25] asks it of the whole tree against one learned $\log Z$.

| Objective | Mean TV | Best on | Steps in 45 s | Better than uniform |
| --- | --- | --- | --- | --- |
| Flow matching | 0.0037 | 5 of 6 | 2,400–4,900 | 6 of 6 |
| Detailed balance | 0.0047 | 1 of 6 | 2,000–3,500 | 6 of 6 |
| Trajectory balance | 0.0114 | 0 of 6 | 2,300–4,400 | 6 of 6 |

Six synthetic networks of 6 to 8 subunits, two seeds each; uniform choice gives 0.110 to 0.196 on them.

Flow matching leads on five of the six networks and detailed balance on one, while trajectory balance is about three times less accurate at the same cost. Its gap widens with the network: 0.001 on the six-subunit network against 0.019 on the larger eight-subunit one, where flow matching is at 0.006. The three see the same model and the same time; what differs is how much of the recursion each one uses. Flow matching reads every split of a visited subcomplex, detailed balance one split at a time, and trajectory balance only the product along a whole tree, which is also the objective whose estimate of the total weight was six- to seven-fold out on $3.6 \times 10^8$ trees in Section S9. Script: `objectives_matched.py`.

**Part III. Runtime, the software, and what other approaches return**

### S11 Synthetic binding-dependency networks and runtime

*Supports main-text Section 2.8; step 4a of Fig. 1 of the main text.*

This section asks how strongly binding dependencies reduce the number of allowed binding orders, using 900 synthetic networks, and gives the running times behind the limit of about 20 densely connected subunits stated in Section 2.8 of the main text.

The 900 graphs have 9–15 layered subunits. Every non-initial subunit has at least one binding dependency in an earlier layer, and additional binding dependencies span a broad range of densities. For each graph we compute the reduction factor $n!/|\Omega|$. Depth correlates with $\log_{10}$ reduction (Pearson 0.93, Spearman 0.91) more strongly than subunit number (0.49, 0.53). At $n = 12$ the mean $\log_{10}$ reduction is 1.6 for depth 1–3, 4.6 for depth 4–6 and 6.4 for depth $\geq 7$. At fixed depth 2, increasing $n$ from 10 to 14 changes it by 0.15. Orders are counted as linear extensions of the binding dependency order. These graphs are algorithmic test cases, not observed complexes. Generator settings and seeds are in the release.

Exact nucleated flow takes about 0.04 s at $n = 20$, 0.48 s at $n = 24$ and 0.97 s at $n = 25$ subunits on one 2.1 GHz Xeon core (Python 3.12). Memoisation stores only reachable order ideals: the VAMP2 model visits 40 of 128 subsets and a 20-subunit chain visits 21 of 1,048,576. Exact nucleated flow has worst-case $O(n2^n)$ time and $O(2^n)$ memory. Exact modular flow has worst-case $O(3^n)$ time, but its practical cost depends on the number of reachable subcomplex states and candidate splits rather than on the number of terminal trees. The 14-subunit synthetic space of Section S9 has $3.6 \times 10^8$ trees but only 2,199 reachable subcomplexes and 25,873 candidate splits, and takes about 2 s. Dense interface networks, in which most subsets are connected, approach the worst case.

To put a number on “dense”, we generated random connected interface networks with the mean connectivity of the 7ARC network of Section S10 (5.75 interfaces per subunit) and timed the exact count of assembly trees in a single-threaded Python script (`scaling.py`).

| Subunits | Interfaces | Possible subcomplexes | Legal splits | Assembly trees | Time (s) |
| ---: | ---: | ---: | ---: | ---: | ---: |
| 10 | 29 | 950 | $2.0 \times 10^4$ | $9.5 \times 10^6$ | 0.01 |
| 12 | 34 | 3,539 | $1.3 \times 10^5$ | $1.1 \times 10^9$ | 0.05 |
| 14 | 40 | 13,984 | $9.9 \times 10^5$ | $2.1 \times 10^{11}$ | 0.6 |
| 16 | 46 | 53,597 | $6.7 \times 10^6$ | $3.9 \times 10^{13}$ | 3.8 |
| 18 | 52 | 201,999 | $4.5 \times 10^7$ | $8.9 \times 10^{15}$ | 31 |
| 20 | 58 | 696,576 | $2.5 \times 10^8$ | $1.7 \times 10^{18}$ | 236 |

The time follows the number of legal splits and grows about eightfold for every two subunits, while the number of trees grows about two-hundredfold. At this connectivity the exact calculation is therefore practical to about 20 subunits in pure Python (hours at 22 to 24), and further with a compiled implementation. Sparser networks go much further: a chain of $n$ subunits has only $n(n + 1)/2$ possible subcomplexes. The limit is set by the number of possible subcomplexes and of legal splits, not by the number of subunits or of trees.

### S12 The tool: software, browser interface and checks

*Supports main-text Sections 2.8, 3.2, 3.3, 3.5 and 4; steps 4a and 5 of Fig. 1 of the main text.*

All exact results in the main text and in this supplement are produced by one Python package, `pcjigsaw`. This section describes the package and its browser interface, shows the interface at work, and gives the release and the tests.

#### S12.1 The package and the command line

The installable part (`src/pcjigsaw`) contains the exact calculation and the perturbation analysis. A model is given as plain tables of the subunits and of the accepted interfaces, binding dependencies and competing pairs. From these the package lists the allowed binding orders (nucleated assembly) or assembly trees (modular assembly), computes the probability of each, and answers questions about subcomplexes. The repository also holds the comparison of exact and learned samplers (`benchmark/gflownet`) and the neural sampler with the 7ARC analysis (`research/hgtflow`). The training scripts for PCJ-GFN are in Section S10. Scripts are named below by their file name alone. Each name occurs once in the release.

The command `pcjigsaw-analyse` applies the exact calculation to a complex supplied by the user. Its input is a table with one interface per row. The table can be written by hand, or produced from a structure of the complex by `pcjigsaw-contacts` (mmCIF or PDB format; heavy atoms within 5 Å, at least three residues in contact on each chain). That command returns the 46 interfaces of 7ARC with the atom-pair counts of the released table, and the 189 interfaces of 7ARD. Binding dependencies (`--dependency "A>B"`), competitions (`--competition "A|B"`) and the nucleus are given as options. It reports the number of allowed binding orders and of assembly trees, and the support of any named intermediate under both assembly modes. When the support is zero it gives the reason: the intermediate lacks the nucleus, lacks a subunit on which one of its members depends, contains two competitors, or is not connected by interfaces. Further options remove a subunit or each interface in turn, and apply interface scores or abundances. For example, `pcjigsaw-analyse eif3_interactions.csv --nucleus Prt1 --dependency "Tif34>Tif35" --intermediate "Tif34+Tif35"` returns the six binding orders, the 14 assembly trees and the support of the Tif34–Tif35 dimer (0 of 6; 5 of 14) of the main text, with the reason for the zero. The command reproduces the counts of the main text for eIF3, for the two SNARE models (756 and 1,242; 252 and 536) and for 7ARC ($1.2 \times 10^{13}$ trees and $\log Z = 30.9458$, in a few seconds). It also agrees with the reference implementation on 60 random models with dependencies and competitions. These comparisons are part of the test suite. The modular calculation in the command is limited to 22 subunits. This limit can be passed when subcomplexes are accepted as modules (`--module "A+B+C"`): each module is built as a block and then treated as one unit, with the interfaces between two units counted and their scores summed, so that the join weight is unchanged. The number of assembly trees in which every module is a block is the product of the trees inside each module and of the trees of the network of units, and the calculation remains exact as long as no module and no network of units exceeds 22. Accepting a module is a decision about evidence, like accepting an interface: trees that cut across a module are excluded, and the command reports the share of all trees that is kept when the unrestricted calculation is possible. On 7ARC, with the N module core as a module, the product (63,985,656,864 trees; probability 0.0079 with scores) equals the exact number and support of the trees that contain it. On 160 random models with scores and dependencies the result agrees with listing every tree. Two options set PCJ beside the size rule of Section S7.2. With `--size-rule pairwise` or `subcomplex` the command prints the single assembly order that the size of the interfaces predicts, step by step, and beside each subcomplex of that order the share of all assembly trees that contain it; `pcjigsaw-contacts --buried-surface` writes the buried surface of every interface as a score column. With `--join-weight time` the probabilities are computed with the weighting in which early joins count more. The option `pcjigsaw-contacts --descriptors` adds further columns for every interface. These are the buried surface, the shares of apolar, hot-spot and uncharged residues, the density of hydrogen bonds and the compactness of the less compact chain. The table then also holds `assembly_score`, their combination weighted by importance, and `atom_pairs_12`, the number of atom pairs of the two chains within 12 Å (Section S7.3). Either column can be given to `--score-column`. The neural samplers of Section S10 are research scripts for the two networks analysed there, not a general command.

#### S12.2 The browser interface

The interface shows the same exact quantities for one model on one screen, so that a model can be explored without programming (Supplementary Fig. S6). It has four parts. There are two views, one for each assembly mode: the nucleated view draws every allowed binding order as a path from the nucleus, with the exact probability of each step, and the modular view draws every allowed assembly tree. A summary of the current set of pathways gives how many there are, their entropy and the effective number of pathways $N_{\text{eff}}$. Clicking a partial complex restricts the summary to the pathways that pass through it, and a reset button removes the restriction. A question box asks “can this subcomplex form?”: the user ticks subunits, and the interface answers possible or impossible, with the support and the number of pathways that contain the subcomplex. In the nucleated view the nucleus is added to the question automatically. In a perturbation box the user removes one accepted interface or binding dependency, and the interface reports how many pathways remain, how many were lost or gained, and the change in entropy. The interface uses the terms of this article: the two views are named nucleated and modular, the pathways are counted as binding orders or assembly trees, and the perturbation box is headed “remove an interaction”.

#### S12.3 The interface at work

Supplementary Fig. S6 shows a session on the eIF3 core. In the nucleated view (A) the six allowed binding orders are drawn from Prt1, each step with its exact probability, and the summary gives 6 pathways, 2.585 bits and $N_{\text{eff}} = 6$. Asking whether Tif34 and Tif35 can form returns the state Prt1–Tif34–Tif35, because the nucleus is always present, on 1 of the 6 orders (0.167). The dimer without Prt1 cannot be asked for in this view. In the modular view (B) the same model has 14 assembly trees, and the same question highlights the five that contain the Tif34–Tif35 dimer (support 0.357). This is the contrast of Section 3.1 of the main text, obtained by switching view. The perturbation box (C) shows two removals: without the binding dependency Tif34$\prec$Tif35 all six orders remain, because Tif35 can only join a complex with which it shares an interface. Without the Prt1–Tif32 interface none remains, because Tif32 and Nip1 can no longer attach.

Supplementary Fig. S7 shows the pathways needed for observed intermediates. For the proteasome, each of the six allowed late orders is checked against the compositions resolved by cryo-EM. No order passes through all four independently reconstructed classes, and two orders together pass through each of them ($\kappa = 2$). Formally, with $\Omega_i$ the allowed pathways through the $i$-th observed intermediate, $\kappa(Q) = \min\{|\mathcal{T}| : \mathcal{T} \subseteq \Omega,\ \forall i\ \exists x \in \mathcal{T} \text{ with } x \in \Omega_i\}$, a set-cover problem solved exactly. Leaving out one class at a time shows which one forces the second pathway: without PDB 9RM0 a single order is enough.

For each declared change to the VAMP2 seating model, Section S5 and Supplementary Table S7 give the largest complex that can still form and the consequence.

#### S12.4 Release and checks

Protein Complex Jigsaw v6.0 is available as a published MIT-licensed GitHub release at https://github.com/219plgit/protein-complex-jigsaw/releases/tag/v6.0. The repository separates the installable exact and perturbation machinery (`src/pcjigsaw`), the examples, the exact-versus-learned benchmark (`benchmark/gflownet`), the neural sampler (`research/hgtflow`), and the analyses of Section S10 with their results, logs and trained models (`research/pcj_gfn`).

With `--bottlenecks` the command reports three kinds of bottleneck of the accepted model. (1) What every pathway needs: the interfaces without which the complete complex cannot form, and the subunits that hold the interface network together. (2) Intermediates: the support of every allowed subcomplex is obtained in one further pass over the subcomplexes, and the command lists the best-supported subcomplex of each size and any obligatory intermediate, one that lies on every pathway. (3) The last join: its possible forms, their probabilities, and how often a single subunit is added last. On 7ARC two interfaces are needed by every pathway, NDUFS1–NDUFA2 and NDUFA6–NDUFAB1, each the only attachment of one accessory subunit. There is no obligatory intermediate (the most shared one, NDUFA6–NDUFAB1, has support 0.137); and a single subunit is added last with probability 0.83. For the complete complex I the weighted samples of Section S10.13 give the same picture: one interface needed by every pathway (NDUFS1–NDUFA2), no obligatory intermediate at any size, and a single chain added last with probability 0.93. In this model the complex is therefore robust: it can be completed by many routes. These are bottlenecks of the interface network. The rate-limiting step in the cell also depends on rates and on the supply of subunits. Supports, last joins and indispensable interfaces agree with explicit listing of all trees on 120 random models (test suite).

Interfaces confirmed by experiment and interfaces supported by computation alone may deserve different trust: predicted interfaces vary in reliability, most clearly for antibodies and nanobodies [31]. With `--sensitivity` the command treats them separately: every experimental interface may have any score within a fraction $\gamma$ of its declared score, and every computational-only interface any score within a fraction $\rho$. For each pair $(\rho, \gamma)$ between 0 and 1 the command reports the lowest and the highest support that a named intermediate can take and, for two intermediates, the region in which the first remains better supported than the second for every score in the range. This is a

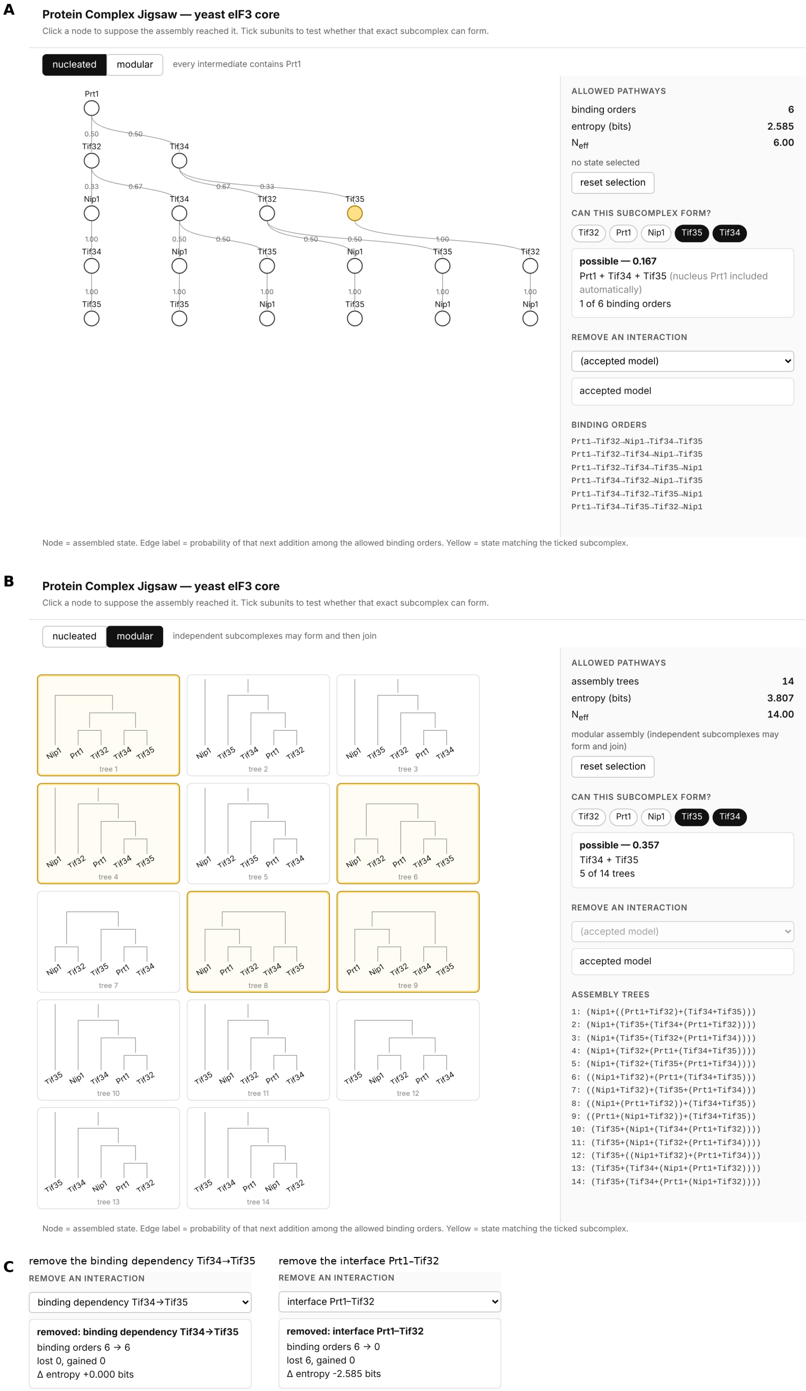


Figure S6: **The PCJ browser interface on the yeast eIF3 core.** (A) Nucleated view: the six allowed binding orders with exact branch probabilities, entropy and $N_{\mathrm{eff}}$; asking about Tif34+Tif35 includes the nucleus automatically and returns 1 of 6 binding orders. (B) Modular view of the same model: 14 trees, of which the five highlighted contain the off-nucleus Tif34–Tif35 dimer (support 0.357). (C) Removing an interaction: without the binding dependency Tif34$\prec$Tif35 all six binding orders remain, because Tif35 can only join a complex with which it shares an interface; without the interface Prt1–Tif32 none remains, because Tif32 and Nip1 can no longer attach. Screenshots of the browser interface.

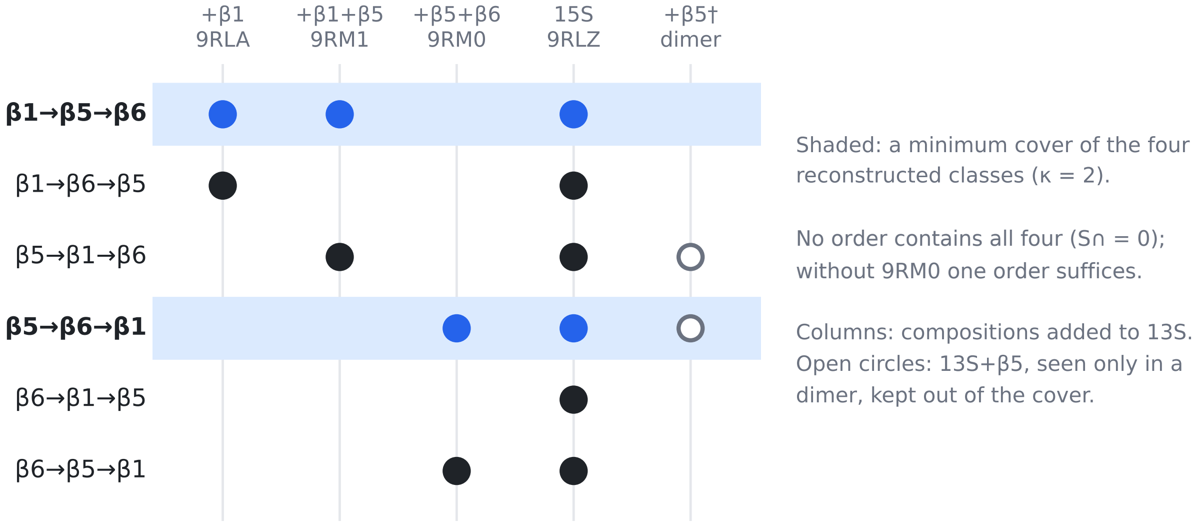


Figure S7: **Pathways needed for the proteasome precursors.** The six allowed late-stage orders of the yeast 20S core particle against the resolved compositions; dots mark the compositions each order passes through. The two shaded orders form a minimum cover of the four independently reconstructed classes ($\kappa = 2$); no order contains all four, and without 9RM0 one order suffices. The 13S+$\beta 5$ composition, seen only within a dimer, is shown with open circles and kept out of the cover. The 15S column assumes that the 15S precursor contains $\beta 1$, $\beta 5$ and $\beta 6$.

breakdown frontier [32], used with two sensitivity parameters for two sources of data by Lanners et al. [33]. Here the bounds are ranges under the stated uncertainty of the scores, obtained from the exact calculation. The example is the eIF3 core with the seven interfaces present in all ten AlphaFold 3 predictions, four of which are also in the experimental network, and the interface size as score (27 assembly trees). The Tif34–Tif35 dimer seen by native mass spectrometry has support 0.432 and the alternative Prt1–Tif34 dimer 0.298. This order holds whatever the scores of the three computational-only interfaces ($\rho$ up to 1), and as long as the experimental scores are within 60% of their declared values (Figure S8A). The support of Tif34–Tif35 stays between 0.41 and 0.46 when the computational-only scores are uncertain by up to 100%, and between 0.30 and 0.60 when the experimental ones are (Figure S8B). The conclusion therefore rests on the interfaces that experiment also supports, and the computational interfaces refine it. With the scores applied twice as strongly the order holds for experimental scores within 30% ($\rho \leq 0.4$) or 20% of their values, and three times as strongly within 20% ($\rho \leq 0.2$) or 10% (Figure S8A). The option handles complexes of up to 16 subunits, because the exact calculation is repeated in a fast form: the possible joins are listed once, and each new set of scores is then a pass of array operations that returns the same supports as the original calculation (0.1 s for the 16 chains of 7ARC). The bounds are obtained by search. With at most ten interfaces every extreme combination of scores is tried. With more, the search starts from the combination chosen one score at a time and from 32 combinations drawn at random and moves between neighbouring combinations. Both are followed by a refinement inside the range, one score at a time. On 660 bounds from small random complexes the two searches agree within 0.001 in 99% of cases and within 0.003 in all, and in the test suite every score drawn inside the range stays within the bounds. On 7ARC, where all 46 interfaces come from one structure and so share one uncertainty $\gamma$, the NDUFA6–NDUFAB1 pair (support 0.137) remains better supported than the NDUFS1–NDUFA2 pair (0.104) for scores within 40% of their declared values. At an uncertainty of 100% their supports range over 0.12–0.16 and 0.09–0.21. This run needed 20,091 exact calculations and 41 minutes; eIF3 takes six seconds. With two sources, ten chains of 7ARC with 30 interfaces took 71 seconds and twelve chains with 38 interfaces 9 minutes, both on the default grid.

The option `--observed "A+B"` is repeated for each subcomplex observed in experiments, and the command then gives the assembly score of the model (Section S13). For each observed subcomplex it reports the exact support, the share of the subcomplexes of the same size whose support is not higher, and the reason when the model does not allow it. The score is the mean of these shares. No reference structure is needed. With `--candidate`, further tables of interfaces of the same complex, for example from different prediction tools, are ranked by this score. On the eIF3 example the command returns 0.93 for the network of the AlphaFold 3 predictions and 0.50 for a copy in which the

Tif34–Tif35 interface is moved to another pair, where it reports that no interface connects Tif34 to Tif35. Four tests check the option. One compares it with an explicit list of every assembly tree on 150 random models. The calculation takes a second for five subunits and about ten seconds for the 16 chains of 7ARC.

The option `--same "A+C"` is repeated for each kind of identical subunit. The command then reports the symmetries of the model and the number of assembly trees up to symmetry. For every pair of subunits in contact, and for every subcomplex asked for, it also gives the class of equivalent copies with the support of one copy and of any copy (Section S7). Interfaces are of the same kind when they join the same types of subunit and have similar scores, or as named in a column of the table (`--interface-class-column`). Two tests check the option. One compares the count up to symmetry and every class support with an explicit list of all assembly trees on more than 200 random models, with and without binding dependencies.

With copies, a binding rule usually concerns the protein and not one particular copy: a subunit binds where *a* copy of its partner is present, whichever it is. A dependency on one named copy cannot say this. It breaks the symmetry of the model and forbids the pathways that start from the other copies. A dependency can therefore name a group, of which at least one member must be bound first (`--dependency "A|C>B"`), and a competition can name several subunits of which at most one can be in a complex (`--competition "A|B|C"`). Such a group with its condition is a hyperedge of the accepted model. The interfaces remain pairs. The definition of an allowed subcomplex carries over: a subcomplex is allowed when, for each of its subunits, every dependency on a single subunit is met and every group contributes at least one member. The calculation, the reasons for exclusion, removed subunits, modules, bottlenecks, the sensitivity analysis and the symmetries all read these rules.

As an illustration of the notation (not a statement about haemoglobin), let each $\beta$ chain of PDB 2QSP require an $\alpha$ chain, whichever: `--dependency "A|C>B" --dependency "A|C>D"`. Of the 15 assembly trees, the 12 that do not pass through the $\beta\beta$ dimer remain, both symmetries are kept, and there are 7 pathways up to symmetry. Written for one named copy (`"A>B"`, `"A>D"`), the rule would leave 6 trees and no symmetry. Checks (`test_set_rules.py`): about 1,400 random models with dependencies on groups were listed pathway by pathway, from the definitions and sharing no code with the calculation. The numbers of binding orders and of assembly trees, the supports of intermediates, the count up to symmetry and the count with modules all equal that listing. In about half of the models that can assemble, the rule on a group changes the count. The browser view uses dependencies on single subunits.

The copies need not be declared by hand. Every subunit is described by numbers computed from the model alone: how many interfaces it has and their summed score, how many subunits must bind before and after it, how many it competes with, and, in three rounds, the average of these numbers over its neighbours, weighted by the interface scores. This is Weisfeiler–Lehman refinement in its continuous form [34], the same idea as the description of PCJ-WLGFN (Section S10.7). With `--suggest-same`, subunits whose descriptions differ by at most 5% (`--same-tolerance`) are grouped, and each group is reported with its largest internal difference. The interface pattern cannot tell whether two subunits are the same protein: in haemoglobin an $\alpha$ chain is closer to a $\beta$ chain (0.5%) than to the other $\alpha$ chain (2.5%). The command therefore groups copies of one protein only, when the table of subunits names the protein of each (as `pcjigsaw-extract` writes it), and lists apart copies that sit in different surroundings, which no symmetry exchanges. For haemoglobin it proposes `--same "A+C" --same "B+D"`.

With `--same`, the command now also states how far the declared copies are from exact symmetry, a number that the tolerance on the scores otherwise hides. In haemoglobin (PDB 2QSP) the two $\alpha_1\beta_2$ interfaces, treated as the same, differ by 12.4% in size (268 and 306 atom pairs), and the descriptions of equivalent subunits by 2.5%.

With `--compare other.csv` the command compares the accepted model with a second table of interfaces. It computes the Weisfeiler–Lehman distance [35] between the two. Each complex is taken as a labelled Markov chain: from a subunit a walk stays with probability 0.6 and otherwise moves to a neighbour, in proportion to the interface scores. A subunit is labelled by its number of interfaces, their summed score, the numbers of its binding dependencies and competitions, and the number of subunits of the complex. The cost between a subunit of one complex and a subunit of the other starts as the distance between their labels. At each level it becomes the smallest cost of transporting the walk from the one onto the walk from the other, at the costs of the level before. The distance of a level is the smallest cost of transporting one stationary distribution onto the other. It does not decrease with the level, and the levels are run until it stops growing. All transport problems are solved exactly. The command reports the distance, a relative distance between 0 and 1 (the distance divided by its largest possible value) and, for every subunit, the subunit of the other complex with the most alike surroundings. Names are not used, so the two complexes may have different subunits, such as one complex in two species or two paralogous complexes.

The two tables may name the same subunits, as two sources of evidence on one complex do. The command then adds a comparison by name. It gives the interfaces present in only one of the models, the subunits whose surroundings change most, and, up to 22 subunits, the intermediates whose exact support changes most. For the eIF3 core, the AlphaFold 3 network has the four interfaces of the literature network and three more (Nip1–Prt1, Prt1–Tif35, Tif32–Tif35). The relative distance between the two is 0.16. The three interfaces make eleven further intermediates possible and lower the support of the Prt1–Tif32 dimer from 0.36 to 0.17 (AlphaFold 3 network with its interface sizes as scores).

Checks (`research/pcj_gfn/wl_distance`): the transport solver agrees with an explicit search over all matchings. The distance is 0 between a complex and a copy with renamed and reordered subunits (five complexes), is symmetric and obeys the triangle inequality. On 7ARC the relative distance grows with the number of interfaces removed at random: 0.012 for one of 46, 0.063 for eight and 0.19 for 32 (means of 40 draws). With one or two interfaces removed, 98% and 94% of the subunits still have themselves as their most alike partner. As the theory states, the distance is 0 exactly when Weisfeiler–Lehman refinement cannot tell the two complexes apart, as for the prism and $K_{3,3}$ of Proposition S8. The comparison by name and the exact supports then decide.

The distance was then tried on deposited structures, with the rule written down before the calculation (`species_test.py`): two structures of one complex should be closer to each other than either is to any of the 19 other complexes of Section S7, and the matching should pair each subunit with a subunit of the same kind. Urease of *Klebsiella aerogenes* (PDB 1KRA) and of *Sporosarcina pasteurii* (PDB 2UBP), each nine chains and 21 interfaces, are at a relative distance of 0.007, against 0.17 to the nearest other complex, and all nine subunits are matched to the same kind. The two RNA polymerases in the crystal of PDB 4IGC, which differ by one interface, are at 0.04, and all six subunits are matched to their counterpart. Bovine and human haemoglobin (PDB 2QSP and 2HHB) are at 0.065, yet bovine haemoglobin is nearer still (0.006) to the GINS complex (PDB 2E9X), another tetramer in which every chain touches every other, and two of the four chains are matched to the same kind. The distance therefore identifies a complex when its network has a pattern of its own, as with nine chains. In a tetramer one small contact more or less weighs as much as the difference between two complexes, as the haemoglobin of a third species shows below.

The test was repeated over larger evolutionary distances (`evolution_test.py`), with three rules written down before the calculation: the distance grows with evolutionary distance and stays below the distance to any unrelated complex. The order of the sizes of corresponding interfaces is kept between species; and interfaces found in one species only are smaller than the shared ones. The 20S proteasome has 28 chains. Its relative distance is 0.002 between cattle and man (PDB 1IRU and 4R3O), and 0.011 between yeast (1RYP) and either mammal. It is 0.017 between the bacterium *Rhodococcus erythropolis* (1Q5Q) and the eukaryotes, and 0.019–0.022 between the archaeon *Thermoplasma acidophilum* (1PMA) and the others. The distance to every other complex is 0.35 or more. Between the three eukaryotes the matching pairs each of the 28 chains with the same of the fourteen proteins, and between the archaeon and each eukaryote every $\alpha$ with an $\alpha$ and every $\beta$ with a $\beta$. For RNA polymerase, the enzymes of *Escherichia coli* and *Thermus thermophilus* (4IGC and 1IW7) are at 0.045, with all six subunits matched to the same protein. The archaeon *Sulfolobus shibatae* and yeast (2WAQ and 1WCM, polymerase II) are at 0.076, with 11 of the 12 archaeal chains that have a yeast homologue matched to it. Each pair is closer than either member is to any unrelated complex, which is 0.12 or more. The bacterial enzyme of six chains and the enzymes of 12 or 13 chains are at 0.32–0.34: the distance compares whole networks and reads them as two architectures, in line with the known kinship of the archaeal and eukaryotic enzymes. Haemoglobin was taken up again with an early vertebrate, the shark *Mustelus griseus*. Its deoxy form (PDB 1GCV) and human deoxyhaemoglobin (2HHB) have the same five interfaces and are at 0.006, against 0.045 to the nearest other complex, with all four chains matched to the same kind. The shark form with carbon monoxide (1GCW) keeps the five interfaces, with a smaller $\alpha$–$\alpha$ contact (80 atom pairs against 117) and smaller contacts between the two $\alpha\beta$ dimers (by 12–18%), so the sizes also follow the state of the molecule. The bovine structure, crystallised at pH 5.7 and with a sixth, small contact between the $\beta$ chains, is the one that stands apart, at 0.065 from each of the three.

The sizes of the interfaces follow the two further rules in every pair of species (the three pairs of eukaryotic proteasomes, the two pairs of polymerases, urease, and haemoglobin of cattle and man and of man and shark). The Spearman correlation between the sizes of corresponding interfaces is between 0.80 and 1.00 in all eight pairs, and the 12 interfaces between corresponding subunits that are found in one species only are all smaller than the median shared interface (smaller in 97% of the comparisons with a shared interface of the same structure). In this small sample (eight pairs of species, from twelve structures of four complexes), large interfaces therefore seem to be conserved across species and small ones vary, which adds to the observation that interfaces closed early are larger (Section S7). The sizes also carry a known property of assembly. The mean $\alpha$–$\alpha$ interface of the proteasome is 4.6 times the mean $\alpha$–$\beta$ interface in *Thermoplasma*, 2.6–2.7 times in the three eukaryotes and 1.0 times in *Rhodococcus*, whose $\alpha$ subunits do not form rings when expressed alone, as was pointed out with the structure [36]. This comparison was read after the calculation. With its three kinds of interface of similar size, the *Rhodococcus* proteasome is also the one case in which the matching by pattern does not tell $\alpha$ from $\beta$ (13–18 of 28 chains). To test whether the distance grows with evolutionary distance, six further structures of the 20S proteasome were added (mouse, 3UNE; *Plasmodium falciparum*, 5FMG; *Leishmania tarentolae*, 6QM7; *Mycobacterium tuberculosis*, 2FHG; the archaea *Archaeoglobus fulgidus*, 1J2Q, and *Methanocaldococcus jannaschii*, 3H4P), giving eleven species and 55 pairs. The hypothesis was written down before the calculation: the distance between two interface networks rises with the sequence divergence of the subunits (one minus the mean identity of each subunit to its closest counterpart). Over the 55 pairs the Spearman correlation is 0.45 (permutation test in which the species are relabelled, $p = 0.002$); among the six eukaryotes, which share the architecture of fourteen different subunits, it is 0.89 ($p = 0.007$), and among the five prokaryotes 0.76 ($p = 0.05$). Cattle and man are at 0.0025 (divergence 0.2%), mouse and man at 0.006 (1.7%), yeast and man at 0.011 (46%), *Leishmania* and man at 0.016 (50%) and *Plasmodium* and man at 0.019 (53%). The distance levels off near 0.02 once the sequences have diverged by more than half, and the three archaea, with two kinds of subunit and full symmetry, are within 0.004 of each other although their sequences differ by 44 to 51%: the distance follows evolution where the architecture can vary. The largest distance between two proteasomes is 0.028, and the smallest from any of the eleven to one of the 23 other complexes is 0.344. As a control, a second structure of the human proteasome (5LE5, 1.8 Å) and a second of the yeast proteasome (5CZ4, 2.3 Å), each from another crystal and laboratory, were compared with the first. The two human structures are at 0.0061 from each other and the two yeast structures at 0.0085: as far apart as mouse and man, and further than cattle and man. Distances below about 0.008 are therefore within the differences between two determinations of one complex, and the distance does not resolve close relatives: the mammals among themselves, the archaea among themselves and the two bacteria (7 of the 55 pairs). The relation with evolution rests on the larger distances. With every distance below the floor set equal to the floor, the correlations are unchanged: 0.45 over the 55 pairs ($p = 0.002$) and 0.89 among the six eukaryotes ($p = 0.008$). All eleven structures have 28 chains, so the number of chains is the same in every pair and cannot carry this relation. The number of interfaces does vary, from 70 to 80, and two structures that differ in it are further apart ($+0.70$). Holding that difference fixed, the relation with sequence divergence remains: $+0.41$ ($p = 0.010$, the species relabelled, against $+0.45$ and $p = 0.002$ unadjusted). What the distance follows is therefore not only how many interfaces each structure has. Script: `proteasome_species_adjusted.py`.

The order of the neighbours is also kept: the second human structure is nearest to man and cattle, then mouse, then yeast, then the other species. The second yeast structure is nearest to yeast, then the mammals, then the others. Scripts: `proteasome_species_test.py`, `proteasome_same_species_test.py`.

The number of pathways grows very fast with the size of a complex, and the method is built so that this number is never an obstacle. (1) Pathways are not listed: the cost of the calculation grows with the number of subcomplexes, so the $1.2 \times 10^{13}$ assembly trees of 7ARC are obtained from 30,846 subcomplexes in seconds. (2) The output is a summary: supports, bottlenecks, the best-supported subcomplex of each size and the assembly score. (3) Beyond the range of the exact calculation, the samplers of Section S10 reach about $10^{63}$ trees and are checked against exact answers where both are feasible. (4) For complexes with repeated subunits, pathways are counted up to symmetry, and the support of a class of equivalent subcomplexes is the value an experiment can observe.

Standard installation in the documented local Python environment passed 180 automated tests, a regression-test outcome in that environment. The VAMP2 encoding tested there has 252 nucleated orders and 536 assembly trees, whereas the basic SNARE model used for the learned-flow benchmark has 756 and 1,242, respectively. The software checks also cover the published eIF3 and VAMP2 query counts, positive reward support and global rescaling invariance.

The neural sampler uses interfaces only. It does not implement binding dependencies or competitions, its weights on 7ARC are standardised contact counts and not biological measurements, and it says nothing about the order of assembly observed in cells (Section S10).

With all weights set to one, the weighted calculation reproduces every unweighted count. This is one of the tests run at each release.

### S13 Comparison with existing approaches

*Supports main-text Sections 1 and 4; context for the whole article.*

Table S19 lists what each returns and how it treats assembly pathways. The closest precedent for the exact calculation is the enumeration of virus capsid assembly [37]: about 2.4 million intermediates of a 30-subunit icosahedral capsid, the paths that connect them one subunit at a time, and a probability for each from its contacts. PCJ applies the same kind of exact calculation to complexes of different subunits, adds binding dependencies, competitions and modular assembly, and separates the pathways the evidence allows from their weighting.

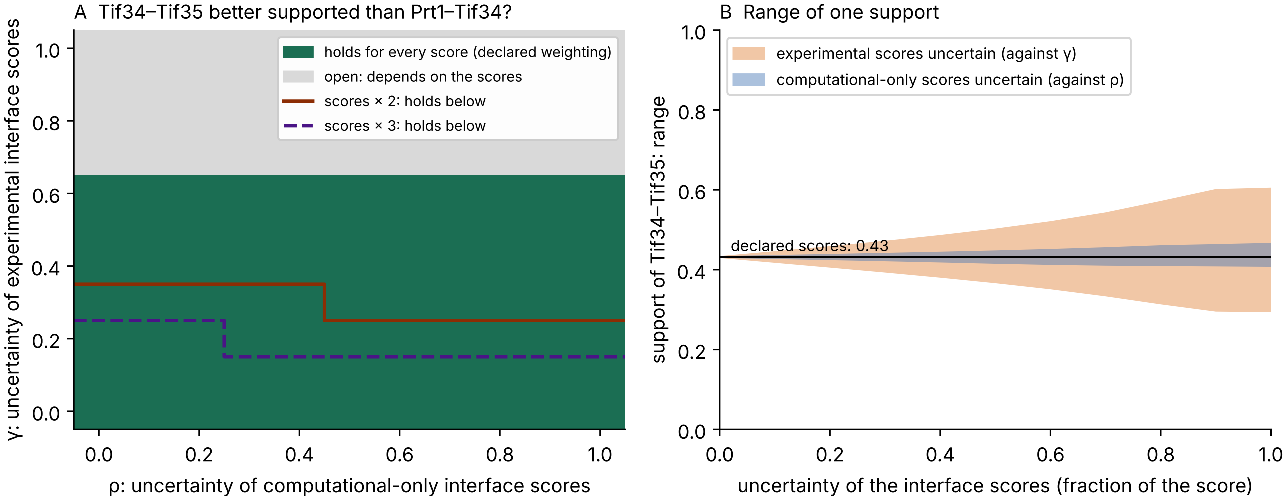


Figure S8: **Sensitivity to two sources of evidence in the eIF3 core (Section S12).** Experimental interfaces may have any score within a fraction $\gamma$ of the declared score, computational-only interfaces within a fraction $\rho$. **A** Region in which the Tif34–Tif35 dimer remains better supported than the Prt1–Tif34 dimer for every score in the range (green), with the frontier of the same region when the scores are applied twice and three times as strongly; below each line the ordering holds. Under the declared weighting the frontier does not depend on $\rho$; as the weighting sharpens the region shrinks and the computational-only scores begin to matter. **B** Lowest and highest support of Tif34–Tif35 when only the experimental scores (orange) or only the computational-only scores (blue) are uncertain. Produced by `pcjigsaw-analyse --sensitivity` with `--score-scale` 1, 2 and 3, and `plot_sensitivity_frontiers.py`.

Table S19: What existing approaches and PCJ return for assembly order. The other approaches return a structure, its interfaces, a score for one of them, or a single predicted order; PCJ returns the pathways the evidence allows and the support of every intermediate.

| Approach | Main output | Assembly pathways |
| --- | --- | --- |
| • Interface-size order [9] | one predicted order | a single order from interface sizes |
| • CombFold [38] | structure of the full assembly | combinatorial search for a best assembly |
| • AlphaFold with Monte Carlo tree search [39] | structure of the full assembly | sampled paths of chain addition |
| • HDOCK [40] | protein–protein docking models | binding poses, not assembly pathways |
| • RL-MLZerD [41] | docked multimeric structures | docking orders explored by reinforcement learning |
| • Assembly-tree scoring [42] | ranked alternative assembly trees | candidate trees ranked by a score |
| • Integrative modelling [43] | structural ensembles fitting all data | not modelled |
| • Kinetic simulation [44] | time courses of species | implied by assumed rate constants |
| • Enumeration of capsid assembly [13, 37] | all intermediates and paths of a capsid of identical subunits; probabilities from contact counts | enumerated exactly, for one geometry, one subunit at a time; no binding dependencies, competitions or modular assembly |
| • PCJ (this model) | allowed pathways, exact probabilities and supports, traced to accepted evidence | all pathways the accepted interactions allow, listed exactly before any weighting |

The tools most used today to discover and model complexes return structures or interfaces. PCJ takes these as evidence and continues from there. A structure, deposited or predicted, is turned into a table of interfaces by `pcjigsaw-contacts`, and `pcjigsaw-analyse` then gives the allowed assembly pathways, their probabilities, the bottlenecks and the sensitivity to the two sources of evidence (Section S12).

| Tool | What it returns | What PCJ adds |
| --- | --- | --- |
| Foldseek-Multimer [45] | complexes of similar architecture, with the matching of their chains | the interfaces of each related complex enter as separate evidence; an assembly conclusion can be tested for conservation across them |
| AlphaFold 3, Boltz [46, 47] | a predicted structure of the complex, in several models | interfaces recurring across models are accepted as computational evidence, with their own uncertainty in the sensitivity analysis (eIF3, Section S4) |
| EnsembleFold [48] | the alternative conformational states of a complex, as representatives of clustered models | each state gives its own table of interfaces; the pathways of the states are compared, and interfaces present in every state are separated from those of one state |
| CombFold, HDOCK-Multimer [38, 49] | a large complex assembled from predicted pairs of subunits or from docked subcomponents | the same pairs as interfaces: the pathways they allow, and whether the order used to build the model is one of them |
| PDBePISA [50] | the interfaces of a deposited structure, with their areas | an alternative to the built-in extraction, with interface area as the score (Section S3) |
| DockQ [51] | a quality score for each interface of a model, by comparison with a reference structure | where a reference exists, the score of each interface guides which predicted interfaces are accepted, and can enter as the interface score (`--score-column`) |
| Native mass spectrometry, complexome profiling [1] | subcomplexes observed in experiments | each is tested against the allowed pathways and receives a support, or the interaction that forbids it |

The routes from deposited structures and from AlphaFold 3 models are those used in this article. The output of the other tools enters by the same two commands.

The tools above bring different evidence on the same complex, and their interfaces need not coincide. The sensitivity analysis of Section S12 separates two classes of interfaces, and the class is a label in the table of interfaces. The interfaces that come from one source alone are marked (`--computational`, or a column of the table read with `--evidence-column`), and the analysis gives the range of every conclusion when their scores vary. Repeated for each source in turn, it shows which conclusions rest on which source. Where two sources disagree on an interface, it shows whether the disagreement changes the conclusion: if the conclusion holds over the whole range the question can stay open, and otherwise that interface is the one to test in the laboratory. Assembly also gives a check on a predicted structure. Its interfaces define the allowed pathways, and the subcomplexes observed in experiments should be among the allowed intermediates. For one that is not, the tool names the interaction that forbids it. Both uses follow from the options already present in `pcjigsaw-analyse`.

Scoring functions for predicted complexes judge an interface by its geometry or energy, and recognising the correct model among many candidates is the step that limits prediction [31]. Assembly gives a score of a different kind, which uses the subcomplexes observed in experiments and needs no reference structure. For a candidate model, each observed subcomplex receives the percentile of its exact support among all connected subcomplexes of the same size in that model, and 0 when the model forbids it. The *assembly score* is the mean over the observed subcomplexes (equal weights, modular assembly). The percentile makes the score independent of the number of interfaces.

*7ARC.* The observed subcomplexes are the ten modules and parts of modules of complex I known from experiment (Section S10). Candidate models were made from the 46 native interfaces in three ways: $k$ interfaces displaced to pairs of chains that are not in contact, $k$ interfaces missing, or $k$ interfaces added; 353 connected candidates in all, each solved exactly. The native network scores 0.80 and allows all ten observed subcomplexes. The score falls steadily as interfaces are displaced, to 0.23 when half are native and to 0 when none is (Spearman correlation with the share of native interfaces 0.91, $n = 209$), and it falls when interfaces are missing (0.70, $n = 96$). Over all 353 candidates the correlation with the agreement of the interfaces (F1 of precision and recall against the native network) is 0.87. Of the 161 candidates with at most 80% of the native interfaces in place, two score as high as the native network. Added interfaces leave the observed subcomplexes allowed and the score close to the native value (0.78–0.82): surplus interfaces are the province of interface scores such as DockQ, which is why the two kinds of score are complementary. *eIF3.* With five subunits every candidate can be examined: there are 728 connected interface networks, and each was scored against the three subcomplexes observed by native mass spectrometry (Tif34–Tif35, Prt1–Tif34 and Prt1–Tif34–Tif35), with the binding dependency of the accepted model. Of the 728 networks, 224 allow all three. The network of the AlphaFold 3 predictions (seven interfaces) is one of them, with a score of 0.93, the 18th of the 120 networks with seven interfaces. The literature network scores 1.00, as expected of a topology inferred from these experiments. The score is an option of the tool (`pcjigsaw-analyse --observed`, with `--candidate` to rank several models; Section S12). This is the screening step described at the end of the main-text Discussion. Where a design pipeline returns several structures for one scaffold, each gives a contact graph, and for each the tool reports whether an intended intermediate is accessible, how much support it has, and whether that answer rests on one uncertain interface. A candidate whose route survives several plausible interface models is thereby distinguished from one whose route needs a particular predicted contact. The scope of this is assembly-aware screening. Structural calculations and experiments establish whether the interfaces are physically realisable and whether the proposed intermediates form in practice. The scripts of this test, an implementation independent of the tool, and the results for every candidate are in the release (`research/pcj_gfn/assembly_score`) and in the script archive.

**Part IV. Propositions and proofs**

### S14 Propositions and proofs

*Supports main-text Sections 2.2–2.5; steps 3 and 4a of Fig. 1 of the main text.*

Everything concerning the eight propositions is collected here. They are first listed in words, each with what it means for the analysis of a complex. Each is then stated formally and followed directly by its proof.

#### The propositions in words

**S1.** **Nucleated assembly is a special case of modular assembly.** Adding subunits one at a time to a complex that always contains the nucleus is one particular way of joining subcomplexes. *Consequence:* a subcomplex that lacks the nucleus can never be an intermediate under nucleated assembly, whatever the evidence or the weights (the Tif34–Tif35 dimer of eIF3 nucleated on Prt1).

**S2.** **The calculation samples pathways exactly.** Choosing each next step in proportion to the flow beyond it gives every complete pathway a probability proportional to its weight. *Consequence:* with equal weights every allowed pathway is equally likely, and the flow at the start is the number of allowed pathways.

**S3.** **The evidence takes precedence over weights.** No positive weighting can make a forbidden pathway possible or an allowed pathway impossible. *Consequence:* whether an intermediate is impossible (support 0) or obligatory (support 1) is decided by the accepted evidence and the assembly mode alone.

**S4.** **Summed interface scores are equal for all pathways.** If each interface has a fixed score and a pathway is scored by the sum of the interfaces formed at each step, every pathway receives the same total. *Consequence:* buried area or prediction confidence, added up over the finished complex, says nothing about order.

**S5.** **Scores of the interfaces formed at each step rank pathways only where the network has loops.** If the interfaces form no closed loop, every step forms exactly one interface, so any score that depends only on the interfaces formed gives every pathway the same total. *Consequence:* for such complexes, ordering information must come from binding dependencies, observed timing or context, not from the structure. Read in the other direction, the same statement constrains a design: a complex whose assembly order is to be controlled by the strength of its interfaces needs a loop in its network.

**S6.** **Relative abundance informs order only through which eligible subunit binds next.** A fixed factor per subunit changes nothing, because every pathway contains every subunit once. *Consequence:* abundance matters only relative to the other subunits that could bind at the same moment, and raising or lowering all abundances together changes nothing.

**S7.** **Disassembly evidence defines probabilities for assembly pathways.** A rule for which subunit leaves next, read in reverse, gives a probability to every assembly pathway. *Consequence:* disassembly experiments can weight assembly pathways but never make a forbidden pathway possible.

**S8.** **A GFlowNet built on a Weisfeiler–Lehman description respects the symmetry of the complex, and can be exact when the description separates what the exact calculation separates.** Subcomplexes that differ only by renaming of their subunits receive the same estimate, so symmetric steps and symmetric pathways receive the same probability, before, during and after training. The sampler can reproduce the exact answer only if all subcomplexes with one description have the same exact value. *Consequence:* no training is spent on learning the symmetry; and where two different subcomplexes share a description, half the gap between their exact values is an error that no training removes (a prism and the network $K_{3,3}$: 393 against 450 assembly trees).

### Formal statements and proofs

#### Proposition S1

**Proposition S1 (Nucleated assembly is a special case of modular assembly).** Adding subunits one at a time to a complex that always contains a chosen nucleating subunit is the special case of modular assembly in which every step adds a single subunit to the nucleus-containing subcomplex. Hence a subcomplex that lacks the nucleus can never be an intermediate under nucleated assembly, whatever the evidence or the weights. Formally, nucleated binding orders are in bijection with these assembly trees, so $\Omega_{\mathrm{nuc}}(M)$ embeds in $\Omega_{\mathrm{mod}}(M)$.

*Proof.* A nucleated binding order $(s, p_1, \ldots, p_m)$ maps to the assembly tree $(\cdots((s, p_1), p_2) \cdots, p_m)$. Each merge joins the nucleus branch to a singleton. The interface condition, binding dependencies and competing subunits of the nucleated step are exactly those of the corresponding merge, because the nucleus branch is the current complex. The map is injective since the order of singletons is recovered from the depth of each leaf, and every assembly tree of this form arises from the binding order read off its leaves. A state without the nucleus is never a branch of such a tree. We also checked the bijection by explicit enumeration. The nucleus-caterpillar assembly trees, in which every merge adds one subunit to the nucleus branch, coincide with the nucleated binding orders in every encoding used here: 756 for the basic SNARE model, 252 for the VAMP2 seating model and 6 for eIF3. A regression test checks this against independent enumeration. The interface condition matters: a counter that checks binding dependencies only allows 12 binding orders for the eIF3 model instead of 6, because it allows a subunit to join a complex it does not touch. $\square$

#### Proposition S2

**Proposition S2 (Exact sampling).** Choosing each next step with probability proportional to the flow it leads to samples every complete pathway in proportion to its weight. With equal weights every allowed pathway is equally likely, and the flow at the start is the number of allowed pathways. Formally, if every terminal is reached by a unique trajectory $s_0 \to \cdots \to x$, $P_F$ samples $x$ with probability $\tilde{R}(x)/F(s_0)$, where $\tilde{R}(x) = R(x) \prod_{(s \to u) \in \tau(x)} w(s \to u)$. For an interface network without binding dependencies or competing subunits, the number of assembly trees is its assembly number [52].

*Proof.* For a trajectory $\tau(x) = (s_0, s_1, \ldots, s_k = x)$,

$$\prod_{i=0}^{k-1} P_F(s_{i+1} \mid s_i) = \prod_{i=0}^{k-1} \frac{w(s_i \to s_{i+1}) F(s_{i+1})}{F(s_i)} = \frac{F(x)}{F(s_0)} \prod_i w(s_i \to s_{i+1}) = \frac{\tilde{R}(x)}{F(s_0)}.$$

Uniqueness of $\tau(x)$ makes this the terminal probability. With equal weights and unit potentials, $F(s)$ counts terminals below $s$ by induction on the height of $s$. Canonical split enumeration supplies this uniqueness for assembly trees. Without it, interleavings of independent merges would create spurious multiplicity. Choosing the next allowed step uniformly at random does not sample binding orders uniformly. The continuation count $F$ corrects this bias. $\square$

#### Proposition S3

**Proposition S3 (The evidence takes precedence over weights).** No positive weighting, whether derived from abundance, affinity, kinetics or any other score, can make a pathway that the accepted evidence forbids possible, or an allowed pathway impossible. Whether an intermediate is impossible (support 0) or obligatory (support 1) is therefore decided by the evidence and the assembly mode alone. Formally, for every strictly positive reward and potential, $\{x : P(x) > 0\} = \Omega(M, \mathcal{R})$, so $\mathrm{FS}(B) = 0$ under one positive reward if and only if it is zero under all.

*Proof.* If all rewards and potentials are positive, $\tilde{R}(x) > 0$ for every $x \in \Omega$, and $P_F$ is supported on edges of $G(M, \mathcal{R})$ only. $\square$

#### Proposition S4

**Proposition S4 (Summed interface scores are equal for all pathways).** If each interface carries a fixed score, such as its buried area or prediction confidence, and a pathway is scored by summing the interfaces formed at each step, every pathway receives the same total, because each interface is formed exactly once whatever the order. Formally, if each interface $e \in C$ carries a score $w_e$ and each step (a merge, or the addition of a subunit to a nucleated complex) receives the sum of the scores of the interfaces crossing it, every assembly tree and every nucleated binding order has total score $\sum_{e \in C} w_e$.

*Proof.* In a complete binary assembly tree over $V$, the endpoints $i, j$ of an interface first share a branch at a unique merge, their lowest common ancestor. The interface crosses that merge and no other. Summing merge scores counts each interface exactly once. In a nucleated binding order each interface is likewise crossed exactly once, at the step that adds the second of its endpoints. □

#### Proposition S5

**Proposition S5 (Scores of the interfaces formed at each step rank pathways only where the network has loops).** If the interfaces between subunits form no closed loop, every assembly step forms exactly one interface, so any score that depends only on which interfaces form at each step gives every pathway the same total. Formally, if the interface network of the complex has no loop (is acyclic), every merge is crossed by exactly one interface and every subunit joins a nucleated complex through exactly one interface.

*Proof.* Branches are interface-connected and merges require at least one crossing interface. If two disjoint connected vertex sets $A, B$ of a tree were joined by two edges $\{a_1, b_1\}, \{a_2, b_2\}$, the paths $a_1 \rightsquigarrow a_2$ in $A$ and $b_2 \rightsquigarrow b_1$ in $B$ together with the two edges would form a cycle. Hence each merge is crossed by exactly one interface, the merge potential is a function of that interface, and Proposition S4 applies to its logarithm. In the same way, a subunit added to a connected complex $S$ has exactly one interface with $S$, since two would close a cycle through $S$, so the argument applies to nucleated binding orders. □

#### Proposition S6

**Proposition S6 (Relative abundance informs order only through which eligible subunit binds next).** Multiplying the weight of a pathway by one fixed factor per subunit, such as its abundance, changes nothing, because every complete pathway contains every subunit once. Abundance can inform order through competition: if the chance that a subunit binds next is its abundance relative to the other subunits that could bind at that moment, pathways in general receive different weights, and multiplying all abundances by a common factor still changes nothing. A Plackett–Luce encounter-order model represents such competition [53, 54]: at a partial assembly $S$, the eligible set $\mathcal{A}(S)$ contains only components whose interfaces, binding dependencies and competitions allow them to join. Each eligible component $p$ has a positive weight $a_p$ (here a transcript-abundance proxy for encounter availability). Its local transition potential is $w(S \to S \cup \{p\}) = a_p / \sum_{q \in \mathcal{A}(S)} a_q$. For example, eligible components with weights 6, 3 and 1 receive local potentials 0.6, 0.3 and 0.1. These are not necessarily the final next-step probabilities: the main-text forward-policy equation also incorporates the weights of complete allowed continuations. Multiplying all $a_p$ by a common positive constant leaves the local potentials unchanged. The model is a hypothesis about relative encounter opportunities, not a calibration of cellular association rates.

*Proof.* A fixed per-subunit factor contributes $\prod_{p \in V} a_p$ to every pathway. The Plackett–Luce potential is a ratio of linear functions of $a$ and is unchanged by $a \mapsto ca$. □

#### Proposition S7

**Proposition S7 (Disassembly evidence defines a distribution over assembly pathways).** Any rule giving, for each partly disassembled complex, the probability that each subunit dissociates next defines, read in reverse, a probability for every assembly pathway. It never makes a forbidden pathway possible, and one particular rule gives every allowed pathway the same probability. Take any backward policy that is positive on allowed reverse steps. The forward policy defined by detailed balance then samples each nucleated binding order $h$ with probability $\prod P_B$ along $h$ read in reverse, and exactly the allowed binding orders have positive probability. One choice gives every allowed pathway the same probability: $P_B(S \to S \setminus \{p\}) = N_{\text{in}}(S \setminus \{p\}) / N_{\text{in}}(S)$, where $N_{\text{in}}(S)$ counts the partial binding orders that reach $S$.

*Proof.* The construction is that of Section S8.1: states are sets $S$ of placed subunits, $F(\text{complex}) = 1$, $F(S') = \sum_{S:\, S' = S \setminus \{p\}} F(S)\, P_B(S \to S')$ and $P_F(S' \to S) = F(S) P_B(S \to S') / F(S')$.

*Normalisation.* For every non-terminal $S'$, $\sum_S P_F(S' \to S) = F(S')^{-1} \sum_S F(S) P_B(S \to S') = 1$ by the definition of $F(S')$.

*Pathway probabilities.* Along a binding order $h = (\{\sigma\} = S_0 \to S_1 \to \cdots \to S_n = \text{complex})$, where $\sigma$ is the nucleus, the product $\prod_t P_F(S_{t-1} \to S_t) = \prod_t F(S_t) P_B(S_t \to S_{t-1}) / F(S_{t-1})$ telescopes to $F(S_n)/F(S_0) \prod_t P_B(S_t \to S_{t-1})$. Since $F(S_0)$ is the probability that a backward pathway reaches the nucleus alone, which every pathway does, $F(S_0) = 1 = F(S_n)$, and the binding order has probability $\prod_t P_B$.

*Allowed orders only.* Only allowed reverse steps carry probability, so no disallowed binding order is generated. If $P_B > 0$ on every allowed reverse step, every allowed binding order has positive probability.

*Counting policy.* Let $N_{\text{in}}(S)$ be the number of partial binding orders from $\{\sigma\}$ to $S$, so $N_{\text{in}}(S) = \sum_p N_{\text{in}}(S \setminus \{p\})$ over allowed reverse steps. With $P_B(S \to S \setminus \{p\}) = N_{\text{in}}(S \setminus \{p\})/N_{\text{in}}(S)$, $\prod_t P_B$ telescopes to

$$N_{\text{in}}(\{\sigma\})/N_{\text{in}}(\text{complex}) = 1/|\Omega_{\text{nuc}}| :$$

every binding order is equally likely, which is the equal-weight flow of the main text. □

#### Proposition S8

**Proposition S8 (What a GFlowNet built on a Weisfeiler–Lehman description keeps, and when it is exact).** Let the weight $w(A, B)$ of a join depend only on the interfaces between $A$ and $B$ and on their scores, as in Section S10. Call two subcomplexes *alike* if their subunits can be matched one to one so that types, interfaces and scores correspond, and call such a matching of the whole complex with itself a *symmetry*. PCJ-WLGFN computes $\log F_\theta(S) = f_\theta(d(S))$ from the description $d(S)$ of Section S10.7, with $F_\theta = 1$ on single subunits, and chooses the split of $S$ into $A$ and $B$ with probability proportional to $w(A, B)F_\theta(A)F_\theta(B)$. Then:

(a) *Symmetry.* Alike subcomplexes have the same exact value $Z$ and the same description. Hence $F_\theta(S) = F_\theta(S')$ for alike $S, S'$ and every $\theta$; for every symmetry $g$ the step $gS \to gA + gB$ has the probability of $S \to A + B$, and an assembly tree has the probability of each of its images.

(b) *Exactness.* Parameters with $F_\theta = Z$ on all subcomplexes can exist only if $Z$ takes one value on all subcomplexes with the same description; with such parameters the sampler draws every assembly tree with its exact probability. If $d(S) = d(S')$ and $Z(S) \neq Z(S')$, then for every $\theta$

$$\max\bigl(|\log F_\theta(S) - \log Z(S)|,\ |\log F_\theta(S') - \log Z(S')|\bigr) \ \geq\ \tfrac{1}{2}\,|\log Z(S) - \log Z(S')|.$$

(c) *Labels.* The Weisfeiler–Lehman labels of Section S10.7 are the same for alike subcomplexes (with interface classes in place of scores), and the same for an assembly tree and each of its images under a symmetry. The converse is not guaranteed.

*Proof.* (a) *Exact value.* By induction on the number of subunits. A single subunit has $Z = 1$. Let $\varphi$ match $S$ with $S'$. It carries every split of $S$ into two connected parts $A, B$ to a split $\varphi A, \varphi B$ of $S'$ and back, with corresponding crossing interfaces and scores, so $w(\varphi A, \varphi B) = w(A, B)$. The parts are alike to their images and smaller, so $Z(\varphi A) = Z(A)$ and $Z(\varphi B) = Z(B)$. The two sums $Z(S) = \sum w(A, B)Z(A)Z(B)$ and $Z(S')$ therefore agree term by term. *Description.* A subunit starts from its number of interfaces inside $S$ and their summed score, which $\varphi$ preserves. Each round gives a subunit new values computed from its own values and from sums over its neighbours inside $S$. If the values of every subunit equal those of its image before a round, they do after it. The description is the mean, the maximum and the spread of these values over the subunits, together with four numbers (size, interfaces and loops per subunit, mean score). None depends on the order of the subunits. So $d(S) = d(S')$ and $F_\theta(S) = F_\theta(S')$. *Policy.* A symmetry $g$ matches $S$ with $gS$, $A$ with $gA$ and $B$ with $gB$, and maps the splits of $S$ one to one onto those of $gS$. Numerator and normalising sum of the step probability are therefore unchanged. The probability of a tree is the product of its step probabilities.

(b) If $F_\theta = Z$ everywhere, then $Z(S) = f_\theta(d(S))$ is a function of $d(S)$. With $F_\theta = Z$ the split of $S$ is drawn with probability $w(A, B)Z(A)Z(B)/Z(S)$, and the probability of a tree, the product over its joins, telescopes to the product of its join weights divided by $Z$ of the complex: its exact probability (as in Proposition S2). If $d(S) = d(S')$ then $F_\theta(S) = F_\theta(S')$, and the inequality is the triangle inequality $|\log Z(S) - \log Z(S')| \leq |\log Z(S) - \log F_\theta(S)| + |\log F_\theta(S') - \log Z(S')|$.

(c) The label of a subcomplex is obtained by refinement from the types of its subunits and the classes of its interfaces, each round using only a subunit's colour and the colours of its neighbours with the class of the interface between them. As in (a), a matching carries colours to colours. For a tree $T$ and a symmetry $g$, the subcomplexes of $gT$ are the images of those of $T$ and have the same labels. A subunit and its image pass through subcomplexes with the same labels, and an interface and its image are closed at steps with the same labels. The starting colours of the last refinement therefore correspond under $g$, and so do the refined ones. □

*Remarks.* (i) Part (a) holds for any description computed from the interfaces inside $S$ alone, and so also for the learned encoder of PCJ-GFN. What the Weisfeiler–Lehman description adds is that nothing has to be learned to obtain it. Where the scores of the copies differ a little, as in haemoglobin, the symmetry and (a) hold to the same approximation.

(ii) *A counter-example for (b).* In a prism (two triangles joined by three interfaces) and in the network $\mathrm{K}_{3,3}$ (three subunits each bound to three others) every one of six subunits has three interfaces. With equal scores the refinement gives every subunit the same values in every round, so the two have the same description and the same label. They have 393 and 450 assembly trees. Placed in one complex of 13 subunits and joined through a linker, they are two subcomplexes with $d(S) = d(S')$ and $|\log Z(S) - \log Z(S')| = \ln(450/393) = 0.135$: on one of them the estimate is wrong by at least 0.068, whatever the training (`wl_limits.py`). This is the known limit of Weisfeiler–Lehman refinement on networks in which all subunits have the same number of interfaces [12].

(iii) *The complexes of this article.* The condition of (b) can be checked whenever the exact values are available. On 7ARC the 30,830 subcomplexes of more than one subunit have 30,827 different descriptions, and those that share one have equal exact values. On the six complexes with repeated subunits of Section S10.7, one description never covers two exact values either. On these complexes the description therefore does not limit the accuracy of PCJ-WLGFN; what remains is the error of fitting. (iv) For (c), the converse held on all six complexes: no label joined two classes.

(v) *Beyond plain refinement.* The counter-example of (ii) disappears with a little more information. The prism contains two triangles of interfaces; $K_{3,3}$ contains none, because its interfaces only join the two groups of three. The number of triangles through each subunit, added to its starting values, therefore separates the two, and so does refinement on pairs and triples of subunits instead of single subunits (higher-order Weisfeiler–Lehman refinement) [55]. Its cost grows quickly with the size of the network, but interface networks of 16 to 51 subunits are small. A richer description is not always a more accurate sampler [56]: here the fixed description comes close to the learned encoder, and on the densest synthetic network four numbers do better than both (Section S10.7). Giving each subunit an identifier of its own would also separate the two networks, but would give up part (a). Finally, binding dependencies and competitions relate more than two subunits, and the neural samplers use interfaces only; refinement on hypergraphs [57] is a way to bring them into the description.

[33] Quinn Lanners, Cynthia Rudin, Alexander Volfovsky, and Harsh Parikh. Data fusion for partial identification of causal effects. In *Advances in Neural Information Processing Systems*, volume 38, 2025. arXiv:2505.24296.

[34] Matteo Togninalli, Elisabetta Ghisu, Felipe Llinares-López, Bastian Rieck, and Karsten Borgwardt. Wasserstein Weisfeiler–Lehman graph kernels. In *Advances in Neural Information Processing Systems*, volume 32, 2019.

[54] R. Duncan Luce. *Individual Choice Behavior: A Theoretical Analysis*. Wiley, New York, 1959.

[55] Christopher Morris, Martin Ritzert, Matthias Fey, William L. Hamilton, Jan Eric Lenssen, Gaurav Rattan, and Martin Grohe. Weisfeiler and Leman go neural: higher-order graph neural networks. In *Proceedings of the AAAI Conference on Artificial Intelligence*, volume 33, pages 4602–4609, 2019. doi: 10.1609/aaai.v33i01.33014602.

[56] Billy J. Franks, Christopher Morris, Ameya Velingker, and Floris Geerts. Weisfeiler–Leman at the margin: when more expressivity matters. In *Proceedings of the 41st International Conference on Machine Learning*, volume 235 of *Proceedings of Machine Learning Research*, pages 13885–13926, 2024.

[57] Detian Zhang, Chengqiang Zhang, Yanghui Rao, Li Qing, and Chunjiang Zhu. Improved expressivity of hypergraph neural networks through high-dimensional generalized Weisfeiler–Leman algorithms. In *Proceedings of the 42nd International Conference on Machine Learning*, volume 267 of *Proceedings of Machine Learning Research*, pages 76880–76908, 2025.
